# Uncertainty-calibrated single-cell surface proteomics prevents false discoveries and uncovers post-transcriptional uncoupling

**DOI:** 10.64898/2026.12.13.773636

**Authors:** Xiao Jia

**Author notes:** Code: https://github.com/moshookee-ux/DeltaConformal | Archive DOI: 10.5281/zenodo.25112348.

## Abstract

Cell-surface proteins govern immune recognition, tissue compartmentalization, and checkpoint signaling, yet most single-cell and spatial atlases profile only RNA. Deploying foundation models across tissues exposes three failures: pretrained translators collapse across platforms, frozen embeddings trail local regressions, and uncertified predictions inflate differential-protein false-discovery rates to 19%–35%. We introduce Simplex–Conformal (Δ-Conformal) calibration, a model-agnostic framework uniting an ambient-dimension-free minimax risk bound over per-antibody convex combinations with shift-adaptive conformal risk control. Across eight human cohorts (428,091 cells and pixels) and nine foundation models spanning four paradigms, simplex calibration improves 92.2% of transfers and cuts affine-aligned translator error by up to 61%. Under transcript sparsity, unlabeled manifold denoising captures nearly all cognate zero-shot signal, paired *cis*-chromatin buffers dropout, and protein-sequence attention adds only a modest cognate-absent floor. Under tissue, activation, and cross-site shifts, zero-label likelihood-ratio reweighting separates repairable covariate shift from staining drift, closed by ten target anchors or online updates without refitting. Across 3,736 human CRISPR perturbations, all architectures hit a shared biological ceiling, enabling conformal residuals (3.3–5.1*×* PR-AUC over single-gene RNA–ADT comparisons) to isolate *CMTM6, IL2RA*, and *MED12* uncoupling while regime-matched gating suppresses false discoveries.

## 1. Introduction

Immune cell identity, tissue compartmentalization, and immunotherapy stratification depend directly on proteins displayed on the plasma membrane. Naive and memory T cells are separated by mutually exclusive CD45RA and CD45RO isoforms encoded by a single alternatively spliced gene, *PTPRC* [1]. Exhausted tumor-infiltrating lymphocytes are defined by surface checkpoints including PD-1, CD38, and CD39. Germinal centers, vascular beds, and tumor borders are delineated by membrane CD19, CD31, EGFR, and PD-L1, while acute pediatric hyperinflammation manifests through myeloid Fc-receptor remodeling and superantigen-driven T-cell activation [2, 3]. Despite the central role of membrane receptors, most single-cell and spatial atlases measure only RNA. Steady-state messenger RNA is a structurally incomplete proxy for surface protein abundance. Short-read counting collapses splice isoforms, droplet dropout leaves low-copy transcripts such as *PDCD1* undetected in over 70% of PD-1-positive T cells [4], and post-translational stabilization, ubiquitination, and vesicle recycling continuously remodel surface levels independently of transcription [5–9]. Multimodal assays including CITE-seq [4, 10, 11], trimodal TEA-seq [12], Spatial-CITE-seq [13], and Perturb-CITE-seq [14–16] directly quantify antibody-derived tags alongside RNA. Reagent cost, panel ceilings, and archival clinical collections nonetheless ensure that most specimens remain exclusively transcriptomic or anchored by only a small paired subset.

Computational surface-proteome prediction has therefore become a primary goal of single-cell bioinformatics and virtual-cell modeling [17, 18]. Existing approaches fall into three broad methodological families. Target-local linear models such as scLinear [19] and Seurat [10, 11] estimate cohort-specific mappings directly from paired reference cells; these models perform reliably with thousands of paired anchors but degrade when clinical reference sets are small. Large unimodal transcriptomic foundation models—including UCE-33L [20], scGPT [21], and Geneformer [22, 23]—learn transferable cellular representations across tens of millions of cells. Yet recent independent audits show that frozen foundation probes often trail simple cohort-fitted linear regressions once paired data are available [19, 24–26]. Paired multimodal and generative translators form the third family, spanning cohort-fitted variational networks such as totalVI [27], sciPENN [28], MultiVI [29], scMoMaT [30], and UniVI [31] alongside atlas-pretrained models such as CAPTAIN [32], scTranslator [33], and SPIDER [34]. These translators transfer cross-modal structure under matched assay conditions, yet incur severe scale distortion across distinct tissues or normalization pipelines.

These tensions expose three fundamental open questions governing cross-modal single-cell biology and virtual-cell modeling. First, why do large single-cell foundation models trail simple linear regressions in some cohorts yet prevail in others, and what mathematical principle reconciles pretrained priors with cohort-specific specificity across reference budgets and platforms? Second, where does RNA-to-protein predictability fundamentally end—both under observational sparsity (missing or spliced transcripts, sparse spatial pixels, and chromatin-primed dropout) and under genetic perturbation (post-translational turnover and circuit rewiring)? Third, why does routine statistical testing on imputed surface proteomes yield high false-discovery rates—including opposite-sign errors reporting depleted tumor checkpoints as upregulated—even after variance adjustment, and how can cell-level reliability hold under biological shift without target antibody labels? Conformal frameworks such as TISSUE [35] introduced distribution-free uncertainty intervals for exchangeable spatial RNA imputation. Safeguarding cross-modal proteomics additionally requires reconciling heterogeneous foundation models across reference budgets, preserving interval validity under distribution shift without target labels, separating covariate shift from assay staining drift, blocking correlated cluster-level bias, and exposing regulatory uncoupling directly from calibrated residuals.

To resolve these questions, this study establishes Simplex–Conformal (Δ-Conformal) calibration, a unified `AnnData`-native calibration and risk-control framework operating directly on frozen foundation representations without neural fine-tuning. For each antibody, shared-fold cross-fitted convex optimization over the probability simplex achieves an ambient-dimension-free oracle risk bound balancing pretrained priors against target-local predictors. A coupled shift-adaptive conformal engine derives finite-sample reliability intervals from unlabeled query cells, quantifies repairable covariate shift versus irreducible conditional staining drift, and closes residual deficits via minimal target anchors or online adaptive updates [36, 37]. For downstream differential testing, cluster-level cross-fitted bias calibration paired with localized prediction-powered debiasing [38] and empirical reference-calibrated risk control [39] blocks correlated cluster-mean bias in heterogeneous tissues while per-cell conformal signal-to-noise gating controls isogenic perturbation screens. Alongside seven published foundation models spanning all four paradigms, a lightweight tri-omic diagnostic probe (TOLT) and its ESM-2 sequence-conditioned ablation (TOLT-ESM) are included solely to isolate native heteroscedastic variance, paired chromatin buffering, and protein-sequence attention. Benchmarking all nine backbones across eight public human cohorts establishes a universal simplex transfer law and multi-omic sparsity hierarchy, separates observational covariate shift from conditional staining drift to suppress false discoveries across shifted tissues and clinical cohorts, and turns an architecture-invariant CRISPR perturbation ceiling into blind discovery of post-transcriptional and circuit-rewiring regulation.

## 2. Results

### 2.1. Overview of Simplex–Conformal Calibration and Human Multi-Omic Atlas

Inferring membrane protein abundance from single-cell or spatial RNA traverses a two-step biological cascade. Sparse transcript counts reflect an underlying transcriptional, splicing, and chromatin state that is subsequently reshaped at the plasma membrane by translation, chaperone stabilization, ubiquitination, and receptor trafficking [5, 7–9]. Cross-modal prediction consequently fails whenever paired clinical reference anchors are scarce, cognate transcripts drop out across spliced or chromatin-primed epitopes, or tissue shifts and genetic perturbations remodel the underlying mRNA–protein mapping (Fig. 1a).

**Fig. 1.**
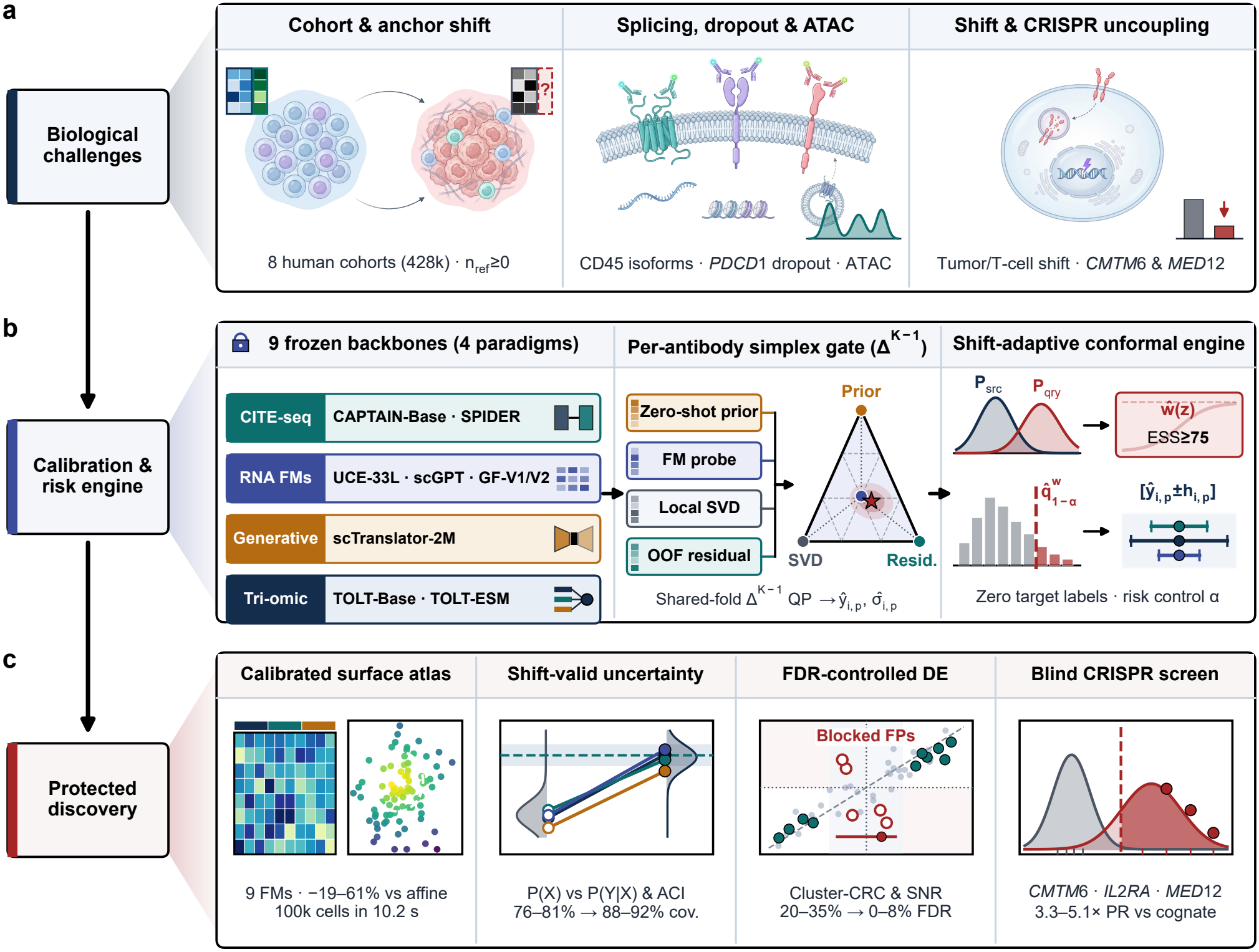
Overview of Simplex–Conformal (Δ-Conformal) calibration for uncertainty-certified single-cell surface-proteome prediction. **a**, Three biological challenges linking single-cell RNA to membrane proteins: scarce clinical reference anchors and cross-tissue transfer, missing or sparse cognate transcripts across spliced, chromatin-primed, and cognate-absent epitopes, and covariate shift or post-translational CRISPR uncoupling. **b**, Model-agnostic `AnnData`-native calibration and uncertainty engine operating across nine frozen foundation backbones spanning four paradigms. Per-antibody convex simplex gating (**ŵ**_*p*_ *∈* Δ^*K−*1^) blends pretrained priors with target-local and residual predictors, while zero-label density-ratio reweighting (ESS *≥* 75) transforms out-of-fold residuals into shift-valid prediction intervals [*ŷ*_*i,p*_ *± h*_*i,p*_] controlled by risk level *α*. **c**, Four protected biological readouts: calibrated cross-cohort and spatial surface atlases, shift-valid cell-level uncertainty with *P* (*X*) versus *P* (*Y* | *X*) closure, cluster-bias-controlled differential-protein and clinical gating, and blind detection of post-transcriptional and circuit-rewiring CRISPR uncoupling. Non-quantitative cellular and molecular schematic vignettes in panels a and c were prepared with generative illustration assistance and independently verified by the author.

Simplex–Conformal calibration addresses these failure modes through a two-stage statistical architecture that keeps foundation model weights frozen (Fig. 1b; mathematical formulation and Theorem 1 in Methods and Supplementary Note 1). Given query transcriptomes, optional spatial coordinates or chromatin accessibility, any frozen foundation backbone, and an optional paired reference cohort of size *n*_ref_ *≥* 0, the first stage builds up to four complementary predictors per antibody via out-of-fold cross-fitting. These pathways combine a frozen zero-shot protein prior when supplied by the backbone, a foundation-embedding ridge probe, a target-local singular value decomposition predictor, and an orthogonal out-of-fold residual estimator. Solving an exact per-antibody convex quadratic program over the probability simplex Δ^*K−*1^ weights these pathways automatically. It concentrates mass on low-variance pretrained priors when paired anchors are scarce and transitions smoothly toward target-local structure as reference size grows. When no paired reference cells exist, structural routing applies unlabeled cellular-manifold denoising to cognate-present receptors while routing cognate-absent epitopes to ESM-2 protein-sequence cross-attention. The second stage converts normalized out-of-fold residuals into cell- and antibody-specific prediction intervals [*ŷ*_*i,p*_ *± h*_*i,p*_] governed by a single miscoverage risk level *α*. Under biological domain shifts, density-ratio weights estimated solely from unlabeled source and query cells—stabilized by an effective-sample-size floor of 75—widen intervals without target antibody labels. This architecture protects calibrated proteome reconstruction, differential surface-protein testing, clinical immunophenotyping, and blind perturbation discovery (Fig. 1c).

All evaluations enforce donor-, tissue-, spatial-half-, perturbation-, or paralog-disjoint holdouts across eight public human atlases covering 12 biological contexts and 428,091 quality-controlled cells and spatial pixels (320,049 directly evaluated after balanced 32,000-cell stratification of GSE278572; Table 1). Seven external foundation backbones spanning all four modeling paradigms are benchmarked on an identical footing: paired CITE-seq translators CAPTAIN-Base [32] and SPIDER-scANVI [34], generative translator scTranslator-2M [33], and unimodal RNA foundation models UCE-33L [20], scGPT-33M [21], Geneformer-V2-104M [23], and Geneformer-V1-30M [22]. To dissect native heteroscedastic variance, paired chromatin inputs, and ESM-2 antibody sequence attention under controlled conditions, a lightweight tri-omic diagnostic probe (TOLT-Base) and its sequence-conditioned ablation (TOLT-ESM) are evaluated in parallel (Methods).

**Table 1.** Eight-cohort human multi-omic validation atlas spanning 12 biological contexts (428,091 quality-controlled cells and spatial pixels; 320,049 directly evaluated). The difference of 108,042 cells reflects balanced 32,000-cell stratification (4,000 NT controls plus 1,000 cells per perturbation across 28 CRISPRi targets) drawn from the 140,042 QC single-guide T cells in GSE278572. All evaluations enforce donor-, tissue-, spatial-half-, perturbation-, or paralog-disjoint holdouts with cohort-specific excision of non-biological isotype, IgGFc, or hashtag channels (Methods).

| **Cohort** | **Accession** | **Assay** | **QC Cells** | **ADTs** | **Biological Evaluation Scope** |
|---|---|---|---|---|---|
| Pediatric MIS-C PBMC | GSE166489 [2] | CITE + TCR | 162,777 | 188 | Inflammatory Fc artifact, fixed-gate transport, *TRBV11-2*<sup>+</sup> clones |
| Primary CD4<sup>+</sup> T CRISPRi | GSE278572 [16] | Perturb-CITE | 140,042 | 130 | Resting↔Stimulated shift, 3,640 KO–ADT screen, Perturb-DE |
| PBMC Trimodal TEA-seq | GSE158013 [12] | RNA+ATAC+ADT | 37,745 | 45 | *Cis*-chromatin zero-mRNA rescue, trimodal VAE benchmark |
| External Stuart BMMC | GSE128639 [10] | CITE-seq | 30,672 | 25 | Cross-donor transfer, zero-shot MSE rescue, legacy comparators |
| Myeloid IFN-γ Cas9 | GSE153056 [15] | ECCITE-seq | 20,729 | 4 | 8-family causal hierarchy (96 pairs), blind *CMTM6* discovery |
| NeurIPS Unseen BMMC | GSE194122 [40] | CITE-seq | 12,949 | 134 | 9-FM anchor scaling, 5-fold paralog-disjoint zero-shot, DE FDR |
| Solid-Tumor TME | GSE295704 [41, 42] | CITE-seq | 12,290 | 130 | Cross-cancer shift rescue, tumor DE flip blocking, CD45<sup>±</sup> parity |
| Five-Organ Spatial | GSE213264 [13] | Spatial-CITE | 10,887 | 224–274 | Tonsil, spleen, thymus, skin, GBM niches & uncoupling permutation |

### 2.2. Per-Antibody Calibration Rescues Nine Foundation Models Across Cohorts and Scales

Before using imputed surface proteomes for downstream biology, a persistent practical failure must be resolved. Pretrained foundation models and multimodal translators routinely lose ranking fidelity or suffer severe scale distortion when transferred to unseen donors, solid tumors, or intact tissues. Applying Δ-Conformal calibration identically across all nine frozen backbones and seven matched bone marrow, solid-tumor, and spatial holdout tasks yields a consistent cross-paradigm rescue (Fig. 2a–f; Table 2; Supplementary Fig. S1a; Supplementary Table S1). Across 371 matched evaluations, simplex calibration improves standalone linear probes in 92.2% of runs (342/371; two-sided paired Wilcoxon *p* = 1.8 *×* 10^*−*56^). Every individual model achieves highly significant within-family gains regardless of pretraining corpus, tokenization, or parameter count (*q*_FDR_ *≤* 1.0 *×* 10^*−*5^), while the remaining 29 non-improving runs occur mainly at tiny anchor budgets (*n*_ref_ *≤* 50) or low-signal single-pixel spatial halves without severe degradation (minimum Δ*r* = *−*0.014).

**Table 2.** Universal Δ^2^*/*Δ^3^ calibration, statistical significance, and Split-Conformal summary across all nine foundation backbones spanning four modeling paradigms. Averages at *n*_ref_ = 50 and *n*_ref_ = 250 span the exact seven matched cross-donor, tumor, and spatial tasks; win counts, within-family BH-FDR *q*-values (*m* = 9, two-sided paired Wilcoxon vs direct probe), and conformal medians span all matched calibrated runs per backbone (42 runs each for eight backbones; 35 runs for scTranslator-2M; full 95% CIs in Supplementary Table S1). Paradigm labels report pretraining cell scale for CAPTAIN (4M cells) and model parameter counts otherwise.

| **Backbone** | **Paradigm** | **Dir./Cal.** *r* | **Cal.** *r* | **MSE** | **Wins** | *q*<sub>FDR</sub> | **Cov90** | **Wid.90** |
| **(Simplex)** |  | (*n*=50) | (*n*=250) | (*n*=250) | (vs Dir.) | (vs Dir.) | (Med.) | (Med.) |
|---|---|---|---|---|---|---|---|---|
| CAPTAIN (Δ<sup>3</sup>) | CITE (4M cells) | 0.228 / **0.345** | **0.3877** | **0.935** | 39/42 | 1.1×10<sup>−9</sup> | 90.5% | 3.109 |
| UCE-33L (Δ<sup>2</sup>) | RNA (650M) | 0.269 / 0.272 | 0.3591 | 1.010 | 36/42 | 1.0×10<sup>−5</sup> | 90.8% | 3.471 |
| TOLT-ESM (Δ<sup>3</sup>) | Tri+ESM (35M) | 0.234 / 0.311 | 0.3558 | 0.988 | 39/42 | 1.0×10<sup>−10</sup> | **91.3%** | **2.855** |
| scGPT-33M (Δ<sup>2</sup>) | RNA (33M) | 0.242 / 0.253 | 0.3471 | 1.029 | 40/42 | 4.7×10<sup>−8</sup> | 90.7% | 3.279 |
| SPIDER (Δ<sup>3</sup>) | CITE (scANVI) | 0.239 / 0.264 | 0.3386 | 1.044 | **42/42** | 3.7×10<sup>−8</sup> | 91.1% | 3.319 |
| GF-V2 (Δ<sup>2</sup>) | RNA (104M) | 0.233 / 0.242 | 0.3380 | 1.046 | 36/42 | 8.1×10<sup>−8</sup> | 90.3% | 3.336 |
| TOLT-Base (Δ<sup>2</sup>) | Tri-omic (31M) | 0.234 / 0.245 | 0.3252 | 1.057 | 39/42 | 8.5×10<sup>−8</sup> | 90.5% | 3.224 |
| GF-V1 (Δ<sup>2</sup>) | RNA (30M) | 0.176 / 0.206 | 0.2992 | 1.109 | 38/42 | 8.1×10<sup>−8</sup> | 90.7% | 3.280 |
| scTranslator (Δ<sup>3</sup>) | Transl. (117M) | 0.101 / 0.163 | 0.2897 | 1.129 | 33/35 | 5.8×10<sup>−9</sup> | 91.1% | 3.256 |
| **Pooled 9 FMs (371 runs)** |  | **Mean** Δ*r* = +0.0344 **(**+0.0294, +0.0401**)** |  |  | **342/371** | 1.8×10<sup>−56</sup> | **90.3–91.3%** | – |

**Fig. 2.**
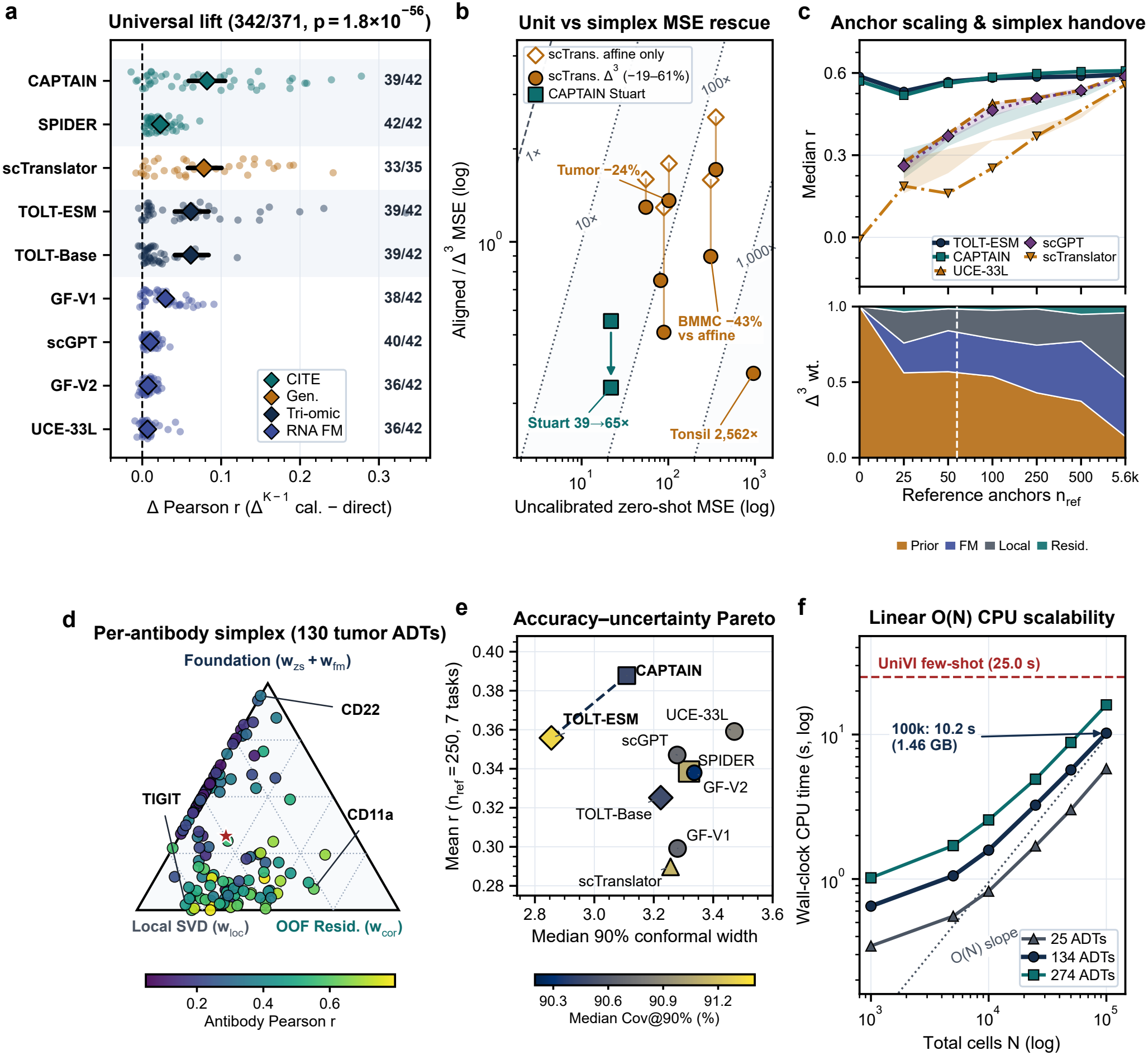
Universal cross-paradigm calibration, scale-distortion rescue, anchor scaling, simplex routing, Pareto frontier, and CPU scalability across nine foundation models. **a**, Paired Pearson *r* gain (Δ*r*, all 371 matched runs with mean diamonds and 95% bootstrap CIs) of Δ^2^*/*Δ^3^ calibration over standalone direct probes grouped by paradigm (342/371 improved, Wilcoxon *p* = 1.8 *×* 10^*−*56^). **b**, Log-scale uncalibrated versus Δ^3^-calibrated MSE compression across scTranslator-2M (43–2,562*×* total, including 18.8%–60.5% reduction beyond reference-only affine unit alignment; Supplementary Table S2) and CAPTAIN-Base (39.4–64.7*×*). **c**, Unseen-donor bone marrow (GSE194122, 134 ADTs) reference-budget scaling (*n*_ref_ = 0 *→* 5,584, top, with per-seed mean *±* s.d. ribbons) synchronized with empirical Δ^3^ simplex weight handover from pretrained priors to target-local and residual pathways (bottom). **d**, Barycentric Δ^3^ simplex routing across all 130 solid-tumor antibodies (GSE295704 T1*→*P1) colored by antibody Pearson *r*, highlighting extreme-vertex receptors CD22 (foundation), TIGIT (local SVD), and CD11a (OOF residual). **e**, Accuracy–uncertainty Pareto frontier comparing matched *n*_ref_ = 250 mean correlation (Table 2) against median 90% conformal interval width, with fill encoding median coverage. **f**, Wall-clock CPU runtime from 1,000 to 100,000 cells across 25, 134, and 274 antibodies relative to few-shot UniVI refitting (25.0 s on 45 ADTs).

For zero-shot multimodal translators, decomposing calibration error separates unit-scale alignment from genuine representation gain (Fig. 2b; Supplementary Table S2). Uncalibrated scTranslator-2M incurs severe target-scale mismatch across unseen donors, tumors, and spatial tissues, producing 43- to 2,562-fold raw MSE inflation relative to calibrated predictions. Fitting pure per-protein affine rescaling on reference cells removes the 34.6- to 194.6-fold platform unit offset across the five single-cell transfers, yet leaves median Pearson correlation near zero (*r* = 0.019–0.140). Applying Δ^3^ simplex calibration then cuts the remaining affine-aligned squared error by a further 18.8% to 60.5% at full reference size. Concurrently, median correlation rises by +0.28 to +0.65, reaching *r* = 0.789 on external Stuart bone marrow and 0.557 on NeurIPS bone marrow. Zero-shot CAPTAIN-Base outputs standardized scores that preserve strong cell ordering on external Stuart bone marrow while carrying a large unit offset; adding 25 paired target cells compresses total squared error 39.4-fold, reaching 64.7-fold compression at full reference size.

Evaluating unseen bone marrow transfers across anchor budgets explains why prior benchmarks reached conflicting conclusions about foundation models versus linear baselines (Fig. 2c). When paired clinical anchors are absent or scarce (*n*_ref_ *≤* 250), the simplex allocates dominant weight to pretrained priors, producing the largest correlation gains and enabling CITE-seq- and sequence-pretrained backbones to surpass target-local regression by a wide margin. As target reference size expands beyond 1,000 paired cells, simplex mass shifts smoothly from pretrained priors toward target-local and residual pathways (Fig. 2c, bottom), converging within |Δ*r*| *≤* 0.009 of local-regression parity across unimodal foundation models while preventing negative transfer and certifying coverage. Across all nine hematologic and solid-tumor continuity splits, calibrated foundation models outperform target-local scLinear [19] consistently and surpass legacy CITE-seq translators at a fraction of their runtime (Supplementary Fig. S1b,c; Supplementary Table S3). Within the 130-antibody solid-tumor panel, optimal Δ^3^ simplex weights vary markedly across individual receptors (mean local-SVD weight 0.50, foundation-plus-prior 0.33, out-of-fold residual 0.18): markers such as CD22 allocate 94.5% mass to pretrained foundation channels, TIGIT places 80.2% on local SVD, and CD11a assigns 62.9% to orthogonal residual correction (Fig. 2d).

Coupling simplex calibration with Split-Conformal intervals delivers tight 90% empirical coverage across exchangeable transfers, with backbone medians spanning 90.3% to 91.3% across all nine architectures (Table 2; Supplementary Fig. S1d). Enforcing exact Theorem 1 shared-*V*-fold partitioning with nested inner-CV penalty selection in the unified `AnnData`-native solver reproduces full-scale correlation within |Δ*r*| *≤* 0.0037 across bone marrow and solid tumors while lifting empirical coverage by 0.05 to 0.67 percentage points (Supplementary Table S4). Among all backbones, the heteroscedastic TOLT-ESM probe attains the narrowest intervals, placing TOLT-ESM and calibrated CAPTAIN-Base jointly on the accuracy–uncertainty Pareto frontier (Fig. 2e). End-to-end profiling confirms linear *O*(*N*) scaling, calibrating 100,000 cells across 134 surface proteins in 10.2 seconds with less than 1.5 GB of peak memory on standard workstation hardware (Fig. 2f). These gains apply whenever paired reference cells cover the target panel and transcripts are well sampled, motivating systematic dissection of which auxiliary signals rescue membrane prediction when cognate mRNA is missing, sparse, or chromatin-primed.

### 2.3. Biological Signal Hierarchy When Cognate mRNA Is Missing, Sparse, or Chromatin-Primed

Across zero-shot antibody panels (*n*_ref_ = 0), molecule-starved spatial pixels, and dropout-prone immune lineages, single-cell RNA counts frequently fail to reflect membrane receptor levels. Dissecting three multi-omic regimes establishes a clear biological hierarchy defining which auxiliary signals restore surface fidelity and when local paired anchors remain indispensable (Fig. 3a–f).

**Fig. 3.**
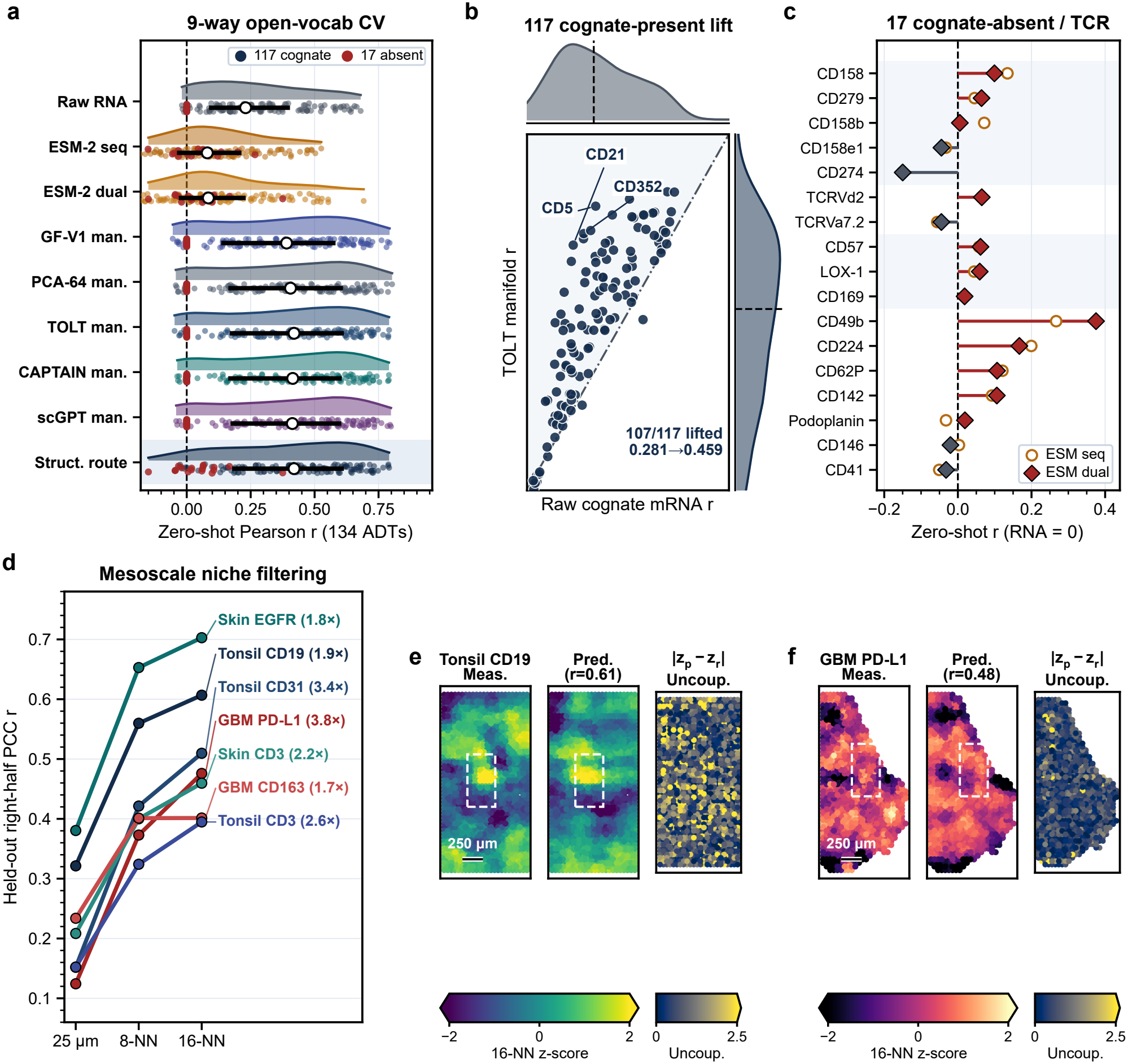
Complementary biological modalities resolve zero-shot unseen antibodies and five-tissue spatial proteomics. **a**, Nine-way distributions under 5-fold paralog-disjoint Leave-Antibodies-Out cross-validation (*n*_ref_ = 0, 134 held-out antibodies, 12,949 unseen bone marrow cells), contrasting unlabeled cellular-manifold denoising against ESM-2 sequence-only, neural dual, and structural routing. **b**, Paired scatter across the 117 cognate-present antibodies comparing unlabeled TOLT manifold denoising against raw cognate mRNA (107/117 lifted, median 0.459 vs 0.281). **c**, Per-antibody zero-shot recovery across the 17 cognate-absent, TCR-variable, and glycan epitopes where RNA-only methods score 0.000 while ESM-2 cross-attention recovers positive signal (median *r* = 0.045–0.059). **d**, Held-out right-half (*x >* median(*x*)) progression from 25-*µ*m pixels to 8-NN and mesoscale 16-NN niche reconstruction (1.7–3.8*×* gains; full-panel Moran’s *I* and 200-permutation nulls in Supplementary Fig. S2). **e,f**, Measured versus held-out right-half Δ^3^-predicted 16-NN spatial maps on shared *z*-score scales (with anatomical ROIs, 250-*µ*m scale bars, and |*z*_prot_ *− z*_rna_| uncoupling strips) for tonsil CD19 B-cell follicles (*r* = 0.61; **e**) and glioblastoma PD-L1 microdomains (*r* = 0.48; **f**).

First, to test zero-shot prediction of unseen antibodies without homologous sequence leakage, 698 non-control antibodies were mapped to reviewed human Swiss-Prot sequences including *PTPRC* splice isoforms and embedded with frozen ESM-2 [43]. Accuracy was assessed under strict five-fold paralog-disjoint Leave-Antibodies-Out cross-validation across 134 held-out bone marrow antibodies (Methods). Separating the 117 cognate-present receptors from the 17 cognate-absent, T-cell receptor variable, and glycan epitopes reveals a sharp negative-to-positive scientific dissection (Fig. 3a–c). Whenever a cognate gene is detected in the transcriptome matrix, droplet sparsity accounts for virtually all recoverable zero-shot signal. Projecting raw cognate RNA onto an unlabeled query cellular-state manifold—requiring zero protein-sequence parameters and zero target antibody labels—nearly doubles overall 134-antibody median correlation over raw cognate mRNA, from 0.23 to 0.42 (*q* = 6.9 *×* 10^*−*19^). Across the 117 cognate-present receptors, unlabeled TOLT manifold denoising lifts 107 of 117 receptors (91.5%) above raw cognate mRNA (median *r* = 0.459 versus 0.281), matching local PCA-64 (0.458) closely alongside CAPTAIN (0.466) and scGPT (0.475) manifolds. Conversely, across the 17 cognate-absent, rearranged TCR-variable, and glycan epitopes (such as CD57) where every transcript-only predictor scores 0.000, ESM-2 protein-sequence cross-attention recovers only a modest positive floor (median *r* = 0.045 sequence-only, 0.059 neural dual; *r* = 0.051 excluding one audited LOX-1/*OLR1* alias mismatch, Methods; Fig. 3c). Sequence language models alone therefore cannot solve zero-shot cross-tissue proteomics; structural routing by cognate presence captures manifold denoising wherever transcripts exist while restricting sequence attention to cognate-absent epitopes.

Second, in five intact human organs profiled by Spatial-CITE-seq—tonsil, spleen, thymus, skin, and glioblastoma [13]— spatial permutation tests on purely observed profiles confirm that mRNA–protein discordance organizes into statistically significant tissue microdomains across tonsil, skin, and glioblastoma (*q ≤* 0.013; Supplementary Fig. S2c,d). Across this tissue boundary, uncalibrated zero-shot sequence transfer fails uniformly (TOLT-ESM median *r* = *−*0.007 to *−*0.077 spanning neural-dual [*−*0.007 to *−*0.066] and sequence-only [*−*0.029 to *−*0.077] modes), proving that paired local reference anchors remain indispensable for spatial proteome mapping. Once calibrated on left-half reference pixels, held-out right-half 25-*µ*m pixels maintain nominal 88% to 94% Split-Conformal coverage despite single-pixel capture shot noise (Supplementary Fig. S2a). Mesoscale 16-nearest-neighbor aggregation then suppresses this shot noise 1.7- to 3.8-fold to resolve anatomical niches—including the epidermal EGFR boundary in skin, CD19-positive B-cell follicles and CD31-positive vasculature in tonsil (Fig. 3d,e), and discrete PD-L1 and CD163 microdomains in glioblastoma (Fig. 3f)—while preserving full-panel spatial autocorrelation (Supplementary Fig. S2b).

Third, in trimodal human PBMCs profiled by TEA-seq [12], paired chromatin accessibility directly buffers transcriptional dropout (Supplementary Fig. S3a–d; Supplementary Table S5). Adding scATAC-seq lifts prediction accuracy over RNA-only profiles across all ten cross-well and cross-donor splits by rescuing surface prediction inside cells with zero detectable cognate mRNA across all 12 tested dropout receptors. Myeloid CD11c exemplifies this epigenomic buffering: promoter chromatin at *ITGAX* remains accessible in over half of myeloid cells even when transcripts drop out, yet remains closed in T cells. Head-to-head against trimodal variational autoencoders, Δ^2^-calibrated TOLT surpasses UniVI [31] across all five few-shot splits by an average of 0.135 in correlation and 23.0 percentage points in nine-lineage gating accuracy while running 24.1-fold faster on average (19.2-fold cross-well). At full reference size, calibrated TOLT matches UniVI at up to 26-fold lower latency and consistently exceeds MultiVI and scMoMaT (Supplementary Table S5). Having established how simplex calibration and auxiliary modalities restore point fidelity across reference budgets and sparse regimes, the remaining challenge is certifying cell-level reliability when biological distributions shift.

### 2.4. Zero-Label Shift Reweighting Maintains Valid Uncertainty Across Tumors and T-Cell Activation

In clinical oncology and immunology, a predictor calibrated on one tumor type or resting immune state is commonly deployed on an unstained biopsy or stimulated T-cell population whose cellular composition differs sharply from the reference cohort. Dependable uncertainty quantification therefore demands tight finite-sample parity on exchangeable cohorts alongside label-free adaptation under biological shift (Fig. 4a– f; Supplementary Note 2). On matched cross-donor transfers, default out-of-fold Split-Conformal agrees with strict held-out 70/30 nested Split-Conformal within 0.28 percentage points at full scale while avoiding the 1.2- to 1.4-fold interval inflation caused by sample splitting on scarce anchors (Fig. 4a; Supplementary Fig. S4a; Supplementary Table S6). Sensitivity analysis verifies that target miscoverage *α* serves as the sole risk-governing parameter across nominal coverage targets at invariant correlation, whereas internal numerical stabilizers exert negligible effect (Fig. 4b).

**Fig. 4.**
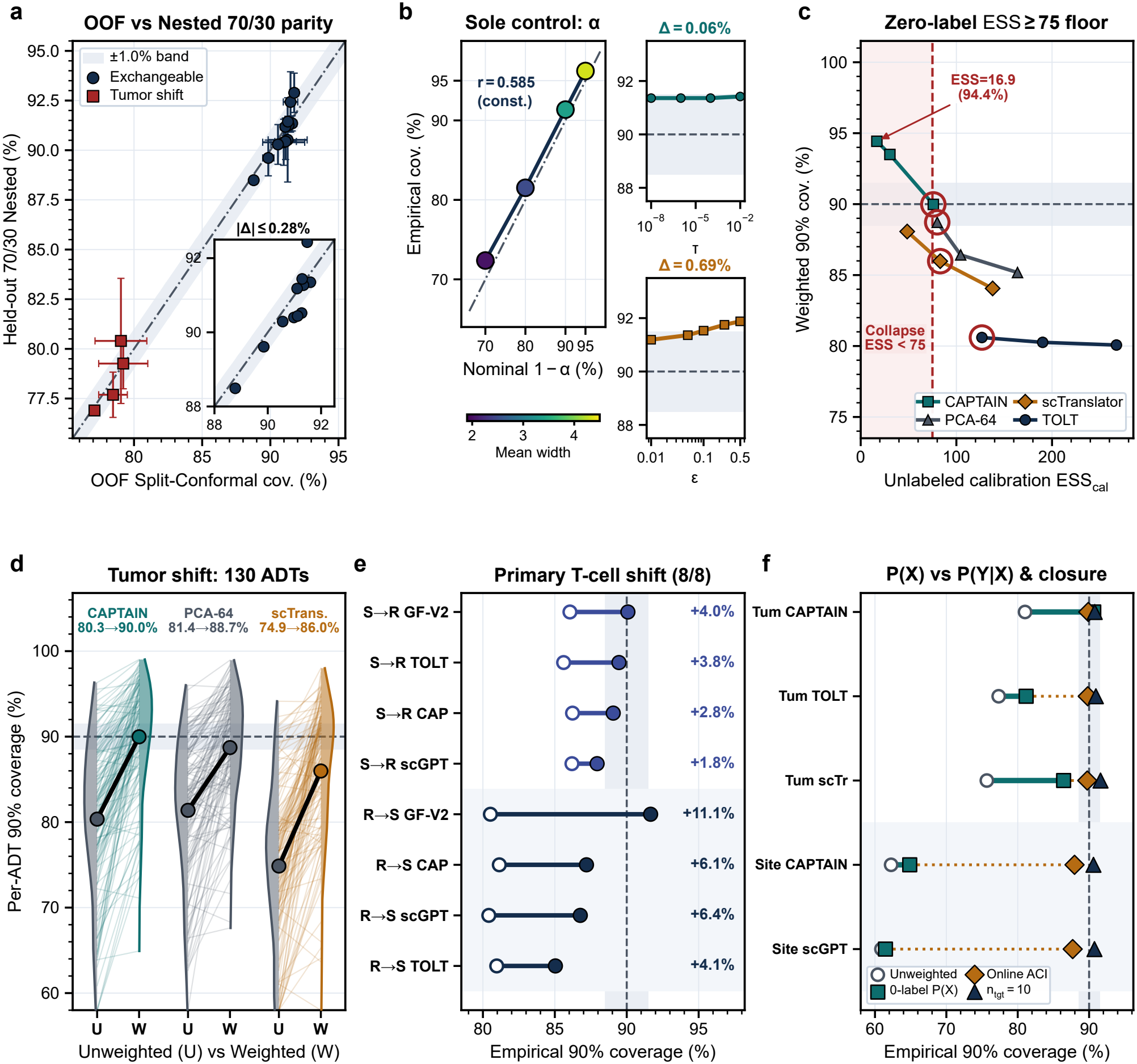
Finite-sample conformal validity, single-parameter risk control, unlabeled ESS guarding, zero-label shift rescue, and *P* (*X*)-versus-*P* (*Y* | *X*) closure. **a**, Coverage parity between OOF Split-Conformal and held-out 70/30 nested Split-Conformal across five cross-donor tasks and four budgets (full-cohort |Δ| *≤* 0.28%; width efficiency in Supplementary Fig. S4a). **b**, Target miscoverage *α ∈* [0.05, 0.30] cleanly governs coverage and interval width at constant *r* = 0.585, whereas numerical stabilizers *τ* and *ε* remain invariant. **c**, Unlabeled effective-sample-size floor (ESS *≥* 75) under 5-fold cross-fitted OOF weights preserves 0.0% infinite intervals while rejecting low-ESS weight collapse (CAPTAIN ESS = 16.9, 94.4% over-coverage; complete 24-setting OOF matrix in Supplementary Fig. S4b). **d**, Per-antibody paired slopegraphs across all 130 solid-tumor antibodies using exact order-statistic unweighted means and strict 5-fold OOF weighted coverages for CAPTAIN-Base (80.3% *→* 90.0%), PCA-64 (81.4% *→* 88.7%), and scTranslator-2M (74.9% *→* 86.0%). **e**, Zero-label bidirectional rescue across all eight primary human CD4^+^ T-cell activation shifts (GSE278572; Geneformer-V2-104M 80.5% *→* 91.7%). **f**, Quantitative *P* (*X*) versus *P* (*Y* | *X*) shift decomposition and zero-refit closure across solid-tumor (T1*→*P1) and reverse cross-site marrow (s4d9*→*s2d4) shifts: teal segments show zero-label covariate lift 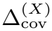, while Online ACI (ochre diamonds, 87.7%–89.9%) and ten target anchor cells (*n*_tgt_ = 10, navy triangles, 90.6%–91.6%) close residual conditional drift without refitting (Supplementary Table S8).

Under sharp distributional shift across tissues, clinical sites, or activation states, unweighted conformal intervals lose nominal validity. Coverage drops from 90% down to roughly 75% to 81% in both cross-cancer solid-tumor transfer (T1*↔*P1 [41, 42]) and primary human CD4-positive T-cell activation [16], and falls further to 60.9%–66.5% on asymmetric cross-site bone marrow transfer (s4d9*→*s2d4). Applying Tibshirani likelihood-ratio reweighting [36] estimated solely from unlabeled source and query representations raises empirical coverage across all 24 solid-tumor configurations and all eight primary T-cell activation shifts (Fig. 4d,e; Supplementary Fig. S4b,c; Supplementary Table S7; full-cohort shift and DE audits use CAPTAIN embedding-only Δ^2^, Methods). On the primary unified five-fold cross-fitted out-of-fold benchmark (solid tumors and reverse cross-site bone marrow), enforcing an unlabeled effective-sample-size floor of 75 rejects weight collapse and keeps infinite mass at 0.0% across every selected setting. Without this guard, aggressive regularization collapses effective sample size to 16.9, over-covering to 94.4% under out-of-fold weights and triggering 90.2% infinite-interval blow-ups under uncross-fitted weights (Fig. 4c). Under this guard, zero-label reweighting recovers coverage across solid tumors (PCA-64 81.4% to 88.7%; CAPTAIN-Base 80.3% to 90.0%, OOF AUROC 0.9985, *p* = 9.8 *×* 10^*−*23^), with forward-shift recovery tracking unlabeled embedding separation (*r*_*s*_ = 0.74, *p* = 0.037; Fig. 4d; Supplementary Table S7). An independent directional validation across all eight primary CD4-positive T-cell activation shifts under fixed regularization (*C* = 0.10, *c* = 25; Methods) likewise lifts coverage uniformly across every backbone (Geneformer-V2 80.5% to 91.7%, *p* = 5.2 *×* 10^*−*23^; Fig. 4e).

Decomposing total miscoverage into covariate-shift repair 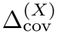 and irreducible conditional residual 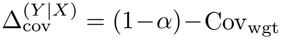 clarifies when unlabeled weighting suffices and how remaining drift is closed (Fig. 4f; Supplementary Table S8). Under the exact shared-fold `tolt_v5` solver (matching Table S7 within 0.7 pp), zero-label weighting eliminates the solid-tumor shortfall on CAPTAIN-Base 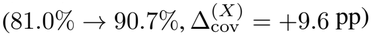 and removes 75% of the deficit on scTranslator-2M (75.7% *→* 86.4%, +10.8 pp), whereas TOLT-Base retains an 8.8 pp conditional gap (77.3% *→* 81.2%). On reverse cross-site bone marrow transfer (s4d9*→*s2d4, unweighted coverage 60.9%–62.3%), unlabeled separation is strong (OOF AUROC 0.942–0.981; ESS = 223–462), yet zero-label weighting lifts coverage by only +0.6 to +2.6 pp. Over 90% of that shortfall (25.1–28.5 pp) therefore reflects site-specific conditional staining shift *P*_tgt_(*Y* | *X*) *≠ P*_src_(*Y* | *X*). Whenever 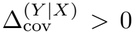, exact order-statistic quantile recalibration on just 10 labeled target cells (0.2% of query cells, zero refitting) restores nominal 90% coverage across all five shifts (90.6%– 91.6%; 89.9%–90.3% at *n*_tgt_ = 100). Likewise, Online Adaptive Conformal Inference (ACI) [37] closes the remaining gap sequentially without refitting, reaching 89.7%–89.9% on solid tumors and 87.7%–88.0% on cross-site staining drift (Fig. 4f; Supplementary Table S8). Beyond observational tissue shifts, genetic perturbations can directly rewire *P* (*Y* | *X*) itself, prompting a direct test of how calibrated uncertainty behaves under causal intervention.

### 2.5. Genetic Perturbations Expose a Biological Speed Limit and Enable Blind Uncoupling Discovery

A central question for virtual-cell modeling is whether scaling transcriptomic foundation models enables accurate prediction of cell-surface remodeling after genetic perturbation, or whether post-transcriptional and circuit-rewiring mechanisms impose a universal biological ceiling. All models were calibrated exclusively on unperturbed non-targeting controls and evaluated zero-transfer across knockouts in two orthogonal Perturb-CITE-seq systems. These span myeloid IFN-*γ* CRISPR-Cas9 screening across 96 pairs and eight model families [15] and primary human CD4-positive T-cell CRISPRi screening across 3,640 knockout–protein pairs and five paradigms [16], revealing a conserved causal hierarchy (Fig. 5a–f; Table 3).

**Table 3.**
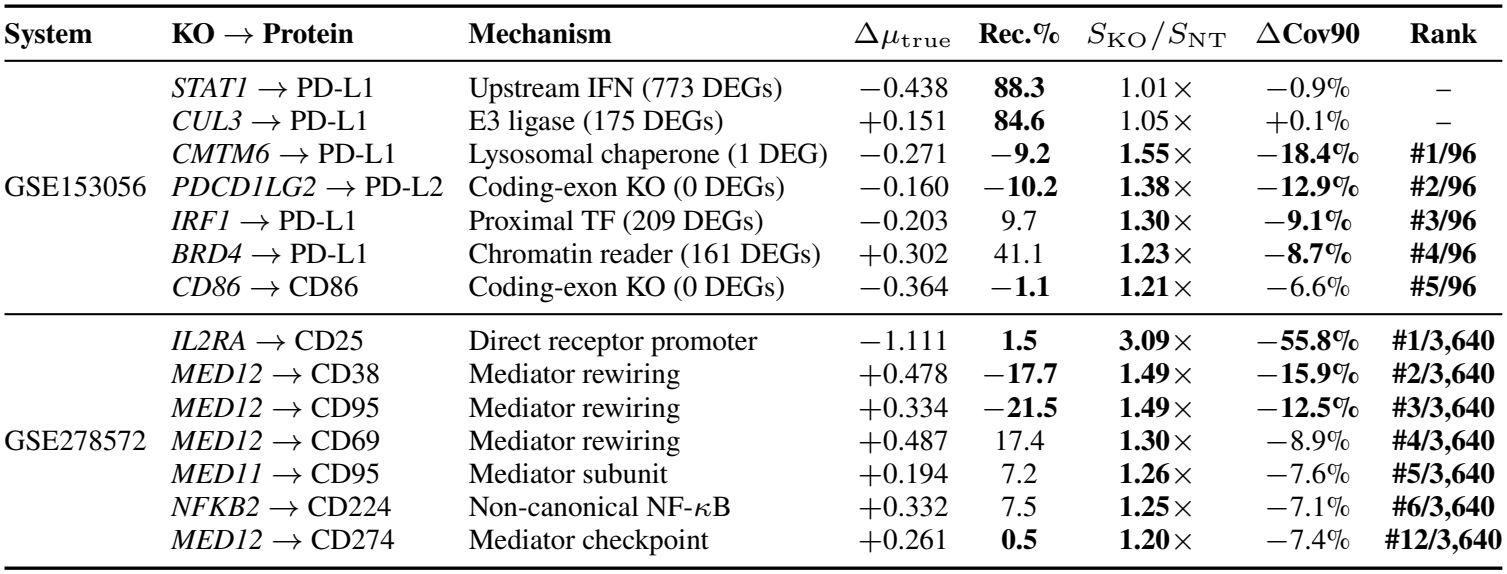
Dual-system causal perturbation hierarchy and blind conformal discovery across myeloid CRISPR-Cas9 (GSE153056, 96 pairs) and primary human CD4^+^ T-cell CRISPRi (GSE278572, 3,640 pairs). Representative top-ranked causal breakdowns and upstream controls are shown alongside true surface shift (Δ*µ*_true_), shift recovery, conformal nonconformity ratio (*S*_KO_*/S*_NT_), and empirical 90% coverage change (ΔCov@90% vs held-out NT controls), displaying TOLT-Base values for GSE153056 and 5-paradigm consensus means for GSE278572.

| **System** | **KO → Protein** | **Mechanism** | Δ*µ*<sub>true</sub> | **Rec.%** | *S*<sub>KO</sub>/*S*<sub>NT</sub> | Δ**Cov90** | **Rank** |
|---|---|---|---|---|---|---|---|
| GSE153056 | *STAT1* → PD-L1 | Upstream IFN (773 DEGs) | −0.438 | **88.3** | 1.01× | −0.9% | – |
|  | *CUL3* → PD-L1 | E3 ligase (175 DEGs) | +0.151 | **84.6** | 1.05× | +0.1% | – |
|  | *CMTM6* → PD-L1 | Lysosomal chaperone (1 DEG) | −0.271 | −**9.2** | **1.55**× | −**18.4%** | **#1/96** |
|  | *PDCD1LG2* → PD-L2 | Coding-exon KO (0 DEGs) | −0.160 | −**10.2** | **1.38**× | −**12.9%** | **#2/96** |
|  | *IRF1* → PD-L1 | Proximal TF (209 DEGs) | −0.203 | 9.7 | **1.30**× | −**9.1%** | **#3/96** |
|  | *BRD4* → PD-L1 | Chromatin reader (161 DEGs) | +0.302 | 41.1 | **1.23**× | −**8.7%** | **#4/96** |
|  | *CD86* → CD86 | Coding-exon KO (0 DEGs) | −0.364 | −**1.1** | **1.21**× | −6.6% | **#5/96** |
| GSE278572 | *IL2RA* → CD25 | Direct receptor promoter | −1.111 | **1.5** | **3.09**× | −**55.8%** | **#1/3,640** |
|  | *MED12* → CD38 | Mediator rewiring | +0.478 | −**17.7** | **1.49**× | −**15.9%** | **#2/3,640** |
|  | *MED12* → CD95 | Mediator rewiring | +0.334 | −**21.5** | **1.49**× | −**12.5%** | **#3/3,640** |
|  | *MED12* → CD69 | Mediator rewiring | +0.487 | 17.4 | **1.30**× | −8.9% | **#4/3,640** |
|  | *MED11* → CD95 | Mediator subunit | +0.194 | 7.2 | **1.26**× | −7.6% | **#5/3,640** |
|  | *NFKB2* → CD224 | Non-canonical NF-*κ*B | +0.332 | 7.5 | **1.25**× | −7.1% | **#6/3,640** |
|  | *MED12* → CD274 | Mediator checkpoint | +0.261 | **0.5** | **1.20**× | −7.4% | **#12/3,640** |

**Fig. 5.**
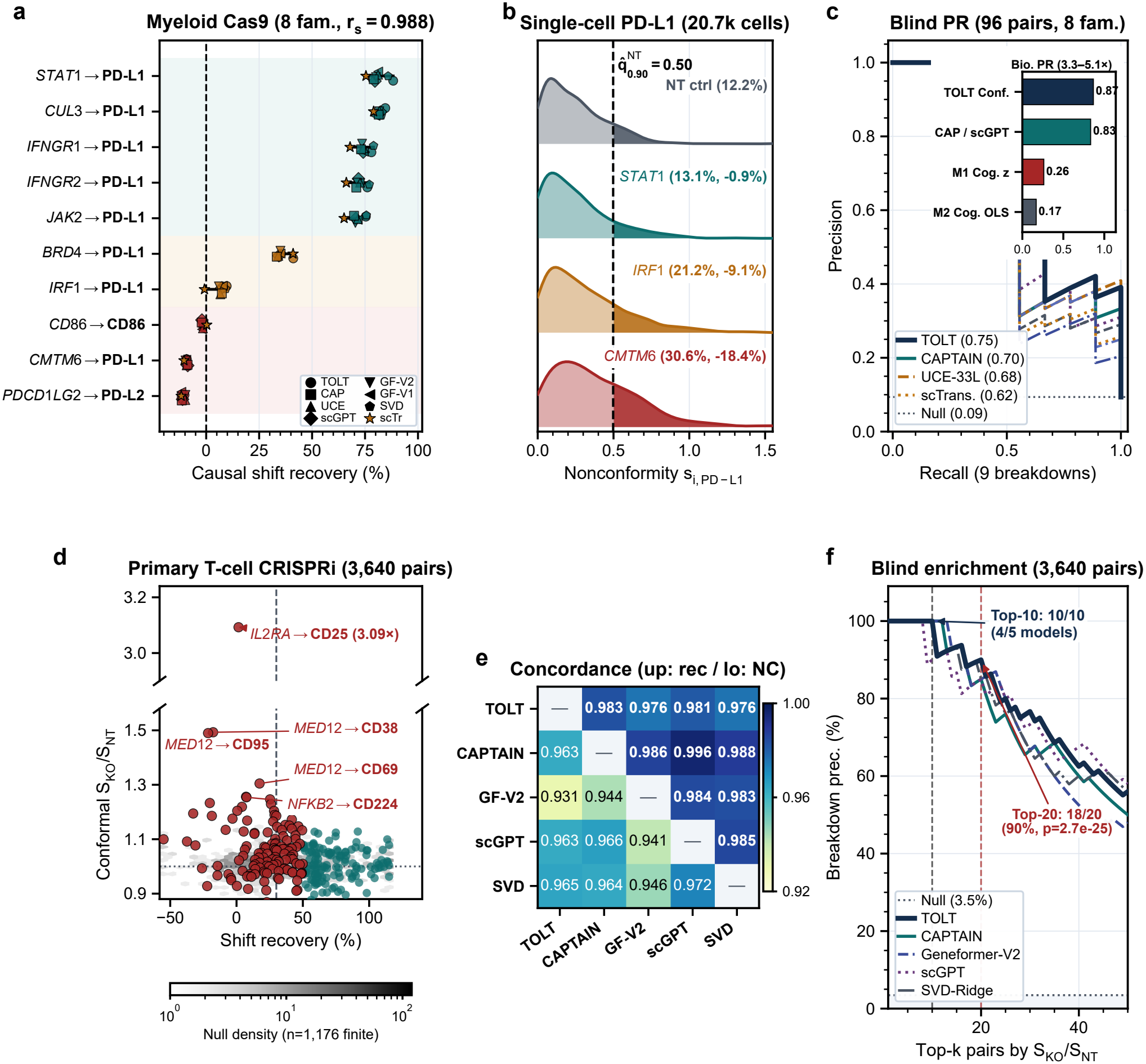
Universal perturbation boundary and blind conformal target discovery across myeloid and primary T-cell screens. **a**, Three-tier causal recovery hierarchy on myeloid CRISPR-Cas9 (GSE153056, 20,729 cells) showing architecture-invariant behavior across eight model families including local SVD-Ridge (median Spearman *r*_*s*_ = 0.988). **b**, Single-cell PD-L1 conformal nonconformity densities showing right-tail miscoverage past the NT threshold 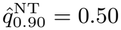 (*CMTM6 −*18.4% coverage vs *STAT1 −*0.9%). **c**, Eight-family blind precision–recall curves across all 96 GSE153056 pairs (consensus tier TOLT ROC-AUC = 0.948, PR-AUC = 0.750, 5/5 Top-5 precision, *p* = 2.1 *×* 10^*−*6^); upper-right inset shows strictly non-circular measured-biology PR-AUC comparing whole-transcriptome conformal screening (0.867 TOLT, 0.833 CAPTAIN/scGPT) against single-gene model-free cognate *z*-discordance (M1, 0.262) and cognate OLS residuals (M2, 0.169; 3.3–5.1*×* gain, Supplementary Table S10). **d**, Primary human CD4^+^ T-cell CRISPRi landscape (GSE278572, 3,640 pairs; *n* = 1,176 finite null pairs) highlighting *IL2RA→*CD25 (3.09*×*) and *MED12→*CD38/CD95/CD69 circuit rewiring. **e**, Five-paradigm concordance matrix on GSE278572 (upper: shift recovery, median *r*_*s*_ = 0.984; lower: nonconformity ratio, mean *r*_*s*_ = 0.955). **f**, Blind Top-10 and Top-20 enrichment across all 3,640 T-cell pairs (TOLT 18/20 = 90%, *p* = 2.7 *×* 10^*−*25^; full alarm heatmaps in Supplementary Fig. S5).

In myeloid cells, every tested architecture—from 650M-parameter UCE-33L and 4M-cell CAPTAIN to simple local SVD-Ridge—reproduces the exact same three-tier ordering, with pairwise median Spearman correlation 0.988 (Fig. 5a). That parameter-free local SVD-Ridge matches million-cell transformers proves directly that the perturbation ceiling is imposed by post-transcriptional biology, not model capacity. Direct inspection of measured RNA and measured protein counts—independent of any model output—separates these tiers cleanly (Supplementary Note 3; Supplementary Table S9). Upstream interferon-pathway knockouts (*STAT1, IFNGR1, IFNGR2*, and *JAK2*) induce 490 to 773 transcriptome-wide RNA differentially expressed genes and deplete *CD274* mRNA in lockstep with surface PD-L1 (*q*_RNA_ *<* 10^*−*30^); similarly, *CUL3* deletion alters 175 RNA genes and raises *CD274* mRNA (+0.160, *q*_RNA_ = 1.3 *×* 10^*−*5^) [44]. Every transcript-conditioned architecture recovers these transcriptional cascades reliably. By contrast, three perturbations are virtually silent at the transcriptome level, inducing 0 to 1 RNA DEGs across 18,649 genes while leaving measured cognate mRNA statistically unchanged (*q*_RNA_ = 0.135–0.771). These comprise the lysosomal stabilizer *CMTM6* on PD-L1 [45, 46] and direct coding-exon knockouts of *PDCD1LG2* on PD-L2 and *CD86* on CD86, each strongly depleting surface protein. Every transcript-conditioned model fails uniformly on these uncoupled loci, pushing single-cell prediction residuals far past the non-targeting conformal threshold (Fig. 5b).

Inverting this failure into a blind discovery screen—ranking all 96 pairs strictly by conformal nonconformity ratio without perturbation labels—demonstrates why whole-transcriptome conformal screening decisively outperforms direct model-free RNA-versus-ADT comparison (Fig. 5c; Supplementary Tables S9 and S10). Because single-cell cognate mRNA (*CD274, CD86, HAVCR2*) suffers severe droplet dropout, model-free cognate *z*-discordance (|Δ*z*_ADT_| *−* |Δ*z*_mRNA_|) and single-gene cognate OLS residuals frequently misclassify canonical IFN-*γ* transcriptional knockouts as uncoupled. Across the three transcriptomically silent measured-uncoupling loci, those single-gene baselines achieve only 0.262 and 0.169 PR-AUC (1/3 and 0/3 Top-5 hits; 0.702 and 0.526 ROC-AUC among the 22 significant protein shifts). Conditioning on the entire co-regulated transcriptome absorbs upstream IFN-*γ* cascades cleanly, lifting PR-AUC 3.3- to 5.1-fold across every whole-transcriptome model (ROC-AUC 0.986–0.993 overall; 0.930– 0.965 among the 22 significant shifts). Heteroscedastic TOLT leads at 0.867 PR-AUC with all 3/3 hits inside Top 5 (Fisher *p* = 7.0 *×* 10^*−*5^), ahead of CAPTAIN and scGPT (0.833 PR-AUC, 2/3 Top-5) and leak-free local SVD-Ridge (0.810 PR-AUC, 2/3 Top-5). Unnormalized whole-transcriptome raw residuals (M3, fitted strictly on control cells) reach 0.833 PR-AUC and 2/3 Top-5 hits without coverage certification, confirming that heteroscedastic conformal normalization both sharpens ranking and supplies cell-level coverage-collapse diagnostics (*−*18.4 pp on *CMTM6* versus *−*0.9 pp on *STAT1*). Against the broader nine-pair consensus breakdown set adding *IRF1* and *BRD4*, all eight families achieve ROC-AUC 0.89 to 0.95, with TOLT placing all 5/5 Top-5 hits at 100% precision (*p* = 2.1 *×* 10^*−*6^; Supplementary Fig. S5a,b).

Scaling 38-fold to 3,640 knockout–protein pairs in primary human CD4-positive T cells confirms both architectural invariance—including full local SVD-Ridge parity—and proteome-scale discovery power (Fig. 5d–f; Table 3; Supplementary Fig. S5c). All five paradigms converge on an identical causal ranking, with median shift-recovery Spearman correlation 0.984 (Fig. 5e). Ranked blind across all 3,640 pairs, conformal residuals reach full-screen consensus ROC-AUC 0.67–0.68 (PR-AUC 0.26–0.29; severe-breakdown ROC-AUC 0.73–0.76), achieving 100% Top-10 precision across four of five paradigms and 90% Top-20 precision on TOLT (*p* = 2.7 *×* 10^*−*25^; Fig. 5f; Supplementary Table S9). Strict leave-one-model-out evaluation—removing the scored architecture from breakdown ground truth entirely, and independently scoring each deep foundation model against linear local SVD-Ridge alone—confirms zero circularity inflation (LOMO ROC-AUC 0.670–0.678, PR-AUC 0.256–0.288; 9/10 to 10/10 Top-10 and 17/20 to 18/20 Top-20 hits, *p ≤* 6.9 *×* 10^*−*23^; Supplementary Table S10). At the top of the screen, direct promoter silencing of *IL2RA* ablates CD25 without globally remodeling the T-cell transcriptome, driving a 3.09-fold residual surge and 55.8 percentage point coverage drop. Beyond direct receptor silencing, blind conformal screening uncovers widespread Mediator-complex circuit rewiring. Deleting the Mediator kinase-module subunit *MED12* or core subunit *MED11*—known to invert resting-versus-stimulated T-cell effector circuits [16, 47]—decouples and reverses unperturbed RNA–protein predictions (*−*17.7% to *−*21.5% shift recovery) on CD38, CD95, CD69, CD71, and PD-L1 alongside *NFKB2*–CD224 and *BATF*–CD48 (Fig. 5d; Table 3). Cross-checking all seven top blind Mediator targets (*MED12* on CD38, CD95/*FAS*, CD69, CD33, CD274, and CD54/*ICAM1*, plus *MED11* on CD95) against independent bulk RNA-seq DESeq2 profiles from the original study [16] confirms that 7/7 cognate transcripts are genuinely upregulated (+0.50 to +2.29 log_2_ fold change; 6/7 at *p*_adj_ *≤* 1.4 *×* 10^*−*3^; Supplementary Table S10). Thus, while cognate mRNA increases, bidirectional resting-versus-stimulated activation inversion flips unperturbed whole-transcriptome predictors into opposite-sign errors, demonstrating that conformal residuals expose both transcriptomically silent post-translational loss and global-versus-target regulatory circuit inversion.

### 2.6. Uncertainty Gating Prevents False Discoveries in Oncology, Spatial, Perturbation, and Clinical Analyses

The decisive test of cross-modal calibration is whether it prevents erroneous biological conclusions when investigators interrogate imputed surface proteomes (Fig. 6a–f; Table 4; Supplementary Note 4). Across solid-tumor compartments, hematologic lineages, intact skin niches, and T-cell CRISPR screens, naive differential-expression testing on predicted proteins exhibits severe false-discovery inflation against measured ADT ground truth. Empirical FDR ranges from 19.4% to 35.0% across well-powered single-cell and skin contrasts and climbs to 73.0%–75.0% on sparse spatial tonsil and glioblastoma pixels (Fig. 6a,b; Table 4). In the solid-tumor transfer cohort, inflating Welch variance with per-cell imputation error leaves the 21.2% false-discovery rate unchanged, because correlated tissue-shift bias *b*_*g,p*_ = *O*(1) does not vanish with cluster size.

**Table 4.**
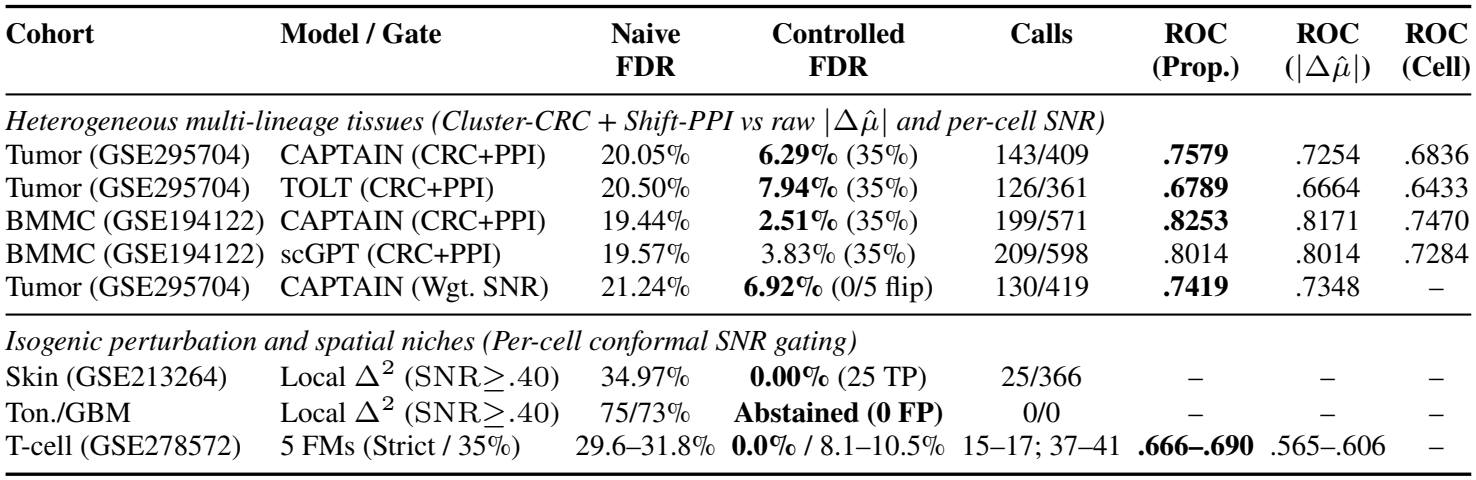
Regime-matched conformal differential surface-protein risk control suppresses empirical false-discovery rates across heterogeneous tissues, spatial niches, and isogenic perturbations. Top: Cluster-CRC with localized Shift-PPI debiasing 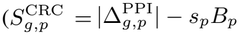; Rows 1–4 use the exact shared-fold `tolt_v5` solver with CAPTAIN embedding-only Δ^2^, yielding *n*=409 naive tumor calls, whereas Row 5 reports the independent-fold shift-weighted audit with *n*=419 naive calls) beats per-cell conformal SNR on 4/4 heterogeneous tissue–backbone pairs and beats or matches raw 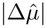on 4/4 pairs (displaying 35% tight-budget FDR; single-donor automatic *α*_FDR_ = 0.05 cuts yield 16.4%–19.5% FDR vs 16.6%–19.5% for matched 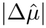; shift-weighted per-cell tight gate reaches 6.92% FDR while blocking 5/5 sign flips; Supplementary Table S11). Bottom: Isogenic perturbation and spatial contrasts where per-cell conformal SNR tracks error directly, reaching 0.00% strict-gate FDR on skin and primary T-cell CRISPRi under canonical thresholds 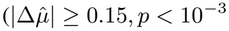 vs true |Δ*µ*| *≥* 0.15, *q <* 0.01; 15–17 unrounded calls, or 18 for TOLT under four-decimal rounding at *KLF2*–CD62L 0.2499*×*; 35%-budget FDR 8.1%–10.5% vs 20.0%–22.0% for 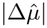; Supplementary Table S11).

**Fig. 6.**
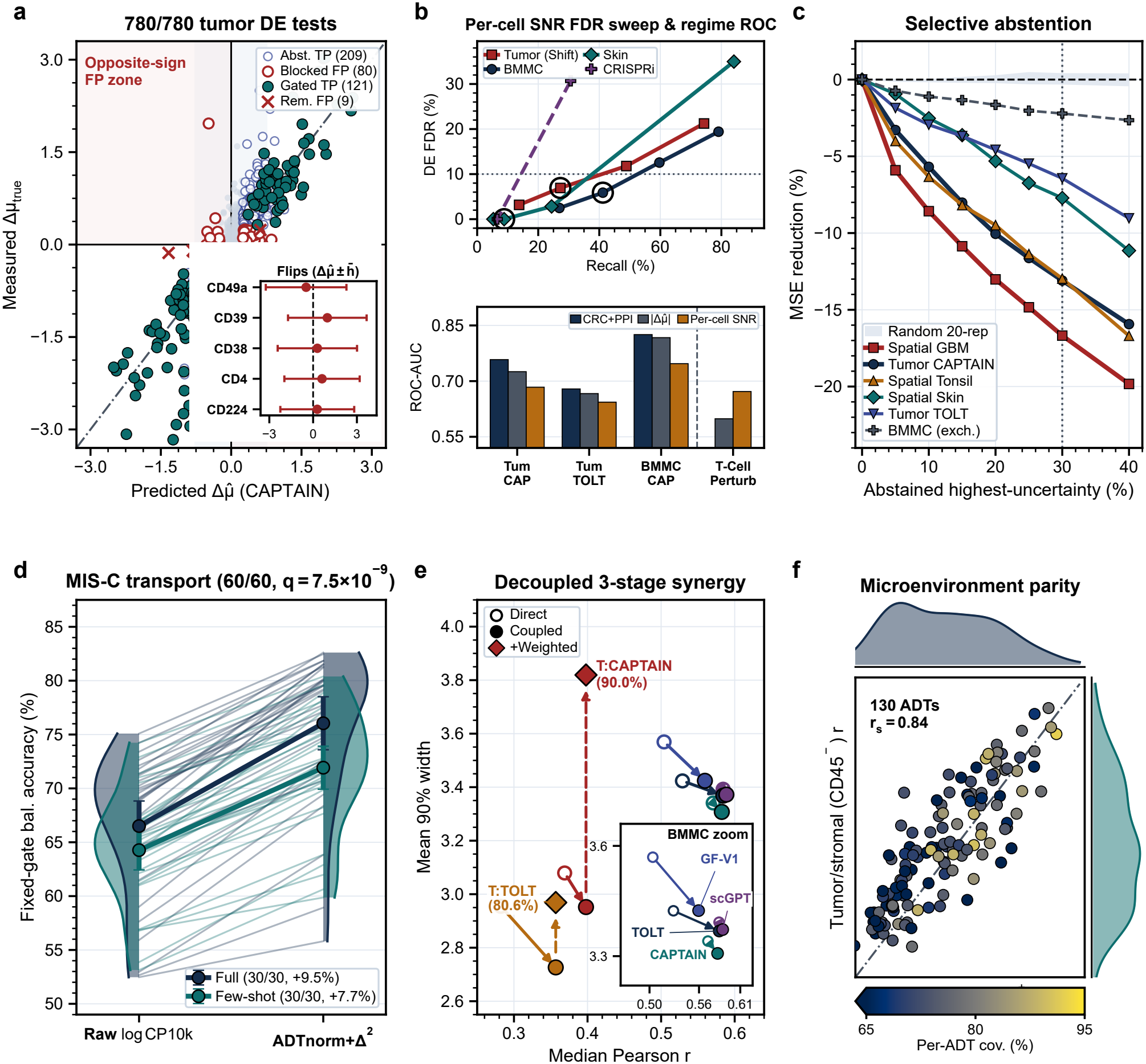
Downstream false-discovery prevention, Cluster-CRC with Shift-PPI, selective abstention, clinical transport, decoupled synergy, and tumor microenvironment parity. **a**, Complete 780/780 solid-tumor DE landscape on CAPTAIN-Base (GSE295704 T1*→*P1; showing all 121 gated TPs, 209 abstained low-SNR TPs, 80 blocked FPs, and 9 remaining FPs), with lower-right inset showing 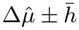 spanning zero for all five clinical sign-flip cases (CD49a, CD39, CD38, CD4, CD224). **b**, Top: per-cell conformal SNR FDR–recall trajectories across four modalities (solid tumor, bone marrow, spatial skin, and primary T-cell CRISPRi; rings mark SNR = 0.40). Bottom: regime-separated candidate DE ROC-AUC contrasting Cluster-CRC + Shift-PPI (navy) against raw 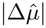 (slate) and per-cell SNR (ochre) on heterogeneous multi-lineage tissues (left of dashed divider), and per-cell SNR (ochre) against 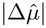 (slate) on isogenic primary T-cell Perturb-DE (right of divider; Supplementary Table S11). **c**, Selective abstention curves showing monotonic MSE reduction versus the empirical 20-replicate random-abstention envelope (*−*0.44% to +0.49%). **d**, Zero-refit pediatric MIS-C fixed-gate clinical transport across six foundation models using existing ADTnorm landmark alignment ahead of Δ^2^ calibration (60/60 paired transfers improved, *q* = 7.5 *×* 10^*−*9^; mechanism and clone validation in Supplementary Fig. S6). **e**, Three-stage decoupled ablation showing direct conformal, coupled Δ-Conformal (solid arrows; zoomed BMMC inset), and strict 5-fold OOF shift-weighted oncology restoration (dashed arrows: CAPTAIN 90.0%, TOLT 80.6%). **f**, Per-antibody microenvironment parity across all 130 solid-tumor antibodies comparing CD45^+^ immune against CD45^*−*^ tumor/stromal Pearson *r* (*r*_*s*_ = 0.84; colorbar encodes per-antibody 90% coverage).

Matched-budget benchmarking against raw effect-size thresholding 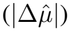 exposes a sharp distinction between isogenic perturbation contrasts and heterogeneous multi-lineage tissues (Fig. 6b; Table 4; Supplementary Table S11). In isogenic primary T-cell Perturb-DE (18,200 pairs across five backbones under the canonical 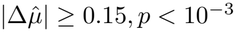 threshold against measured |Δ*µ*| *≥* 0.15, *q <* 0.01), baseline lineage variance is absent. Per-cell conformal SNR therefore isolates perturbation error directly, lifting candidate ROC-AUC by +0.073 to +0.101 over raw 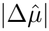 across all five paradigms (0.666–0.690 versus 0.565–0.606) and halving 35%-budget FDR from 20.0%–22.0% to 8.1%–10.5%. Under the strict gate (SNR *≥* 0.25), empirical FDR drops to 0.0% across 15–17 verified calls (18 for TOLT under four-decimal rounding at the *KLF2*–CD62L 0.2499*×* boundary), compared with 5.6%– 6.7% for matched 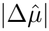 (Supplementary Fig. S5d; relaxed |Δ| *≥* 0.10, *q <* 0.05 check in Supplementary Table S11). In heterogeneous multi-lineage tissues (solid tumor and bone marrow), however, per-cell conformal width conflates natural lineage expression variance with cluster-mean bias, causing per-cell SNR to trail raw 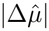 on bone marrow (0.747 versus 0.817 ROC-AUC) and solid-tumor TOLT (0.643 versus 0.666). Replacing per-cell width with antibody-specific cross-fitted cluster-contrast bias *B*_*p*_ (from zero-label covariate-tilted reference splits) plus localized *k*-nearest-neighbor prediction-powered debiasing [38] 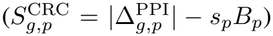 and empirical reference-calibrated risk control [39] resolves this confounding. Across all four shifted tumor and bone marrow backbone pairs, Cluster-CRC with Shift-PPI surpasses per-cell SNR by +0.036 to +0.078 ROC-AUC and matches or exceeds raw 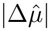on every pair. Specifically, CAPTAIN tumor reaches 0.758 (versus 0.725 and 0.684), TOLT tumor 0.679 (0.666 and 0.643), CAPTAIN BMMC 0.825 (0.817 and 0.747), and scGPT BMMC ties raw 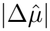 at 0.801 (ahead of 0.728 for per-cell SNR). Because false discovery proportion is non-monotone and single-donor reference splits cannot observe cross-donor conditional shift *P* (*Y* | *X*), the single-donor automatic cutoff (*α*_FDR_ = 0.05) reduces target FDR modestly to 16.4%–19.5% (matching or beating 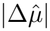 at 16.6%–19.5% across all four pairs). Under a tighter 35% discovery budget, however, Cluster-CRC with Shift-PPI cuts FDR to 2.5%–3.8% in bone marrow and 6.3%–7.9% in solid tumors, compared with 4.8%–5.0% and 7.0%–11.9% for per-cell SNR (Table 4; Supplementary Table S11).

Operational gating extends identical error protection to clinical sign-flip prevention, sparse spatial pathology, and cell-level abstention (Fig. 6a,c; Table 4). Under tight shift-weighted gating in solid tumors, empirical FDR drops from 21.2% to 6.9% while blocking all five clinically hazardous opposite-sign checkpoint errors (CD49a, CD39, CD38, CD4, and CD224; Fig. 6a). On Spatial-CITE-seq—where sparse 25-*µ*m capture shot noise rather than multi-lineage biological variance dominates pixel error—per-cell conformal SNR gating lowers human skin marker FDR from 35.0% to 0.0% across 25 verified epidermal markers while abstaining automatically (0*/*0 calls) on noisy single-pixel tonsil and glioblastoma contrasts. Likewise, selective abstention on the 30% widest-interval cells monotonically lowers squared error across solid tumors and spatial organs, whereas random abstention yields no benefit (Fig. 6c).

Clinical pediatric immunology illustrates how the *P* (*X*)-versus-*P* (*Y* | *X*) boundary operates in translational cohorts. Across 18 pediatric MIS-C samples totaling 162,777 PBMCs [2], acute systemic inflammation drives strong non-specific Fc-receptor antibody binding, elevating IgGFc–CD64 correlation to 0.67–0.70 versus 0.28–0.37 in healthy adults [48] (Supplementary Fig. S6a). Recognizing this anomaly as a *P* (*Y* | *X*) staining-scale shift directs a targeted pre-calibration protocol. Excising the non-specific IgGFc control channel (`0375_anti_human_IgGFc`) and applying existing unsupervised bimodal ADTnorm landmark alignment [49] ahead of Δ^2^ calibration rescues zero-refit fixed-gate cell classification across all 60 paired cross-donor transfers spanning six foundation models (*q* = 7.5 *×* 10^*−*9^; Fig. 6d; Supplementary Fig. S6b,c). This diagnostic pipeline preserves scale-invariant error neutrality (*q* = 0.26) and resolves CD38 and PD-1 co-activation in superantigen-expanded *TRBV11-2*-positive T-cell clones despite more than 72% *PDCD1* transcript dropout [3] (Supplementary Fig. S6d).

Finally, decoupled layer ablations across bone marrow and solid tumors confirm that inner simplex calibration and outer conformal risk control act synergistically without full-scale negative transfer (Fig. 6e; scarce-anchor variance details in Methods). Inner calibration elevates accuracy and reduces squared error standalone, outer conformal maintains valid intervals on direct probes, and coupling both narrows uncertainty intervals on every full-scale cohort–backbone pair. Activating zero-label shift reweighting restores oncology coverage while keeping per-antibody accuracy tightly aligned across CD45-positive immune and CD45-negative tumor and stromal compartments (*r*_*s*_ = 0.84; Fig. 6f), confirming reliable surface-proteome reconstruction across the full cellular composition of human tumors.

## 3. Discussion

Earlier single-cell benchmarks documented a recurring paradox: frozen transcriptomic foundation models trailed cohort-fitted regressions [19, 24–26, 50], whereas pretrained multimodal translators suffered severe cross-tissue scale collapse [32–34]. Across nine foundation architectures and eight human multi-omic cohorts, Simplex–Conformal calibration resolves both failures by showing that pretrained priors and target-local predictors occupy complementary corners of an antibody-specific bias–variance simplex. Per-antibody convex gating tracks the minimax lower risk envelope without neural fine-tuning while clarifying practical backbone choice across biological settings. Pan-tissue pretrained encoders such as CAPTAIN-Base and UCE-33L lead large cross-tumor transfers [41, 42]. Diagnostic ablations with lightweight tri-omic TOLT and TOLT-ESM probes [51] further clarify when native heteroscedastic heads, paired ATAC-seq, and sequence embeddings add complementary value [31].

Collectively, the sparse-mRNA and genetic-perturbation evaluations define two fundamental biological boundaries for virtual-cell modeling [17, 18, 52]. First, under observational transcriptomic sparsity, unlabeled cellular-state manifolds, mesoscale tissue neighborhoods, and paired *cis*-chromatin accessibility recover nearly all cognate membrane signal whenever co-regulation links a receptor to transcriptional or epigenomic state [12, 13]. Protein-sequence embeddings from ESM-2 [43] recover only a modest floor strictly on cognate-absent epitopes and fail zero-shot across solid tissues, refuting the assumption that sequence language models bypass local paired anchors. Second, under causal perturbation, simple local SVD-Ridge matches million-cell transformers across both Perturb-CITE-seq screens, showing that two distinct biological mechanisms impose a ceiling impervious to transcriptomic scaling. These encompass transcriptomically silent post-translational stabilization or coding-exon ablation (*CMTM6* [45, 46], *PDCD1LG2, CD86*, and *IL2RA*) alongside global-versus-target Mediator-complex circuit inversion (*MED12* and *MED11* [16, 47]), where independent bulk RNA-seq confirms cognate transcript upregulation even as bidirectional state inversion flips unperturbed predictors backwards. Conditioning on the whole co-regulated transcriptome allows calibrated residuals to suppress upstream transcriptional cascades that confound single-gene cognate comparisons, converting this predictive ceiling into a 3.3– 5.1*×* sharper blind discovery lens on myeloid checkpoints and a leave-one-model-out-verified blind detector across 3,640 primary T-cell perturbations.

For translational immunology and oncology analyses, these results argue that uncertainty quantification should transition from passive error bars to active risk-controlling guardrails. Extending conformal single-cell uncertainty from exchangeable spatial RNA imputation [35] to shifted proteomics yields a quantitative shift decomposition [36, 53]. Pure compositional shifts *P*_tgt_(*X*) *≠ P*_src_(*X*) are repaired without target labels via ESS-guarded likelihood-ratio reweighting. Whenever persistent conditional staining shifts *P*_tgt_(*Y* | *X*) *≠ P*_src_(*Y* | *X*) remain—as in cross-site marrow drift or pediatric MIS-C Fc-binding artifacts [2, 48]—unlabeled diagnostics flag the shortfall immediately. Minimal target anchors (*n*_tgt_ = 10), sequential online ACI [37], or bimodal landmark alignment [49] then restore nominal validity without model refitting. Equally important, separating isogenic perturbation contrasts from heterogeneous tissues explains why variance-inflated Welch tests and per-cell SNR underperform in multi-lineage cohorts. Replacing per-cell width with cluster-level cross-fitted bias calibration, localized Shift-PPI debiasing [38], and reference-calibrated thresholding [39] improves candidate discrimination over raw effect-size thresholding and per-cell SNR across shifted tissues, while single-donor calibration honestly requires tighter call budgets or multi-donor reference libraries whenever unmeasured inter-patient conditional drift is present.

These scaling and shift laws also translate directly into practical experimental-design guidelines for budgeting paired antibody staining in new single-cell and spatial studies. When only abundant cognate-present immune markers are needed on an unstained transcriptomic atlas, zero-label manifold denoising (*n*_ref_ = 0) recovers most of the cognate signal at zero reagent cost, whereas non-cognate, spliced, or solid-tissue spatial panels still require paired local anchors. Budgeting as few as *n*_ref_ = 25–50 paired reference cells suffices to eliminate catastrophic zero-shot scale distortion on pretrained translators (39-fold MSE reduction on external bone marrow), while *n*_ref_ = 250–500 paired cells reaches near-asymptotic cross-donor and solid-tumor accuracy without neural retraining. Upon deployment to a new clinical site, biopsy type, or stimulation condition, practitioners should first inspect the unlabeled OOF domain AUROC and effective sample size (ESS *≥* 75). When compositional shift dominates, zero-label likelihood-ratio weighting restores nominal coverage immediately; when staining-scale or conditional *P* (*Y* | *X*) drift is suspected, reserving *n*_tgt_ = 10–25 paired target anchor cells or enabling sequential online ACI closes coverage reliably without refitting the backbone.

Three open challenges define the next phase of methodological development. Lifting sequence-only zero-shot accuracy beyond modest floors on unseen receptor families will require proteome-scale CITE-seq training atlases spanning thousands of distinct antibody clones [43]. Extending localized Shift-PPI debiasing and empirical cluster-level risk control to settings with unobserved multi-site technical confounders will benefit from hierarchical multi-donor reference libraries that expose cross-donor conditional shift during threshold calibration. Finally, predicting post-translational and circuit-rewiring knockouts without paired protein assays will require embedding physical protein-interaction networks, chromatin state, and membrane-turnover kinetics directly into virtual-cell models [8, 9, 17]. Taken together, coupling minimax cross-paradigm calibration with shift-decomposed conformal risk control turns surface-proteome imputation from an unverified point estimate into a falsifiable statistical measurement for single-cell and functional genomics.

## 4. Methods

### 4.1. Mathematical Formulation and Theoretical Guarantees of Simplex–Conformal Calibration

Let 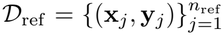 denote a paired reference sample from a target single-cell or spatial cohort, with normalized transcript profiles **x**_*j*_ *∈* ℝ^*G*^, normalized surface antibody profiles **y**_*j*_ *∈* ℝ ^*P*^, and optional paired chromatin accessibility **a**_*j*_ in trimodal assays. Let 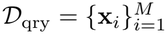 denote unlabeled query cells. Given any frozen foundation backbone supplying cell embeddings 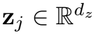 (standardized solely on *D*_ref_) and leak-free truncated SVD coordinates **u**_*j*_ *∈* ℝ^*r*^ fitted solely on *D*_ref_, the inner calibration layer builds *K* structurally complementary base predictors per antibody *p* via *V*-fold cross-fitting over a discrete ridge-penalty grid Γ. These pathways comprise: (i) a target-local ridge predictor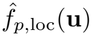; (ii) a frozen foundation-embedding ridge probe 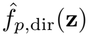; (iii) a cross-fitted orthogonal residual predictor 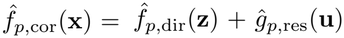 fitted to out-of-fold residuals 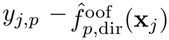 [54]; and (iv) when the backbone supplies a native protein decoder, a frozen zero-shot prior 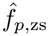 (affinely aligned on **Y**_ref_ when pretraining targets are standardized, yielding *K* = 4 over Δ^3^, or *K* = 3 over Δ^2^ otherwise).

Stacking OOF predictions into 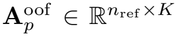, the inner solver computes antibody-specific weights over the (*K −* 1)-dimensional probability simplex : 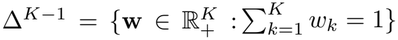 with vanishing damping 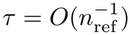 :

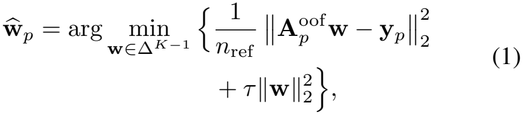

producing cross-fitted predictions 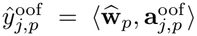 and query predictions 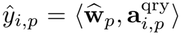. Grounded in minimax convex aggregation theory [55–57], equation (1) satisfies an ambient-dimension-free oracle risk inequality (Supplementary Note 1):

#### Theorem 1

(Non-Asymptotic Oracle Risk Envelope over Δ^*K−*1^). *Suppose* |*y*_*p*_| ≤ *B and* 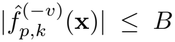 *almost surely for all k* ∈ {1, …, *K*} *and folds v* ∈ {1, …, *V*} *under a shared V-fold partition, treating the reference-fitted SVD basis* **U** *and embedding scaling as fixed design transforms and setting* 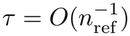. *Conditioned on the V cross-fitted base predictors (with ridge penalties tuned via nested inner cross-validation strictly inside each outer training fold over* Γ), *let* 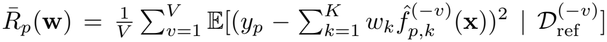 *denote the fold-averaged population squared risk. Then with probability at least* 1 *− δ*,

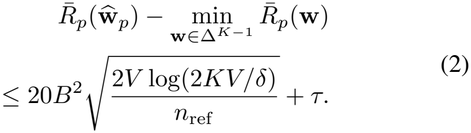

*Whenever the pathway Gram matrix* 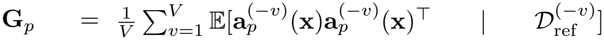 *satisfies λ*_min_(**G**_*p*_) *≥ µ >* 0, *strong convexity of* 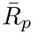 *on* Δ^*K−*1^ *sharpens the expected excess risk across the V-fold partition to the dimensionally exact fast rate*

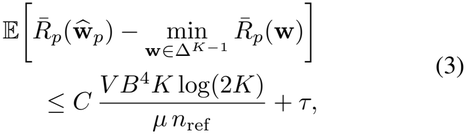

*for a universal constant C >* 0 *independent of gene count G and embedding dimension d*_*z*_ *(with K ∈ {*3, 4*}), transferring to full-reference risk under standard leave-one-fold-out ridge stability (Supplementary Note 1)*.

The outer Split-Conformal layer converts OOF residuals into locally normalized nonconformity scores 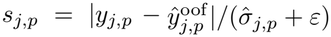. It uses native heteroscedastic standard deviations 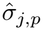 for TOLT and TOLT-ESM, or a cross-fitted log-residual ridge scale for backbones without an uncertainty head, producing locally adaptive intervals 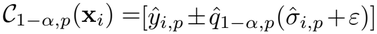 [58–61] (Supplementary Note 2). Under covariate shift (*P*_tgt_(**x**) *≠ P*_src_(**x**)), Tibshirani likelihood-ratio weights *ŵ*(**z**) = clip(*ê*(**z**)*/*(1 *− ê*(**z**)), *c*^*−*1^, *c*) estimated via five-fold cross-fitting from unlabeled source and query representations reweight empirical calibration mass as 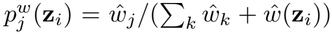 with point mass 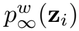 at +*∞*. Exact query-specific weighted quantiles 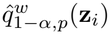 are governed by an unlabeled effective-sample-size floor 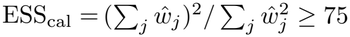 [36, 53], decomposing total miscoverage into covariate-repaired lift 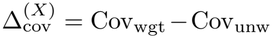 and residual conditional drift 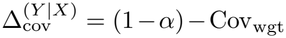. Whenever 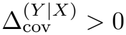, quantile-only few-shot target recalibration (*n*_tgt_ *∈ {*10, 25, 50, 100*}*) or Gibbs–Candès Online Adaptive Conformal Inference (ACI; *α*_*t*+1_ = clip(*α*_*t*_ + *γ*(*α −* err_*t*_)), *γ* = 0.01) [37] closes the remaining coverage gap without model refitting. For downstream differential-protein testing, Cluster-CRC with localized Shift-PPI debiasing [38, 39] replaces per-cell width in heterogeneous tissues with cross-fitted antibody cluster-contrast bias *B*_*p*_ (scaled by shift-width inflation *s*_*p*_ *≥* 1 under shift) and matched localized *k*-NN residual rectification 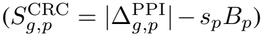, selecting an empirical reference-calibrated cutoff 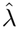 on covariate-tilted reference contrasts alongside Benjamini–Hochberg FDR control [62, 63] (Supplementary Note 4). In perturbation screens calibrated solely on unperturbed NT controls, the per-pair nonconformity ratio 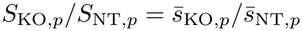 detects departure from observational *P*_NT_(*Y*_*p*_ | *X*) blind to perturbation identity [64].

### 4.2. Validation Atlas, Antibody Quality Control, and Zero-Leakage Protocol

The lightweight Perceiver-style [51] tri-omic reference transformer TOLT contains 31.0M parameters. Modality-specific local encoders (*d*_local_ = 256) compress RNA, ATAC, and ADT inputs into 48, 64, and 24 latent tokens respectively (136 modality tokens), prepended with one [CLS] token to form 137 fusion tokens processed by six transformer layers (*d*_fusion_ = 384, 8 attention heads) and heteroscedastic decoders. Frozen TOLT weights were pretrained once on 325,275 human immune cells spanning four public atlases with zero donor or cell overlap against all downstream cohorts. These comprise 137,659 NeurIPS 2021 BMMCs across seven donors and three sites (GSE194122 [40]), strictly excluding unseen holdout donors s2d4 (*n* = 5,584) and s4d9 (*n* = 7,365; combined *n* = 12,949, 134 ADTs) prior to vocabulary and scaler fitting. Pretraining also incorporates 161,764 adult PBMCs from the Seurat v4 vaccine atlas (GSE164378 [11]), 13,763 stimulated trimodal PBMCs from DOGMA-seq (GSE166188 [65]), and 12,089 healthy PBMCs from 10x Genomics PBMC10k/5k CITE-seq via scVI-tools [66]. Downstream evaluations span eight public human cohorts totaling 12 biological contexts, 428,091 quality-controlled cells and spatial pixels, and 320,049 directly evaluated cells and pixels after balanced stratification of GSE278572 (Table 1).

Hematologic and genetic perturbation cohorts comprise five independent atlases. Unseen-donor bone marrow CITE-seq (GSE194122 [40], 12,949 cells, s2d4 *↔* s4d9, 134 ADTs) is grouped into the top-8 abundant curated hematologic lineages plus a consolidated Other group (9 groups). External bone marrow CITE-seq (GSE128639 [10], 30,672 cells, Donor A *→* Donor B, 25 ADTs) tests external-cohort cross-donor transfer. Trimodal PBMC TEA-seq (GSE158013 [12], 37,745 cells across five wells and two donors X066 W3–W6 and X061 W1, 30,000 consensus ATAC peaks, 45 clean ADTs) tests *cis*-chromatin buffering. Myeloid ECCITE-seq CRISPR-Cas9 checkpoint screening (GSE153056 [14, 15], 20,729 IFN-*γ*-stimulated THP-1 cells spanning 2,386 NT controls and 25 knockouts across PD-L1, CD86, PD-L2, and CD366/TIM-3) calibrates on 70% NT controls (*n* = 1,670) and evaluates zero-transfer on 716 held-out NT controls and all 25 KOs (96 pairs with *n ≥* 100). Primary human CD4^+^ T-cell Perturb-CITE-seq CRISPRi screening (GSE278572 [16], 140,042 QC single-guide T cells) retains 130 pure biological surface proteins after excising four sample-condition hashtag channels (`Resting_Teff, Resting_Treg, Stimulated_Teff, and Stimulated_Treg`) before library closure. A balanced 32,000-cell stratified evaluation cohort pairs 4,000 NT controls (2,800 calibration / 1,200 held-out) with 1,000 cells per knockout across all 28 CRISPRi perturbations having *≥* 1,000 cells (3,640 KO–ADT pairs), while hashtag calls split the 4,000 NT cells into 1,936 Resting NT and 2,064 Stimulated NT cells for primary-cell state-shift benchmarking.

Spatial, oncology, and clinical immunophenotyping cohorts comprise three additional atlases. Five-tissue human Spatial-CITE-seq (GSE213264 [13], 10,887 pixels across tonsil [*n* = 2,492], spleen [*n* = 2,494], thymus [*n* = 2,500], skin [*n* = 1,691], and glioblastoma [*n* = 1,710]) profiles 274 clean ADTs in lymphoid and skin sections and 224 in GBM under median-*x* left-to-right spatial-half holdout. Solid-tumor microenvironment CITE-seq (GSE295704 [41, 42], 12,290 QC cells with *≥* 200 genes and *≥* 50 ADT UMIs) spans primary HNSCC `IPIHNSC126_T1` (*n* = 2,378) and pan-tumor CD45-enriched `IPIPOOL004_P1` (*n* = 9,912) across 130 clean TotalSeq-C ADTs after excising seven isotype controls. Pediatric MIS-C clinical CITE-seq and TCR-seq (GSE166489 [2, 3], 162,777 PBMCs across 18 samples including five paired CITE-seq donors `A.HD1`, `A.HD2`, `A.HD3`, `P1.1`, and `P2.1`) curates the 189 raw Antibody Capture channels by excising the single non-specific Fc-binding control channel (`0375_anti_human_IgGFc`) prior to library closure (leaving 188 clean human targets) and resolving an upstream GEO label transposition mapping `feature_id=TCRVd2` to clone `0582_anti_human_TCRVg9 (TCRVg9_0582)` and `TCRVg9` to `0583_anti_human_TCR_Vg (TCRVg_0583)` [48].

Across all multi-panel CITE-seq, Perturb-CITE-seq (GSE278572), and Spatial-CITE-seq cohorts, raw ADT counts were normalized via log(1 + 10^4^ *· c*_*i,p*_*/∑*_*q*_ *c*_*i,q*_) after removing non-biological channels prior to library-size closure (isotype controls in GSE295704 and GSE213264, the single IgGFc control channel in GSE166489 [48], and condition hashtags in GSE278572). On GSE166489, per-cell Seurat centered log-ratio (CLR) normalization 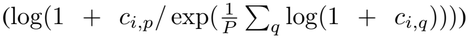 was used specifically for the inflammatory IgGFc–CD64 Fc-binding diagnostic and the single-cell *TRBV11-2*^+^ versus *TRBV11-2*^*−*^ clone co-activation panel (Supplementary Fig. S6a,d), whereas cross-donor fixed-gate clinical transport (Fig. 6d; Supplementary Fig. S6b,c) used log(1 + CP10k) and variance-preserving ADTnorm landmark alignment. Non-specific unmapped and IgG.Fc channels were additionally excluded from top biological spatial-receptor rankings in GSE213264. For the 4-antibody GSE153056 screen, per-cell CLR normalization prevented compositional closure bias when a targeted checkpoint comprised a large share of the four-channel sum [15].

### 4.3. Simplex–Conformal Solver and Shift-Weighted Calibration Implementation

Given reference RNA matrix **X**_ref_ (log-normalized top 2,000 highly variable genes) and frozen foundation embeddings 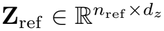, the inner solver standardizes **Z** solely on the reference split and computes leak-free truncated SVD coordinates 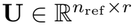 followed by reference-only standardization. Multi-budget master and nested conformal benchmarks cap *r* = max(2, min(64, max(8, ⌊*n*_ref_ */*3⌋), *n*_ref_ *−* 2, *G −* 1)), whereas full-cohort and scTranslator-2M runs use the solver default *r* = max(2, min(64, *n*_ref_ *−* 2, *G −* 1)). In the unified `AnnData`-native software package (src/tolt_v5), all three linear base pathways (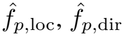, and 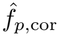) default to an exact Theorem 1 shared outer *V*-fold partition (*V* = min(3, max(2, ⌊*n*_ref_ */*15⌋))) with nested inner-CV selection of ridge penalties *γ ∈* Γ = *{*0.1, 1, 10, 100, 500, 2000*}* strictly inside each outer training fold (verified within |Δ*r*| *≤* 0.0037 of independent-fold multi-budget benchmark permutations at full scale; Supplementary Table S4). Each global penalty maximizes OOF median Pearson *r* with a 10^*−*4^ *·* MSE tiebreaker before refitting on all *n*_ref_ anchors. For CAPTAIN-Base in the nine-FM master benchmark (Table 2; Supplementary Table S1), reference-only affine alignment maps standardized zero-shot `BLIP_Pretrain` decoder outputs onto target scale before entering Δ^3^; full-cohort shift, DE, and Theorem 1 parity modules operate directly on CAPTAIN’s frozen 512-d RNA embeddings via Δ^2^ (disclosed in Tables 4, S4, S7, S8, and S11). To decompose raw scale alignment from simplex calibration on scTranslator-2M, a separate reference-only per-protein ordinary least-squares affine baseline 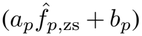 was evaluated on identical donor splits (Supplementary Table S2). Master cross-cohort benchmarks average few-shot budgets (*n*_ref_ *∈ {*25, 50, 100, 250, 500*}*) over three random seeds (42, 43, 44) plus the full reference cohort (42 calibrated runs across seven tasks for eight backbones); scTranslator-2M is evaluated identically across five budgets (*n*_ref_ *∈ {*25, 50, 100, 250*}*, full) at seed 42 (35 calibrated runs). Per-antibody simplex weights **ŵ**_*p*_ *∈* Δ^*K−*1^ minimize 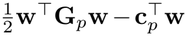 where and 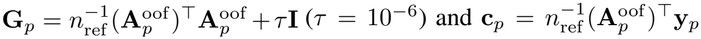 via sequential least-squares quadratic programming (SLSQP; tolerance 10^*−*10^, maximum 150 iterations) with simplex projection.

In the outer Split-Conformal layer, locally adaptive nonconformity scores 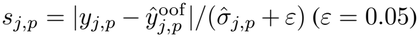 use native heteroscedastic standard deviations 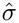for TOLT and TOLT-ESM. For backbones without an uncertainty head (*n*_ref_ *≥* 30), a 3-fold cross-fitted Cholesky ridge predictor (seed *s* + 777) is fitted to 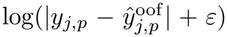 over *γ ∈ {*10, 100, 500*}* and exponentiated after clipping to [*−*4, 4]. The finite-sample quantile 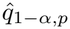 is evaluated at the exact sorted order statistic *k* = min(*n*_ref_, ⌈(1*−α*)(*n*_ref_ +1)⌉) (zero-based index *k−*1 via `np.partition`, eliminating off-by-one finite-sample inflation at small *n*). Nested Split-Conformal splits *D*_ref_ randomly into 70% fitting anchors and 30% untouched calibration anchors across five seeds (three seeds at full scale; Supplementary Note 2). Under covariate shift on GSE295704 solid tumors and reverse cross-site GSE194122 (s4d9*→*s2d4), concatenated unlabeled backbone embeddings and RNA PCA-64 coordinates are reduced via 32-component SVD and standardized. Strict five-fold stratified cross-fitting estimates out-of-fold domain probabilities 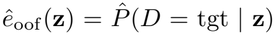 via class-balanced *L*_2_-regularized logistic regression across (*C, c*) *∈ {*(0.05, 15), (0.20, 25), (0.50, 50)*}*; probabilities are clipped to [10^*−*4^, 1*−*10^*−*4^] and density ratios 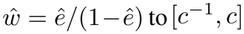. Operating hyperparameters are chosen strictly from unlabeled covariates as the sharpest grid setting maintaining ESS_cal_ *≥* 75, yielding 0.0% infinite-interval mass across all selected configurations under exact Tibshirani +*∞* point-mass handling (Supplementary Table S7). On GSE278572 primary T-cell activation shifts, fixed regularization (*C* = 0.10, *c* = 25) was fitted on standardized backbone embeddings with cross-fitted residual-magnitude scaling (floored at 0.05) and finite upper-quantile bounding against the unweighted OOF-Conformal baseline.

### 4.4. Protein-Sequence Cross-Attention and Zero-Label Manifold Denoising

All 698 non-control antibodies were mapped to canonical HGNC gene symbols and aligned locally against reviewed human Swiss-Prot sequences plus *PTPRC* splice isoforms (`P08575-1/4/5/8`). Sequences were embedded with frozen ESM-2 (`esm2_t33_650M_UR50D`) [43] via *L*_2_-normalized residue mean-pooling (concatenating 510-aa N- and C-terminal windows for proteins *>* 1,020 residues). Paralog-disjoint 5-fold Leave-Antibodies-Out cross-validation partitioned all antibodies via union-find combining curated paralog stems and pairwise amino-acid 4-mer Jaccard similarity *≥* 0.12 (*≈* 30% sequence identity). Across the 134 GSE194122 antibodies, 117 carried cognate transcripts in the transcriptome matrix while 17 comprised cognate-absent, T-cell receptor variable, and glycan epitopes (`CD274, CD279, Podoplanin, CD146, CD57, CD169, CD62P, CD41, CD49b, CD158, CD158b, CD158e1, TCRVa7.2, TCRVd2, LOX-1, CD142`, and CD224). Post-hoc metadata auditing identified one alias mismatch, where LOX-1 mapped to lysyl oxidase (`LOX/P28300`) in place of lectin-like oxidized LDL receptor (`OLR1/P78380`). Direct verification confirmed that OLR1 is likewise absent from the GSE194122 transcriptome, and excluding `LOX-1` yields a sequence-only median of *r* = 0.0515 across the remaining 16 cognate-absent epitopes (versus 0.0454 across all 17).

TOLT-ESM attaches two pre-norm cross-attention blocks (8 heads, *d* = 384) and rank-16 LoRA [67] on the top two fusion layers (4.29M trainable parameters out of 35.28M total). Cell-independent antibody query tokens 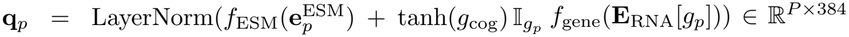 (with frozen 256-d RNA feature embeddings projected to 384-d and learnable scalar gate *g*_cog_) cross-attend over the 137 tri-omic cell tokens. A post-cross-attention readout MLP operating on 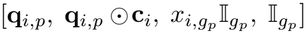 (where **c**_*i*_ *∈* R^384^ is the global cell embedding and 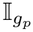 is omitted in sequence-only mode) outputs protein mean and clamped log-variance ([*−*6, 4]). Training optimizes composite Huber, Gaussian negative log-likelihood, and per-protein/per-cell Pearson correlation losses on GSE194122 pretraining batches (48,000 cells excluding `s2d4` and `s4d9`). At *n*_ref_ = 0, zero-label manifold cognate denoising projects sparse cognate mRNA 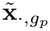 onto any standardized unlabeled cell manifold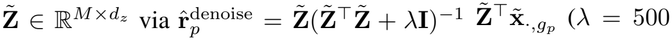, verified across [50, 2000]). Structural routing directs 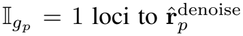 and 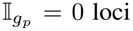 to ESM-2 sequence cross-attention.

### 4.5. External Foundation Backbones, Downstream Analyses, and Statistical Testing

External foundation models were run from official checkpoints using default inference settings. Evaluated models comprise UCE-33L [20] (`33l_8ep_1024t_1280.torch`, 1,024-token chromosomal cell sentences), `CAPTAIN-Base` [32] (`CAPTAIN_Base.pt`, 12-layer 512-d RNA encoder and 6-layer `BLIP_Pretrain` decoder over 387 proteins), and scTranslator-2M [33] (`scTranslator_2M.pt`, 117.4M-parameter Performer pretrained on 2M cells; 128-d representations and zero-shot `MLPTranslator outputs`). Additional architectures include Geneformer-V2-104M [23] (768-d, 2,048-token GRCh38 rank encoding), Geneformer-V1-30M [22] (256-d), scGPT-33M [21] (512-d, 51-bin nonzero encoding), SPIDER [34] (128-d scANVI + scArches [68], 289 protein DNNs), and trimodal TEA-seq baselines UniVI 1.2.1 [31], MultiVI [29], and scMoMaT [30]. Continuity evaluations additionally implemented the canonical scLinear [19] specification in Python (50-component truncated SVD on log(1 + CP10k) top-2,000 HVGs with standardized-target Cholesky Ridge at *γ* = 100) alongside legacy CITE-seq comparators Seurat-Anchor [10, 11], totalVI [27], and sciPENN [28]. For pediatric MIS-C fixed-gate transport across the five paired CITE-seq donors (four inflammatory/cross-state pairs plus healthy-to-healthy adult reference pair A.HD2*→*A.HD3), a Python variance-preserving 2-component Gaussian mixture implementation of bimodal ADTnorm [49] aligned unsupervised target antibody landmark distributions onto source log(1 + CP10k) scale (clipped scaling ratio [0.5, 2.0]) before zero-refit source-gate classification. On TEA-seq, hierarchical nine-lineage PBMC surface gates were fitted via bimodal GMMs on reference ADTs, reporting direct reference-gate classification accuracy (P1 Acc) alongside training-only OOF variance-rescaled accuracy compensating linear shrinkage without target labels (P2 Acc).

For downstream differential surface-protein (DE) evaluation (Supplementary Note 4), one-versus-rest cluster contrasts with per-cluster BH-FDR correction (*q <* 0.05) were tested across six MiniBatchKMeans transcriptional compartments in GSE295704 (30-component target SVD, |Δ*µ*| *≥* 0.25), nine BMMC groups in GSE194122 (|Δ*µ*| *≥* 0.25), and four spatially regularized right-half microdomains in GSE213264 using the backbone-free local SVD-48/64 Δ^2^ instantiation (|Δ*µ*| *≥* 0.15). Naive point DE applied Welch’s *t*-test; variance-inflated DE added mean squared per-cell conformal standard error (*h*_*i,p*_*/*1.645)^2^ to per-group sample variance; per-cell conformal SNR gating required 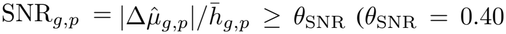 for cluster DE; 0.25 with Welch *p <* 10^*−*3^ and 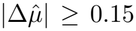 against measured |Δ*µ*| *≥* 0.15, *q <* 0.01 for canonical primary T-cell Perturb-DE). To resolve biological lineage-variance confounding in heterogeneous multi-lineage tissues, Cluster-CRC with Shift-PPI debiasing (`tolt_v5.crc_de`) computes a zero-target-label covariate-tilted 2-fold split along the unlabeled reference-versus-query discriminant axis, estimates each antibody’s 85th-percentile cluster-contrast bias envelope *B*_*p*_ (scaled by the global median shift-width inflation factor *s*_*p*_ *∈* [1, 2] on shifted query domains; *s*_*p*_ = 1 on reference), applies matched localized 30-NN residual rectification 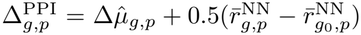 on both cross-half reference calibration folds and query clusters with sign-consistency checking, and selects an empirical reference-calibrated cut-off 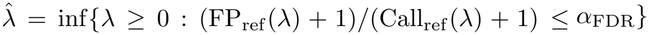 [39]. Because FDP is non-monotone in *λ* and clusters within a single reference donor are correlated and do not observe cross-donor *P* (*Y* | *X*) drift, this single-donor automatic cut serves as an empirical threshold rather than a finite-sample target-domain FDP guarantee, and is reported alongside tighter 35% discovery budgets (Supplementary Table S11). Matched-call-budget baselines ranked identical naive candidate sets purely by predicted effect size 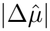 at exact budget *k* across solid tumors, bone marrow, and all 18,200 GSE278572 Perturb-DE pairs (reporting both canonical |Δ| *≥* 0.15, *p <* 10^*−*3^ and relaxed |Δ| *≥* 0.10, *q <* 0.05 regimes in Supplementary Table S11).

For non-circular CRISPR ground-truth validation on GSE153056, measured RNA and measured ADT matrices were analyzed strictly without model predictions. Transcriptome-wide DEG counts per knockout were computed across all genes expressed in *≥* 50 cells (*q*_RNA_ *<* 0.01, |Δ*µ*_RNA_| *≥* 0.15), and cognate mRNA shifts were tested for *CD86, CD274, PDCD1LG2*, and *HAVCR2*. Pure measured uncoupling pairs required |Δ*µ*_ADT_| *≥* 0.15 CLR (*q*_ADT_ *<* 0.01), non-significant cognate mRNA (*q*_RNA_ *≥* 0.05), and *<* 100 transcriptome-wide RNA DEGs (isolating *CMTM6*–PD-L1, *CD86*–CD86, and *PDCD1LG2*–PD-L2; Supplementary Note 3 and Supplementary Table S9). To test whether whole-transcriptome conformal conditioning outperforms direct single-gene RNA–ADT comparisons (`tolt_v5.perturb_screen`), three non-conformal baselines were benchmarked identically across all 96 pairs and the 22 significant-shift pairs (|Δ*µ*_ADT_| *≥* 0.15, *q*_ADT_ *<* 0.05): model-free cognate *z*-discordance (|Δ*z*_ADT_| *−* |Δ*z*_mRNA_|), single-gene cognate OLS residual ratio fitted on NT controls, and unnormalized whole-transcriptome raw residual ratio (with SVD-Ridge fitted strictly on training NT cells; Supplementary Table S10). Spatial niche reconstruction and full-panel 8-NN Moran’s *I* correlation in GSE213264 were computed exclusively on held-out right-half pixels (*x >* median(*x*)) with self-inclusive 8-NN and 16-NN averaging. Purely observed per-pixel mRNA–protein uncoupling |*z*_prot_ *− z*_rna_| was tested via 200 spatial coordinate permutations using directed 8-NN cKDTree adjacency and BH-FDR across 13 canonical tissue markers per organ. Selective abstention [69] ranked cells by per-protein mean-normalized 90% conformal width across 0% *→* 40% abstention versus 20-replicate random abstention. Decoupled layer ablations evaluated inner simplex calibration standalone, outer Split-Conformal on direct probes, coupled Δ-Conformal, and strict 5-fold OOF shift-weighted conformal across full-scale cohorts (zero full-scale negative transfer; a single scarce-anchor seed on scGPT-33M at *n*_ref_ = 50 showed a minor variance dip from 0.360 to 0.336). Scalability profiling measured wall-clock latency and peak Python heap allocation (`tracemalloc`) on 50/50 reference/query splits resampled from GSE194122 (top-1,000 HVGs, 384-d embeddings) across *N ∈* [1,000, 100,000] cells and *P ∈ {*25, 134, 274*}* antibodies. All paired comparisons used two-sided Wilcoxon signed-rank or Mann–Whitney *U* tests with within-family BH-FDR (*q*_FDR_), 2,000-replicate bootstrap 95% confidence intervals, ROC-AUC, PR-AUC, and one-sided Fisher’s exact enrichment.

## Supporting information

Source Data (48 Worksheets)

## Data Availability

All eight evaluation cohorts analyzed in this study are publicly available via the Gene Expression Omnibus (GEO): GSE194122 (NeurIPS BMMC CITE-seq [40]), GSE128639 (Stuart BMMC CITE-seq [10]), GSE158013 (PBMC TEA-seq [12]), GSE166489 (pediatric MIS-C CITE-seq and TCR-seq [2]), GSE153056 (THP-1 ECCITE-seq CRISPR-Cas9 checkpoint screen [15]), GSE278572 (primary human CD4^+^ T-cell Perturb-CITE-seq CRISPRi screen [16]), GSE213264 (five-tissue human Spatial-CITE-seq [13]), and GSE295704 (solid-tumor microenvironment CITE-seq [42]). Pretraining atlases for the TOLT reference encoder are likewise publicly available (GSE194122 training donors, GSE164378 [11], GSE166188 [65], and 10x Genomics PBMC10k/5k via scVI-tools [66]). Reviewed human protein sequences and *PTPRC* splice isoforms were obtained from UniProtKB/Swiss-Prot. Complete numerical benchmark tables, paired statistical test outputs, and source datasets underlying all main and supplementary figures are provided in the Supplementary Information, the consolidated Source Data workbook (Source_Data.xlsx), and the public code repository.

## Code Availability

The complete open-source implementation is organized as a unified, `AnnData`-native Python package (`src/tolt_v5`) with an automated pytest verification suite (`tests/test_v6_core_api.py`). It provides high-level interfaces (`calibrate_anndata`, `diagnose_shift_anndata`, `conformal_de_anndata`, and `screen_perturbation_uncoupling`) implementing the exact Theorem 1 shared-fold nested-CV Simplex–Conformal solver, five-fold OOF ESS-guarded likelihood-ratio conformal shift decomposition with few-shot and online ACI closure, Cluster-CRC with localized Shift-PPI differential-protein testing, whole-transcriptome perturbation screening with model-free cognate baselines, diagnostic TOLT/TOLT-ESM probes, and all nine foundation-model benchmark and figure-generation scripts under the MIT license via GitHub (https://github.com/moshookee-ux/DeltaConformal) and permanently archived on Zenodo [70] (DOI: 10.5281/zenodo.25112348).

## Ethics Statement

This study performs secondary computational analysis exclusively on de-identified, publicly available human single-cell and spatial multi-omic datasets deposited in the NCBI Gene Expression Omnibus (GEO) under the institutional ethics approvals and informed-consent protocols of the original studies. No new human specimens, animal experiments, or personally identifiable records were collected, and institutional review board approval was therefore not required.

## Acknowledgements

The author thanks the contributors of the public single-cell multi-omic, spatial proteomic, tumor microenvironment, and Perturb-CITE-seq atlases and open-source foundation model checkpoints (ESM-2, UCE-33L, CAPTAIN, scTranslator, Geneformer, scGPT, SPIDER, UniVI, MultiVI, scMoMaT, scLinear, and ADTnorm) that enabled comprehensive cross-paradigm evaluation. Large language model and generative illustration assistants were used solely for manuscript language editing, code documentation, and creating non-quantitative cellular and molecular schematic illustrations for Fig. 1; all scientific conceptualization, mathematical derivations, experimental execution, quantitative plots, and verification of results were independently directed and validated by the author.

## Author Contributions

X.J. conceived the study, formulated the mathematical framework, implemented all software and benchmark evaluation code, executed all cross-cohort and perturbation experiments, generated all main and supplementary figures and tables, and wrote the manuscript.

