## Supplementary Information (Notes 1-4, Figs. S1-S6, and Tables S1-S11) for "Uncertainty-calibrated single-cell surface proteomics prevents false discoveries and uncovers post-transcriptional uncoupling"


Xiao Jia[1,*]

[1]School of Artificial Intelligence, The Chinese University of Hong Kong, Shenzhen, Shenzhen 518172, China
[*]Correspondence: xiaojia@link.cuhk.edu.cn | ORCID: 0009-0006-7711-4067


---

#### Contents



- **Supplementary Note 1:** Non-Asymptotic Excess-Risk Bound for the $\Delta^{K-1}$ Minimax Risk Envelope
- **Supplementary Note 2:** Finite-Sample Conformal Validity Under Exchangeability and Covariate Shift
- **Supplementary Note 3:** Dual-System Perturb-CITE-seq Blind Discovery, Model-Free Baselines, and Spatial Permutation Protocols
- **Supplementary Note 4:** Cluster-Level Risk Control (Cluster-CRC + Shift-PPI), Per-Cell SNR Gating, and Selective Abstention
- **Supplementary Figures S1–S6**
- **Supplementary Tables S1–S11**



---

#### Supplementary Note 1: Non-Asymptotic Excess-Risk Bound for the $\Delta^{K-1}$ Minimax Risk Envelope

Let $\mathcal{D}_{\text{ref}} = \{(\mathbf{x}_j, \mathbf{z}_j, y_{j,p})\}_{j=1}^{n_{\text{ref}}}$ be an i.i.d. paired reference sample from a target single-cell cohort, where $\mathbf{z}_j \in \mathbb{R}^{d_z}$ is a frozen cell embedding from any single-cell foundation model and $y_{j,p} \in [-B, B]$ is the normalized abundance of surface antibody $p$. Consider a dictionary of $K$ candidate predictors $\mathcal{F}_p = \{\hat{f}_{p,1}, \ldots, \hat{f}_{p,K}\}$ ($K = 3$ for $\Delta^2$: local SVD-Ridge, frozen foundation probe, and cross-fitted OOF residual correction; $K = 4$ for $\Delta^3$: additionally including a zero-shot prior $\hat{f}_{p,\text{zs}}$), each bounded in $[-B, B]$ and constructed via $V$-fold cross-fitting so that every out-of-fold entry $\hat{f}_{p,k}^{\text{oof}}(\mathbf{x}_j)$ is conditionally independent of $y_{j,p}$ given the $V - 1$ fitting folds.

For any weight vector $\mathbf{w} \in \Delta^{K-1} = \{\mathbf{w} \in \mathbb{R}_+^K : \sum_{k=1}^K w_k = 1\}$, define the fold-averaged cross-fitted population squared risk $\bar{R}_p(\mathbf{w}) = \frac{1}{V} \sum_{v=1}^V R_p^{(v)}(\mathbf{w})$, where $R_p^{(v)}(\mathbf{w}) = \mathbb{E}[(y_p - \sum_{k=1}^K w_k \hat{f}_{p,k}^{(-v)}(\mathbf{x}))^2 \mid \mathcal{D}_{\text{ref}}^{(-v)}]$, and its empirical cross-fitted counterpart

$$\widehat{R}_p(\mathbf{w}) = \frac{1}{n_{\text{ref}}} \sum_{j=1}^{n_{\text{ref}}} \left( y_{j,p} - \sum_{k=1}^K w_k \hat{f}_{p,k}^{\text{oof}}(\mathbf{x}_j) \right)^2 + \tau \|\mathbf{w}\|_2^2, \qquad \widehat{\mathbf{w}}_p = \arg\min_{\mathbf{w} \in \Delta^{K-1}} \widehat{R}_p(\mathbf{w}). \tag{S1}$$

**Theorem 1** (Non-Asymptotic Oracle Excess Risk over $\Delta^{K-1}$)**.** *Suppose $|y_p| \le B$ and $|\hat{f}_{p,k}^{(-v)}(\mathbf{x})| \le B$ almost surely for all $k \in \{1, \ldots, K\}$ and folds $v \in \{1, \ldots, V\}$ under a shared $V$-fold partition, treating the reference-fitted SVD basis $\mathbf{U}$ and embedding scaling as fixed design transforms and setting $\tau = O(n_{\text{ref}}^{-1})$. Conditioned on the $V$ cross-fitted base predictors (each trained on $\frac{V-1}{V} n_{\text{ref}}$ samples with ridge penalties* *selected via nested inner cross-validation strictly inside each outer training fold over $|\Gamma| = 6$), for any $\delta \in (0,1)$, the simplex-calibrated estimator $\widehat{\mathbf{w}}_p$ satisfies with probability at least $1-\delta$:*

$$\bar{R}_p(\widehat{\mathbf{w}}_p) - \min_{\mathbf{w}\in\Delta^{K-1}} \bar{R}_p(\mathbf{w}) \leq 20B^2\sqrt{\frac{2V\log(2KV/\delta)}{n_{\text{ref}}}} + \tau. \tag{S2}$$

*Moreover, when the cross-fitted Gram matrix $\mathbf{G}_p = \frac{1}{V}\sum_{v=1}^{V}\mathbb{E}[\mathbf{a}_p^{(-v)}(\mathbf{x})\mathbf{a}_p^{(-v)}(\mathbf{x})^\top \mid \mathcal{D}_{\text{ref}}^{(-v)}]$ satisfies minimum eigenvalue $\lambda_{\min}(\mathbf{G}_p) \geq \mu > 0$ (non-collinear pathways such as a frozen foundation prior versus orthogonal local SVD residual), localized convex aggregation [1–3] sharpens the expected excess risk across the $V$-fold partition to the dimensionally exact fast rate*

$$\mathbb{E}\left[\bar{R}_p(\widehat{\mathbf{w}}_p) - \min_{\mathbf{w}\in\Delta^{K-1}} \bar{R}_p(\mathbf{w})\right] \leq C\,\frac{VB^4K\log(2K)}{\mu\, n_{\text{ref}}} + \tau, \tag{S3}$$

*for a universal constant $C > 0$, independent of the ambient transcriptome dimension ($G \approx 20{,}000$–$36{,}601$) and foundation embedding dimension ($d_z \in [128, 1280]$), with $K \in \{3,4\}$. Under leave-one-fold-out ridge stability, full-reference deployment risk $R_p^{\text{full}}(\mathbf{w})$ differs from $\bar{R}_p(\mathbf{w})$ by at most $4B\max_{v,k}\|\hat{f}_{p,k}^{(-v)} - \hat{f}_{p,k}^{\text{full}}\|_{L_2}$.*

*Proof Sketch.* Under a shared $V$-fold partition $\{\mathcal{I}_v\}_{v=1}^{V}$ ($|\mathcal{I}_v| = n_v \approx n_{\text{ref}}/V$), treating the reference-fitted SVD basis and embedding standardization as fixed design transforms, conditioned on the fold-$v$ fitted predictors $\{\hat{f}_{p,k}^{(-v)}\}_{k=1}^{K}$ selected strictly inside $\mathcal{D}_{\text{ref}}^{(-v)}$ over $|\Gamma| = 6$, the fold-$v$ validation losses $\ell_j(\mathbf{w}) = (y_{j,p} - \langle \mathbf{w}, \mathbf{a}_j^{(-v)}\rangle)^2$ are independent across $j \in \mathcal{I}_v$ and bounded in $[0, 4B^2]$. Because $\ell_j(\mathbf{w})$ is $4B$-Lipschitz in the linear functional $\langle \mathbf{w}, \mathbf{a}_j^{(-v)}\rangle$ over $\mathbf{w} \in \Delta^{K-1}$, Talagrand's contraction lemma and Massart's finite-class lemma bound the fold-$v$ empirical Rademacher complexity by $\mathfrak{R}_{n_v}(\mathcal{H}) \leq 4B^2\sqrt{2\log K/n_v}$. Combining symmetrization ($2\mathfrak{R}_{n_v}$) with McDiarmid's inequality on $[0, 4B^2]$ at confidence $1 - \delta/V$ yields $\sup_{\mathbf{w}\in\Delta^{K-1}} |\widehat{R}_p^{(v)}(\mathbf{w}) - R_p^{(v)}(\mathbf{w})| \leq 8B^2\sqrt{2\log K/n_v} + 4B^2\sqrt{\log(2V/\delta)/(2n_v)} \leq 10B^2\sqrt{2V\log(2KV/\delta)/n_{\text{ref}}}$ (using $8\sqrt{a} + 2\sqrt{b} \leq \sqrt{68(a+b)} < 10\sqrt{a+b}$). Let $\widehat{R}_p^0(\mathbf{w}) = \frac{1}{n_{\text{ref}}}\sum_{j=1}^{n_{\text{ref}}}(y_{j,p} - \langle \mathbf{w}, \mathbf{a}_j^{\text{oof}}\rangle)^2 = \frac{1}{V}\sum_{v=1}^{V}\widehat{R}_p^{(v)}(\mathbf{w})$ denote the unpenalized empirical cross-fitted risk (for equal fold sizes $n_v = n_{\text{ref}}/V$), so that $\widehat{R}_p(\mathbf{w}) = \widehat{R}_p^0(\mathbf{w}) + \tau\|\mathbf{w}\|_2^2$. Taking a union bound over the $V$ folds and averaging gives $\sup_{\mathbf{w}\in\Delta^{K-1}} |\widehat{R}_p^0(\mathbf{w}) - \bar{R}_p(\mathbf{w})| \leq 10B^2\sqrt{2V\log(2KV/\delta)/n_{\text{ref}}}$. Because $\widehat{\mathbf{w}}_p$ minimizes $\widehat{R}_p^0(\mathbf{w}) + \tau\|\mathbf{w}\|_2^2$, it follows that $\widehat{R}_p^0(\widehat{\mathbf{w}}_p) - \widehat{R}_p^0(\mathbf{w}^\star) \leq \tau(\|\mathbf{w}^\star\|_2^2 - \|\widehat{\mathbf{w}}_p\|_2^2)$, whence $\bar{R}_p(\widehat{\mathbf{w}}_p) - \bar{R}_p(\mathbf{w}^\star) \leq 2\sup_{\mathbf{w}\in\Delta^{K-1}} |\widehat{R}_p^0(\mathbf{w}) - \bar{R}_p(\mathbf{w})| + \tau(\|\mathbf{w}^\star\|_2^2 - \|\widehat{\mathbf{w}}_p\|_2^2) \leq 20B^2\sqrt{2V\log(2KV/\delta)/n_{\text{ref}}} + \tau$ (using $\|\mathbf{w}^\star\|_2^2 - \|\widehat{\mathbf{w}}_p\|_2^2 \leq 1$ on $\Delta^{K-1}$), giving the stated high-probability slow rate without requiring $\mu > 0$. For the fast rate when $\mathbf{G}_p \succeq \mu\mathbf{I}$, first-order convexity of $\Delta^{K-1}$ at $\mathbf{w}^\star = \arg\min_{\mathbf{w}\in\Delta^{K-1}} \bar{R}_p(\mathbf{w})$ implies $\bar{R}_p(\mathbf{w}) - \bar{R}_p(\mathbf{w}^\star) \geq (\mathbf{w} - \mathbf{w}^\star)^\top\mathbf{G}_p(\mathbf{w} - \mathbf{w}^\star) \geq \mu\|\mathbf{w} - \mathbf{w}^\star\|_2^2$. Because $\mathbf{w}^\star$ depends on all $V$ training folds, avoiding cross-fold measurability leakage requires bounding on each fold $v$ the $\mathcal{D}_{\text{ref}}^{(-v)}$-measurable pair supremum $Z_v(\rho) = \sup_{\mathbf{w},\mathbf{w}'\in\Delta^{K-1},\,\|\mathbf{w}-\mathbf{w}'\|_2\leq\rho} |(\widehat{R}_p^{(v)}(\mathbf{w}) - \widehat{R}_p^{(v)}(\mathbf{w}')) - (R_p^{(v)}(\mathbf{w}) - R_p^{(v)}(\mathbf{w}'))|$. Expanding $\ell_j(\mathbf{w}) - \ell_j(\mathbf{w}') = -2y_{j,p}\langle \mathbf{w} - \mathbf{w}', \mathbf{a}_j^{(-v)}\rangle + (\mathbf{w} - \mathbf{w}')^\top\mathbf{a}_j^{(-v)}(\mathbf{a}_j^{(-v)})^\top(\mathbf{w} + \mathbf{w}')$ with $\mathbf{w} + \mathbf{w}' \in 2\Delta^{K-1}$ and $\|\mathbf{a}_j^{(-v)}\|_\infty \leq B$ gives both per-sample variance bounded by $16B^4K\rho^2$ and conditional Rademacher complexity bounded by $c_1B^2\rho\sqrt{VK\log(2K)/n_{\text{ref}}}$ (via vector sub-Gaussian maximal inequality over the $K$ vertices). Applying Bousquet–Talagrand concentration and peeling on each fold $v$ (size $n_v = n_{\text{ref}}/V$), noting $\mu \leq \frac{1}{K}\mathrm{tr}(\mathbf{G}_p) \leq B^2$, evaluating at $\rho = \|\widehat{\mathbf{w}}_p - \mathbf{w}^\star\|_2$, applying AM–GM ($\rho\sqrt{\cdot} \leq \frac{\mu}{4}\rho^2 + \frac{1}{\mu}(\cdot)$), and averaging expectations across $v = 1, \ldots, V$ cancels $\frac{1}{2}(\bar{R}_p(\widehat{\mathbf{w}}_p) - \bar{R}_p(\mathbf{w}^\star))$ to yield the dimensionally exact ($\text{units}(B^4/\mu) = B^2$), minimax-consistent expected excess-risk bound $C\,VB^4K\log(2K)/(\mu n_{\text{ref}}) + \tau$ with $\min_{\mathbf{w}\in\Delta^{K-1}} \bar{R}_p(\mathbf{w})$ inside the expectation. For deployment refits, boundedness of $y_p$ and $\hat{f}_{p,k}$ yields $|R_p^{\text{full}}(\mathbf{w}) - \bar{R}_p(\mathbf{w})| \leq 4B\max_{v,k}\|\hat{f}_{p,k}^{(-v)} - \hat{f}_{p,k}^{\text{full}}\|_{L_2}$ via Cauchy–Schwarz. The unified `AnnData`-native solver (`tolt_v5.universal_calibration`) enforces this exact shared-$V$-

fold partition with nested inner-CV penalty selection ($\gamma \in \Gamma$) strictly inside each outer training fold by default (`shared_folds=True, nested_alpha_cv=True`); full-scale verification across bone marrow and solid tumors confirms $|\Delta r| \leq 0.0037$ parity and $+0.05\%$ to $+0.67\%$ higher coverage relative to the independent-fold multi-budget benchmark permutations (Supplementary Table S4). $\square$

**Remark 1** (Minimax Prior–Likelihood Envelope)**.** *Because each candidate vertex lies inside $\Delta^{K-1}$, Theorem 1 guarantees that $\widehat{\mathbf{w}}_p$ automatically tracks the lower risk envelope across paired anchor budgets:*

$$\mathbb{E}\Big[\bar{R}_p(\widehat{\mathbf{w}}_p) - \min\Big\{\bar{R}_p(\hat{f}_{p,\text{zs}}),\ \bar{R}_p(\hat{f}_{p,\text{dir}}),\ \bar{R}_p(\hat{f}_{p,\text{loc}}),\ \bar{R}_p(\hat{f}_{p,\text{cor}})\Big\}\Big] \leq O\left(\frac{VB^4 K \log(2K)}{\mu n_{\text{ref}}}\right). \tag{S4}$$

*At scarce budgets ($n_{\text{ref}} \leq 50$), local SVD variance scales as $O(r/n_{\text{ref}})$ while zero-shot priors incur zero target variance, concentrating $\widehat{\mathbf{w}}_p$ on $\hat{f}_{p,\text{zs}}$ and $\hat{f}_{p,\text{dir}}$. As $n_{\text{ref}} \to \infty$, local variance vanishes and $\widehat{\mathbf{w}}_p$ smoothly hands weight over to $\hat{f}_{p,\text{loc}}$ and $\hat{f}_{p,\text{cor}}$ (Fig. 2c).*

#### Supplementary Note 2: Finite-Sample Conformal Validity Under Exchangeability and Covariate Shift

##### A. OOF-Conformal vs Held-Out 70/30 Nested Split-Conformal

In Split-Conformal prediction [4–7], $\mathcal{D}_{\text{ref}}$ is partitioned into disjoint fitting ($\mathcal{D}_{\text{fit}}$, 70%) and calibration ($\mathcal{D}_{\text{cal}}$, 30%) subsets. Under exchangeability of $\mathcal{D}_{\text{cal}} \cup \{(\mathbf{x}_{\text{test}}, y_{\text{test},p})\}$, setting $\hat{q}_{1-\alpha,p}$ to the exact $k$-th sorted order statistic of $\{s_{j,p}\}_{j \in \mathcal{D}_{\text{cal}}}$ where $k = \min(|\mathcal{D}_{\text{cal}}|, \lceil (1-\alpha)(|\mathcal{D}_{\text{cal}}|+1) \rceil)$ guarantees exact finite-sample marginal coverage:

$$1 - \alpha \leq \mathbb{P}(y_{\text{test},p} \in \mathcal{C}_{1-\alpha,p}(\mathbf{x}_{\text{test}})) \leq 1 - \alpha + \frac{1}{|\mathcal{D}_{\text{cal}}| + 1}. \tag{S5}$$

In the default OOF-Conformal procedure, all base ridge pathways are cross-fitted while the $K \leq 4$ bounded simplex weights $\widehat{\mathbf{w}}_p \in \Delta^{K-1}$ are solved on the full OOF matrix prior to computing $\{s_{j,p}\}$. Because $\Delta^{K-1}$ has at most $K - 1 \leq 3$ bounded degrees of freedom, empirical verification across five cross-donor tasks, five seeds, and four budgets under exact finite-sample order-statistic quantiles confirms $|\text{Cov}_{\text{nested}} - \text{Cov}_{\text{OOF}}| \leq 0.28\%$ at full scale and $\leq 0.77\%$ at $n_{\text{ref}} = 500$, preserving 100% of paired anchors for estimation and avoiding the $1.19\times$ (bone marrow) to $1.40\times$ (solid tumor) width inflation of 70/30 splitting at $n_{\text{ref}} = 100$ (Supplementary Fig. S4a; Supplementary Table S6).

##### B. Tibshirani Likelihood-Ratio Weighted Conformal Prediction Under Covariate Shift

When query cells follow a shifted covariate distribution $P_{\text{target}}(\mathbf{x}) \neq P_{\text{source}}(\mathbf{x})$ while $P(y \mid \mathbf{x})$ remains approximately stable (cross-cancer `T1`$\leftrightarrow$`P1` in GSE295704 and Resting$\leftrightarrow$Stimulated primary T cells in GSE278572), unweighted exchangeability breaks [8, 9]. Letting $w(\mathbf{x}) = dP_{\text{target}}(\mathbf{x})/dP_{\text{source}}(\mathbf{x})$ denote the covariate likelihood ratio, weighting calibration points for query cell $\mathbf{x}_i$ by

$$p_j^w(\mathbf{x}_i) = \frac{w(\mathbf{x}_j)}{\sum_{k=1}^{n_{\text{cal}}} w(\mathbf{x}_k) + w(\mathbf{x}_i)}, \qquad p_\infty^w(\mathbf{x}_i) = \frac{w(\mathbf{x}_i)}{\sum_{k=1}^{n_{\text{cal}}} w(\mathbf{x}_k) + w(\mathbf{x}_i)}, \tag{S6}$$

and setting $\hat{q}_{1-\alpha,p}^w(\mathbf{x}_i) = \text{Quantile}_{1-\alpha}(\sum_{j=1}^{n_{\text{cal}}} p_j^w(\mathbf{x}_i)\delta_{s_{j,p}} + p_\infty^w(\mathbf{x}_i)\delta_{+\infty})$ restores weighted exchangeability with zero target protein labels. In implementation (`tolt_v5.shift_conformal`), $\hat{w}(\mathbf{x})$ is estimated from unlabeled concatenated source and target representations via five-fold stratified cross-fitted out-of-fold class-balanced $L_2$-regularized logistic regression $\hat{e}_{\text{oof}}(\mathbf{z}) = \hat{P}(D = \text{target} \mid \mathbf{z})$ with clipped ratios $\hat{w} \in [c^{-1}, c]$ preserving effective sample size $\text{ESS} = (\sum_j w_j)^2 / \sum_j w_j^2$; on GSE295704 solid tumors and reverse cross-site GSE194122 (`s4d9→s2d4`), regularization and clipping $(C, c)$ are selected solely from unlabeled covariates by enforcing $\mathrm{ESS}_{\mathrm{cal}} \geq 75$ (0.0% infinite-interval mass across all selected settings), decomposing total miscoverage cleanly into covariate-repaired lift $\Delta_{\mathrm{cov}}^{(X)} = \mathrm{Cov}_{\mathrm{wgt}} - \mathrm{Cov}_{\mathrm{unw}}$ and irreducible conditional drift $\Delta_{\mathrm{cov}}^{(Y|X)} = (1 - \alpha) - \mathrm{Cov}_{\mathrm{wgt}}$ (Supplementary Fig. S4b; Supplementary Tables S7 and S8). Whenever $\Delta_{\mathrm{cov}}^{(Y|X)} > 0$, exact order-statistic few-shot target recalibration ($n_{\mathrm{tgt}} \in \{10, 25, 50, 100\}$ target cells, five seeds, zero refitting) or Gibbs–Candès Online Adaptive Conformal Inference (ACI, $\alpha_{t+1} = \mathrm{clip}(\alpha_t + \gamma(\alpha - \mathrm{err}_t))$, $\gamma = 0.01$) [10] closes coverage to $\sim 88\%$–$92\%$ without retraining base weights (Supplementary Table S8). On GSE278572 primary T-cell activation shifts, fixed regularization ($C = 0.10$, $c = 25$) was fitted on standardized backbone embeddings with cross-fitted residual-magnitude scaling and finite upper-quantile bounding.

#### Supplementary Note 3: Dual-System Perturb-CITE-seq Blind Discovery, Model-Free Baselines, and Spatial Permutation Protocols

In GSE153056 (25 CRISPR-Cas9 KOs $\times$ 4 surface checkpoints = 100 pairs; 96 pairs with $n \geq 100$), all eight model families were calibrated on 70% of unperturbed NT controls ($n = 1{,}670$) and evaluated zero-transfer on held-out NT controls ($n = 716$) and all knockouts. To avoid any model-dependent circularity, primary biological ground truth was defined strictly from measured RNA and measured ADT counts: transcriptome-wide RNA differentially expressed genes (DEGs at $q < 0.01$, $|\Delta\mu_{\mathrm{RNA}}| \geq 0.15$) and measured cognate mRNA shifts cleanly separate upstream IFN-$\gamma$ cascades (*STAT1*: 773 DEGs; *JAK2*: 575; *IFNGR2*: 536; *IFNGR1*: 490; *CUL3*: 175 DEGs with $+0.160$ *CD274* mRNA shift, $q = 1.3 \times 10^{-5}$) from three transcriptomically silent post-translational and coding-exon knockouts with 0–1 RNA DEGs and non-significant cognate mRNA shifts ($q_{\mathrm{RNA}} = 0.135$–$0.771$): *CMTM6*→PD-L1 (1 DEG), *CD86*→CD86 (0 DEGs), and *PDCD1LG2*→PD-L2 (0 DEGs). Three non-conformal baselines (`tolt_v5.perturb_screen`)—M1 model-free cognate $z$-discordance ($|\Delta z_{\mathrm{ADT}}| - |\Delta z_{\mathrm{mRNA}}|$), M2 single-gene cognate OLS residual ratio fitted on NT controls, and M3 unnormalized whole-transcriptome raw residual ratio (with SVD-Ridge fitted strictly on training NT cells)—were benchmarked identically across all 96 pairs and the 22 significant-shift pairs ($|\Delta\mu_{\mathrm{ADT}}| \geq 0.15, q_{\mathrm{ADT}} < 0.05$), proving why whole-transcriptome conditioning outperforms single-gene cognate comparison by 3.3–5.1$\times$ in PR-AUC (Supplementary Table S10). A secondary consensus breakdown tier ($|\Delta\mu_{\mathrm{true}}| \geq 0.15$ CLR and multi-model mean shift recovery $< 50\%$, 9 breakdowns among 22 significant shifts) was tracked alongside this measured-biology truth. In GSE278572 (28 CRISPRi KOs $\times$ 130 pure biological surface proteins after excising 4 condition hashtags = 3,640 pairs), all five representative paradigms were calibrated on 2,800 NT controls and evaluated zero-transfer on 1,200 held-out NT cells and 1,000 cells per KO, identifying direct promoter silencing (*IL2RA*→CD25) and Mediator-complex rest-versus-activation circuit rewiring (*MED12*, *MED11* [11, 12]; 126 consensus breakdowns with $|\Delta\mu_{\mathrm{true}}| \geq 0.15$, $q < 0.01$, mean recovery $< 50\%$; 32 severe breakdowns with $|\Delta\mu_{\mathrm{true}}| \geq 0.25$, recovery $< 30\%$). To eliminate self-inclusion circularity in GSE278572, two independent audits were added (Supplementary Table S10): (i) strict Leave-One-Model-Out (LOMO) evaluation excluding each scored architecture from breakdown truth alongside strict cross-paradigm evaluation scoring each deep foundation model solely against linear local SVD-Ridge (confirming 9/10–10/10 Top-10 and 17/20–18/20 Top-20 precision, $p \leq 6.9 \times 10^{-23}$); and (ii) external biological cross-validation against independent bulk RNA-seq DESeq2 profiles from Arce et al. [11] (Supplementary Table S3 therein), confirming that 7/7 top blind Mediator targets (*MED12* on CD38, CD95/*FAS*, CD69, CD33, CD274, and CD54/*ICAM1*; *MED11* on CD95) exhibit genuine bulk RNA upregulation ($+0.50$ to $+2.29$ $\log_2\mathrm{FC}$; 6/7 at $p_{\mathrm{adj}} \leq 1.4 \times 10^{-3}$) despite opposite-sign whole-transcriptome predictions driven by bidirectional resting-versus-stimulated activation inversion. All pairs in both systems were ranked blind to perturbation identity by each architecture's mean nonconformity ratio $S_{\mathrm{KO}}/S_{\mathrm{NT}}$ (Supplementary Fig. S5a–c; Supplementary Tables S9 and S10).

In GSE213264 Spatial-CITE-seq, predictive niche reconstruction (single-pixel, 8-NN, and 16-NN PCC) and full-panel 8-NN Moran's $I$ comparisons were evaluated exclusively on held-out right-half pixels ($x > \mathrm{median}(x)$). Spatial clustering of purely observed full-slice mRNA–protein uncoupling $|z_{\mathrm{prot},i,p} - z_{\mathrm{rna},i,p}|$ (requiring zero model predictions) used directed 8-NN `cKDTree` Moran's $I$ with 200 spatial coordinate permutations per marker (one-sided empirical $p = (1 + \#\{I_{\mathrm{perm}} \geq I_{\mathrm{obs}}\})/201$, BH-FDR adjusted across the 13 canonical tissue markers per organ; Supplementary Fig. S2b–d).

#### Supplementary Note 4: Cluster-Level Risk Control (Cluster-CRC + Shift-PPI), Per-Cell SNR Gating, and Selective Abstention

Under $\Delta$-Conformal risk control [13–15], each predicted cell–antibody entry carries a calibrated 90% half-width $h_{i,p} = \hat{q}_{0.90,p}(\hat{\sigma}_{i,p} + \varepsilon)$ (or query-specific $h^{w}_{i,p} = \hat{q}^{w}_{0.90,p}(\mathbf{z}_i)(\hat{\sigma}_{i,p} + \varepsilon)$ under shift weighting). Variance-inflated Welch testing adds mean squared per-cell conformal error $(h_{i,p}/1.645)^2$ to sample variance before dividing by group size $n_g$; because correlated cluster-level bias $b_{g,p} = O(1)$ under shift or uncoupling does not decay as $1/\sqrt{n_g}$, naive and variance-inflated Welch tests fail identically. On isogenic Perturb-DE contrasts (GSE278572), where biological lineage variance is absent, per-cell conformal SNR ($\mathrm{SNR}_{g,p} = |\Delta\hat{\mu}_{g,p}|/\bar{h}_{g,p}$) directly isolates perturbation error, lifting candidate ROC-AUC by $+0.073$ to $+0.101$ over raw $|\Delta\hat{\mu}|$ under canonical thresholds ($|\Delta| \geq 0.15, p < 10^{-3}$; and $+0.094$ to $+0.122$ under relaxed $|\Delta| \geq 0.10, q < 0.05$) across all five paradigms (Supplementary Table S11). On heterogeneous multi-lineage tissues (solid tumor and BMMC), per-cell width conflates true lineage variance with cluster-mean bias. Cluster-CRC with localized Shift-PPI debiasing (`tolt_v5.crc_de` [14, 16]) therefore replaces per-cell width with an antibody-specific cluster-contrast bias envelope $B_p$ (85th-percentile contrast error over zero-label covariate-tilted 2-fold reference splits along the unlabeled reference-versus-query discriminant axis, scaled by the global median shift-width inflation factor $s_p \in [1, 2]$ on shifted query domains and $s_p = 1$ on reference) plus matched localized 30-NN residual rectification $\Delta^{\mathrm{PPI}}_{g,p} = \Delta\hat{\mu}_{g,p} + 0.5(\bar{r}^{\mathrm{NN}}_{g,p} - \bar{r}^{\mathrm{NN}}_{g_0,p})$ applied consistently to both cross-half reference calibration folds and query clusters with sign-consistency checking. Defining $S^{\mathrm{CRC}}_{g,p} = |\Delta^{\mathrm{PPI}}_{g,p}| - s_p B_p$, empirical risk-controlled thresholding selects $\hat{\lambda} = \inf\{\lambda \geq 0 : (\mathrm{FP}_{\mathrm{ref}}(\lambda) + 1)/(\mathrm{Call}_{\mathrm{ref}}(\lambda) + 1) \leq \alpha_{\mathrm{FDR}}\}$ on reference contrasts without target labels. Because FDP is non-monotone in $\lambda$ and single-donor clusters are correlated and lack cross-donor conditional shift $P(Y \mid X)$, $\hat{\lambda}$ is an empirical reference-calibrated cutoff rather than a finite-sample target-domain FDP guarantee; across all four tissue–backbone pairs, the resulting Cluster-CRC + Shift-PPI ranking outperforms per-cell SNR and outperforms or matches raw $|\Delta\hat{\mu}|$ (Supplementary Table S11). In selective abstention, target cells are ordered by per-protein mean-normalized 90% conformal width $\tilde{h}_i = \frac{1}{P}\sum_p (h_{i,p}/\bar{h}_{\cdot,p})$ and the top $a\%$ widest cells ($a \in [0, 40]$) are abstained from point evaluation, quantifying monotonic MSE reduction over 20-replicate random abstention.

### Supplementary Figures

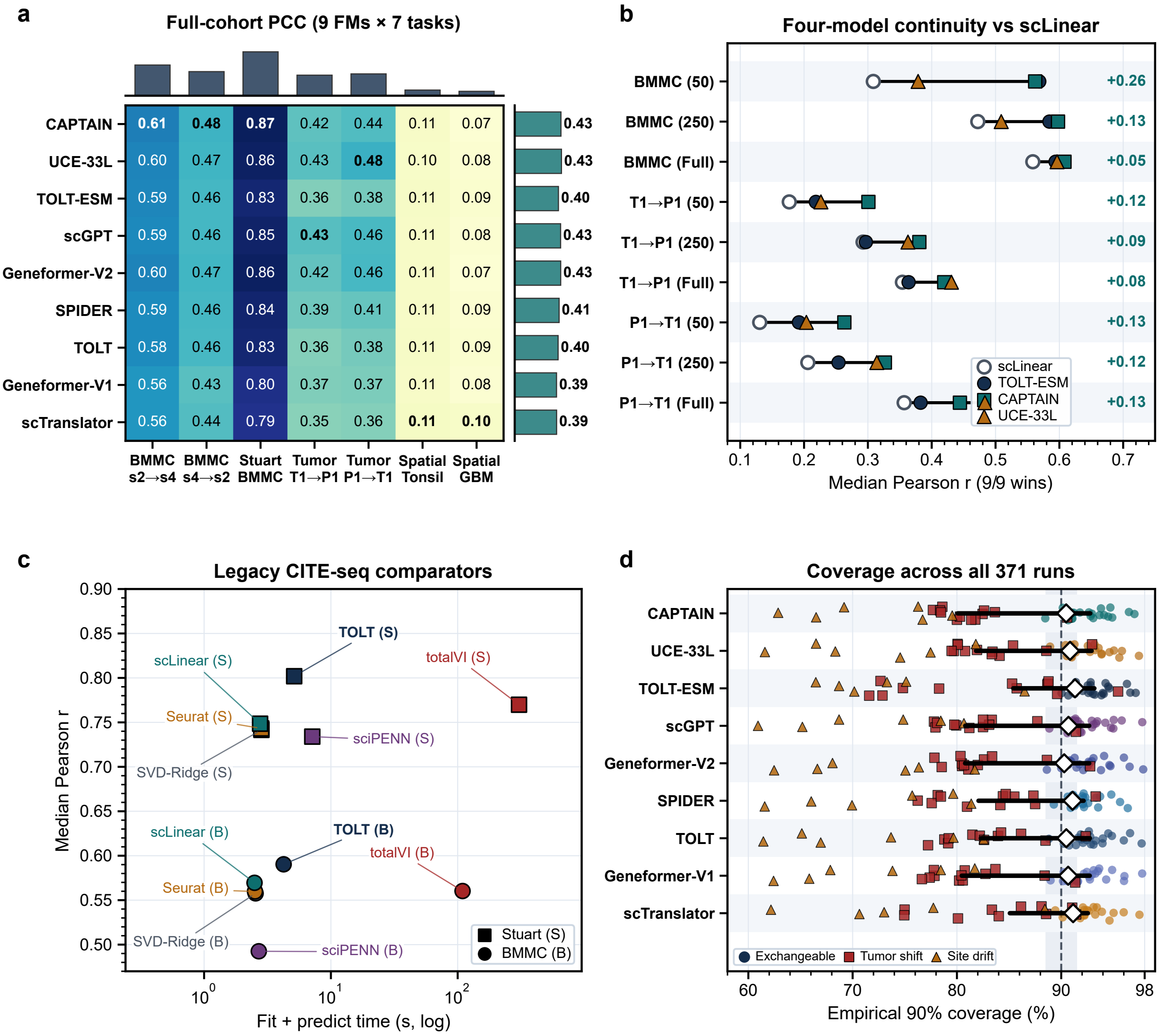


**Supplementary Fig. S1. Full-cohort 9-backbone performance matrix, scLinear continuity, legacy CITE-seq comparators, and 371-run conformal coverage stability.** **a**, Full-cohort calibrated median Pearson $r$ across all nine foundation backbones and seven matched cross-donor, solid-tumor, and spatial holdout tasks with top/right marginal means (bold indicates column leaders). **b**, Paired horizontal continuity comparison against scLinear [17] across bone marrow (GSE194122) and solid-tumor (GSE295704) splits including TOLT-ESM, CAPTAIN-Base, and UCE-33L (9/9 wins, +0.05 to +0.26 gains). **c**, Accuracy versus wall-clock runtime comparison against legacy CITE-seq translators (Seurat-Anchor, totalVI, sciPENN, scLinear, and SVD-Ridge) on GSE194122 bone marrow (B) and external Stuart bone marrow (S). **d**, Empirical 90% conformal coverage distributions across all 371 matched calibrated runs (full range down to 60.9%) stratified by exchangeable transfers (model colors), covariate-shifted solid tumors (red squares), and reverse cross-site bone marrow staining drift (ochre triangles).

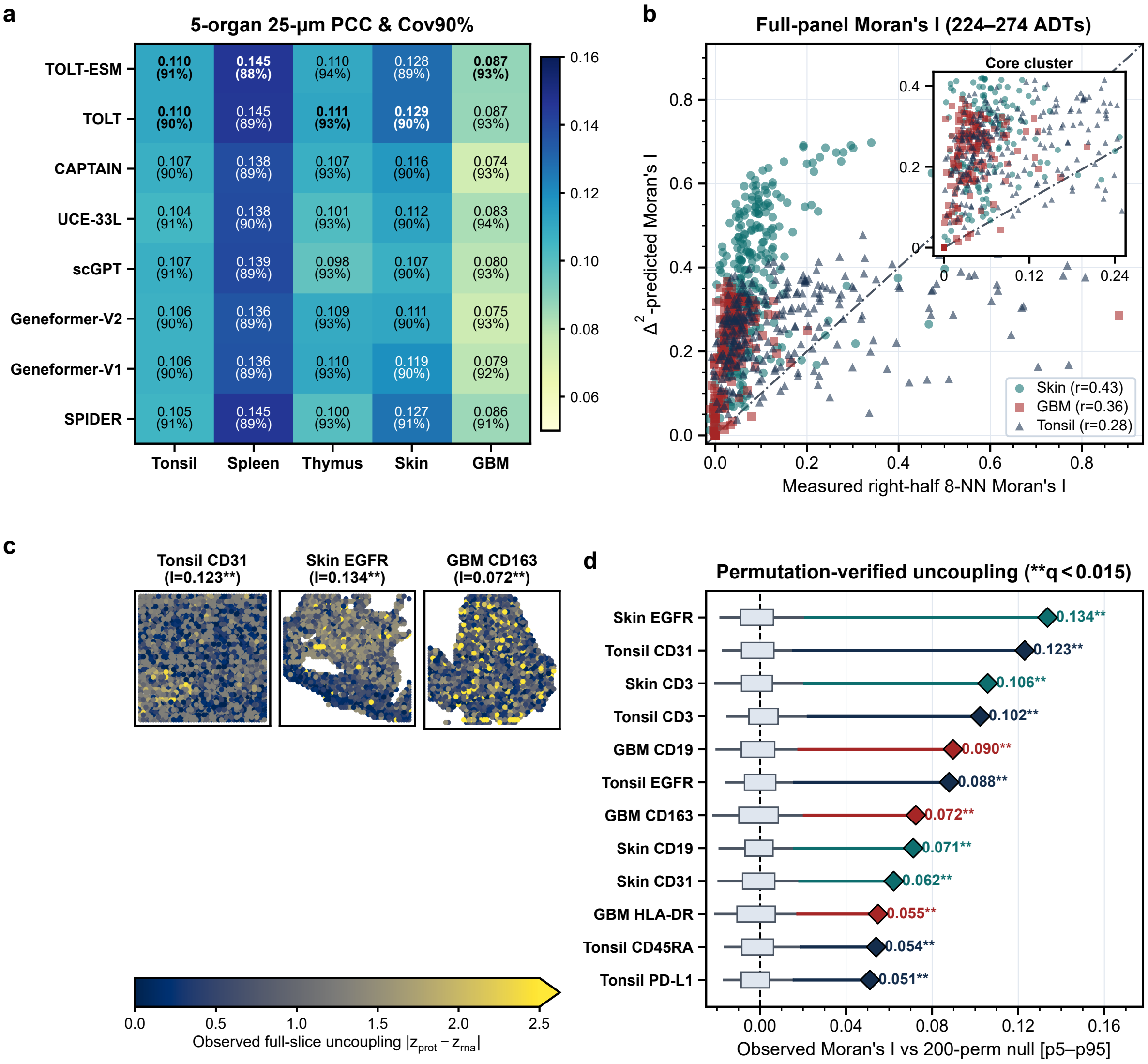


**Supplementary Fig. S2. Five-organ Spatial-CITE-seq pixel benchmarking, held-out right-half spatial autocorrelation, and permutation-verified spatial uncoupling microdomains (GSE213264).** **a**, Dual-encoded five-organ 25-$\mu$m pixel heatmap showing median Pearson $r$ and Split-Conformal 90% empirical coverage under median-$x$ left-to-right holdout across tonsil, spleen, thymus, skin, and GBM. **b**, Held-out right-half ($x > \text{median}(x)$) measured versus $\Delta^2$-predicted full-panel 8-NN Moran's $I$ across all 224–274 clean antibodies ($r = 0.430$ skin, 0.364 GBM, 0.283 tonsil; zoomed inset resolves core cluster). **c**, Observed full-slice spatial mRNA–protein uncoupling maps ($|z_{\text{prot}} - z_{\text{rna}}|$) across tonsillar CD31, epidermal skin EGFR, and glioblastoma myeloid CD163. **d**, Observed full-slice uncoupling Moran's $I$ diamonds overlaid against exact 200-permutation null envelopes ([p5, p95] whiskers and IQR boxes; **$q < 0.015$).

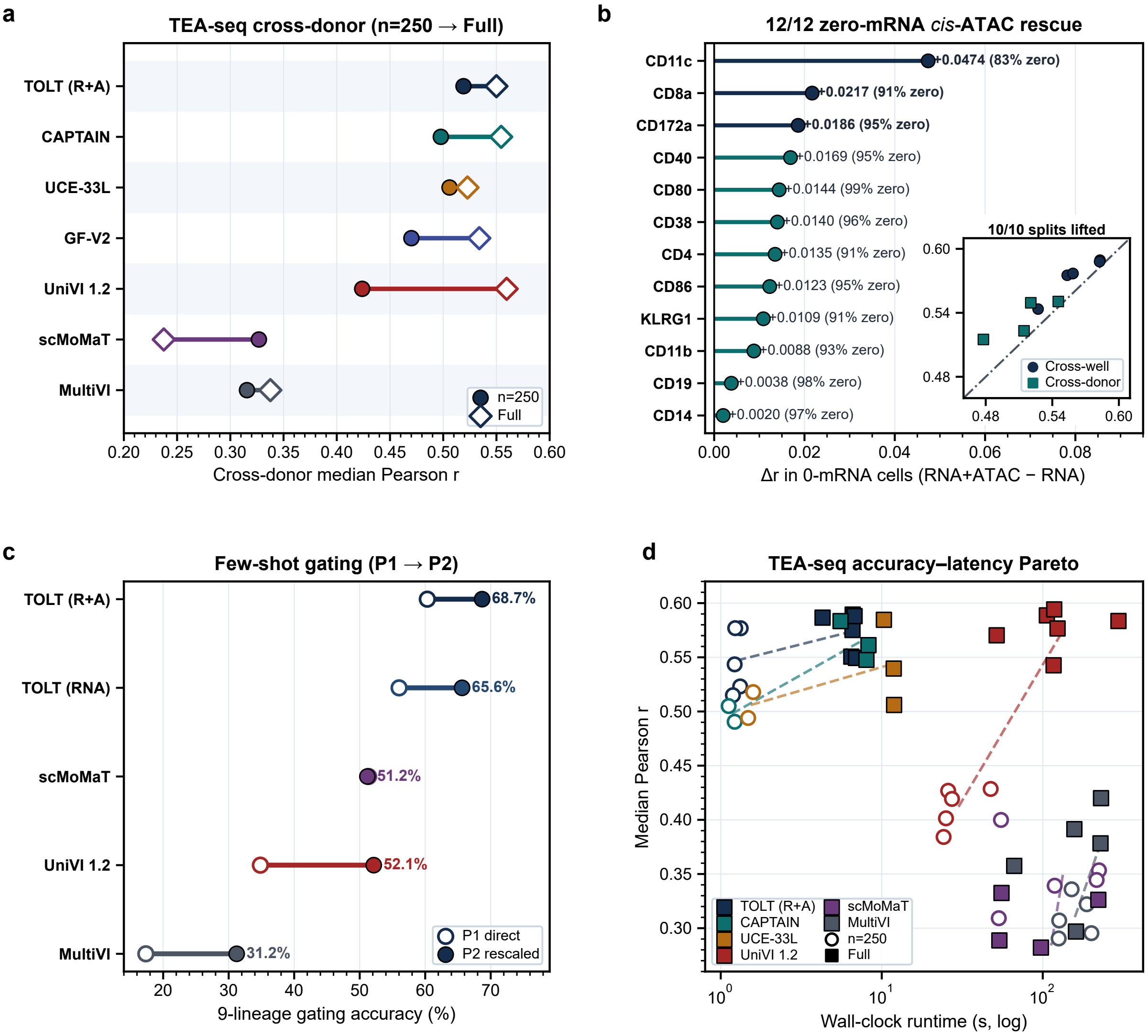


**Supplementary Fig. S3. Trimodal *cis*-chromatin buffering, zero-mRNA receptor rescue, lineage gating, and variational efficiency on PBMC TEA-seq (GSE158013, 37,745 cells, 45 clean ADTs).** **a**, Paired cross-donor dumbbell comparison ($n_{\text{ref}} = 250$ vs Full) showing TOLT (RNA+ATAC, $\Delta^2$) leading few-shot transfer ($r = 0.5190$) ahead of calibrated foundation models, UniVI 1.2.1, scMoMaT, and MultiVI. **b**, Per-receptor *cis*-ATAC correlation rescue within zero-mRNA cells across all 12 dropout receptors (12/12 positive, 83%–99% zero-mRNA cells, led by CD11c/*ITGAX* +0.0474); inset confirms consistent ATAC lift across all 10 cross-well and cross-donor splits. **c**, Few-shot cross-well 9-lineage gating accuracy (Protocol 1 → Protocol 2). **d**, Accuracy–latency Pareto frontier connecting $n_{\text{ref}} = 250$ (open circles) and Full (filled squares) regimes across methods (12–26× lower latency than variational refitting).

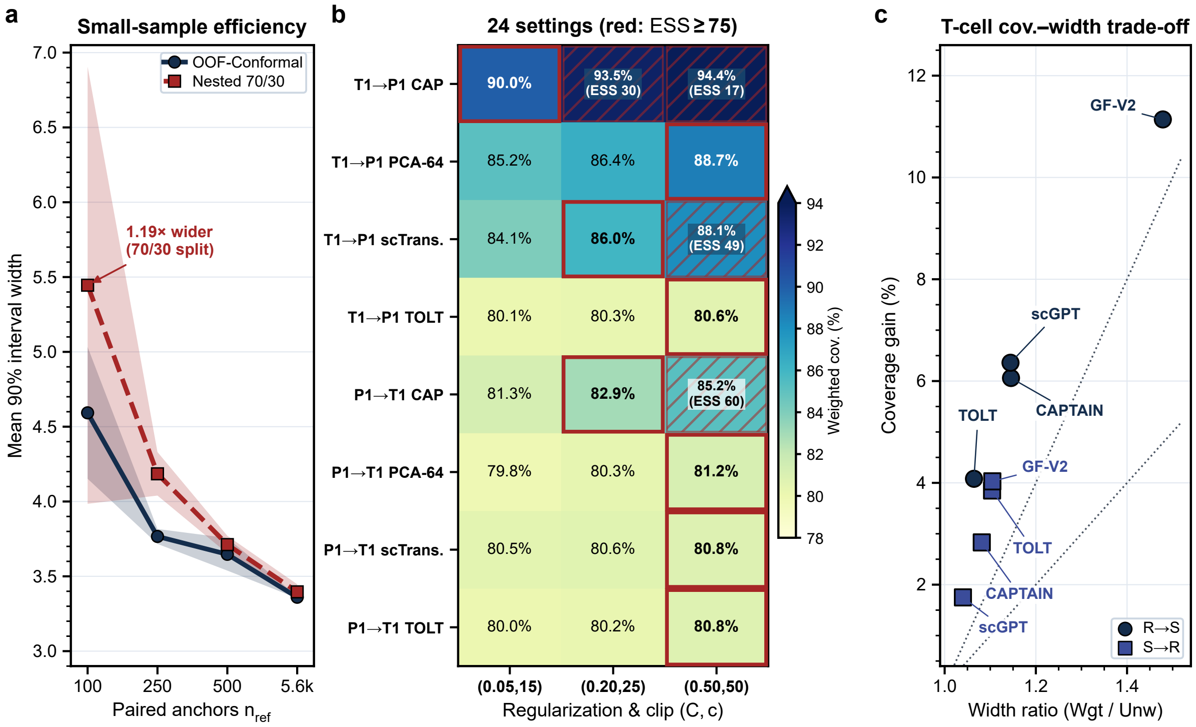


**Supplementary Fig. S4. Nested conformal small-sample width efficiency, complete 24-setting solid-tumor shift matrix, and primary T-cell coverage–width trade-off.** **a**, Multi-seed mean ± s.d. 90% conformal interval width across anchor budgets on GSE194122 (`s2d4→s4d9`, TOLT-Base) under exact finite-sample order-statistic quantiles showing that OOF-Conformal avoids the $1.19\times$ small-sample width inflation of 70/30 splitting at $n_{\mathrm{ref}} = 100$ ($1.40\times$ on solid tumors; Supplementary Table S6). **b**, Complete 24-setting bidirectional solid-tumor 5-fold OOF weighted conformal matrix (GSE295704 `T1↔P1`, 24/24 positive shifts; red borders mark zero-label ESS $\geq 75$-selected settings, while diagonal hatching flags low-ESS weight collapse below ESS $= 75$). **c**, Bidirectional coverage–width trade-off across all 8 primary human $CD4^+$ T-cell activation shifts (GSE278572, 130 pure biological ADTs) with iso-efficiency reference rays.

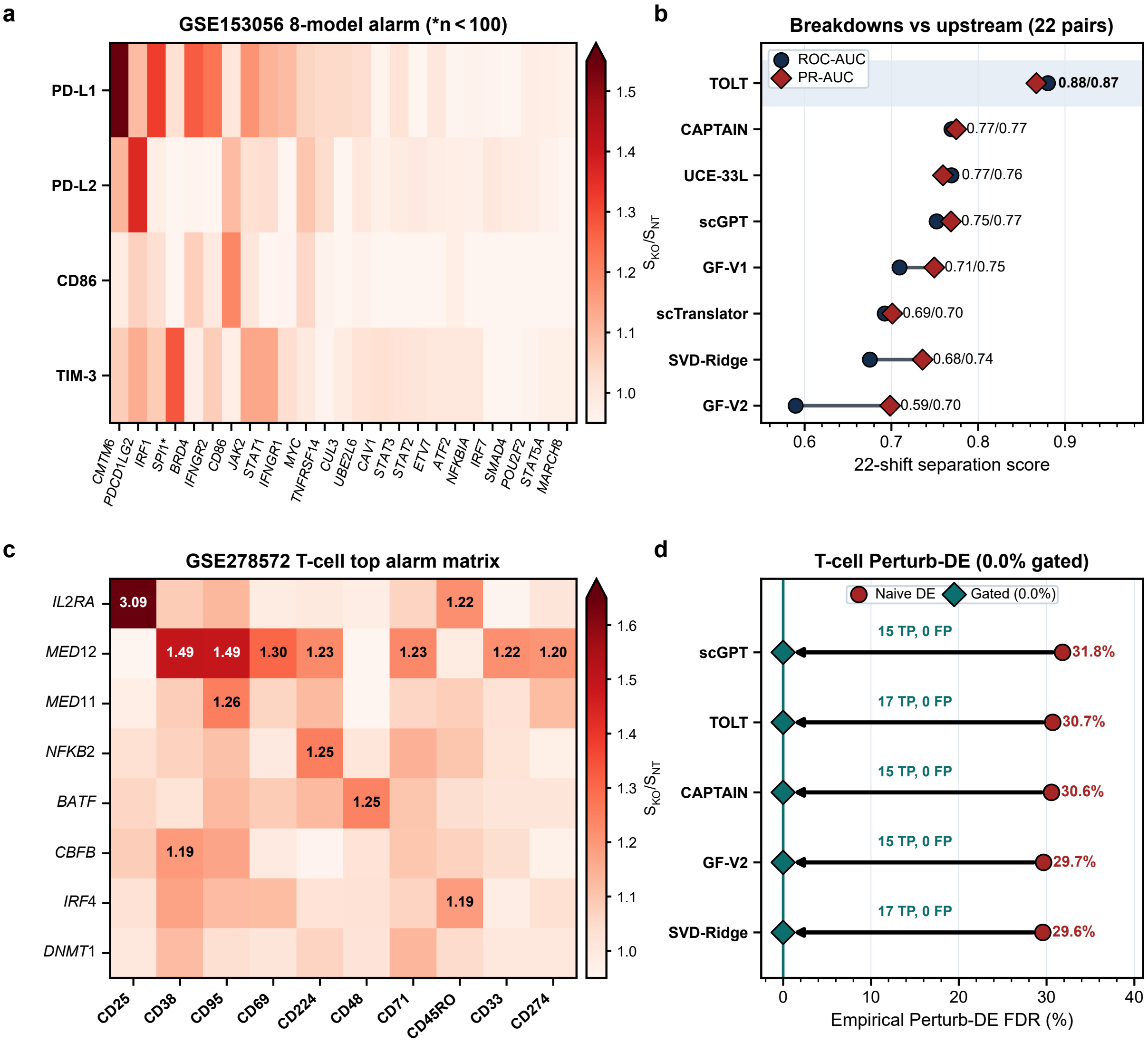


**Supplementary Fig. S5. Unified dual-system Perturb-CITE-seq conformal alarm landscapes, high-signal breakdown separation, and Perturb-DE FDR elimination across myeloid Cas9 (GSE153056) and primary T-cell CRISPRi (GSE278572).** **a**, Complete 25-KO × 4-ADT eight-model consensus conformal nonconformity ratio ($S_{\text{KO}}/S_{\text{NT}}$) heatmap on GSE153056 (asterisk marks *SPI1* with $n = 48 < 100$). **b**, Paired ROC-AUC and PR-AUC dumbbell comparison separating the 9 causal breakdowns from the 13 upstream transcriptional shifts across all eight families (led by TOLT: ROC-AUC 0.880, PR-AUC 0.867). **c**, Multi-paradigm consensus conformal alarm heatmap across top disrupted primary human $CD4^+$ T-cell proteins and CRISPRi knockouts on GSE278572 (upper colorbar extension captures *IL2RA*→CD25 at 3.09×). **d**, Paired risk-drop arrows showing empirical Perturb-DE FDR reduction from 29.6%–31.8% (naive) squarely to 0.0% (15–17 verified TPs, 0 FPs) across all five paradigms.

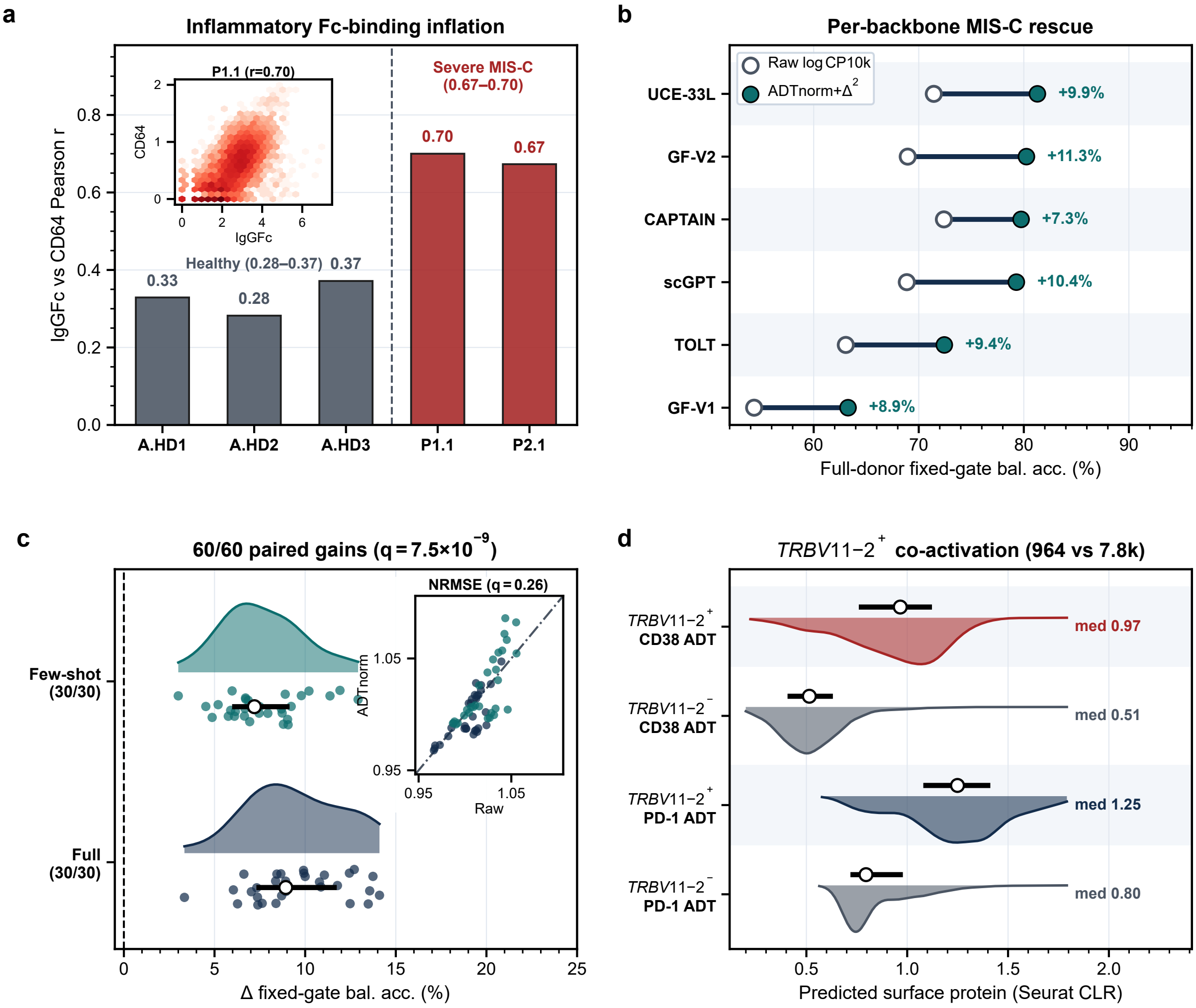



**Supplementary Fig. S6. Inflammatory Fc-binding mechanism, 60-transfer fixed-gate rescue, NRMSE neutrality, and single-cell *TRBV11-2*$^+$ clone validation in pediatric MIS-C (GSE166489, 162,777 PBMCs, 188 clean ADTs).** **a**, Non-specific IgGFc–CD64 correlation (Seurat CLR) across healthy adult controls ($r = 0.28$–$0.37$) versus severe pediatric MIS-C donors ($r = 0.67$–$0.70$; inset shows single-cell `P1.1` joint density). **b**, Per-backbone full-donor zero-refit fixed-gate balanced accuracy across six foundation models comparing raw $\log(1 + \mathrm{CP10k})$ against variance-preserving ADTnorm $+ \Delta^2$. **c**, Paired balanced-accuracy gain distributions across all 60 cross-donor transfers (30/30 full at +9.54%, 30/30 few-shot at +7.65%, $q = 7.5 \times 10^{-9}$) with embedded scale-invariant NRMSE neutrality check ($q = 0.26$). **d**, Single-cell predicted surface CD38 and PD-1 distributions (Seurat CLR) contrasting superantigen-expanded *TRBV11-2*$^+$ clones ($n = 964$) against *TRBV11-2*$^-$ T cells ($n = 7{,}789$).

### Supplementary Tables

**Supplementary Table S1. Complete paired Wilcoxon signed-rank tests (within-family BH-FDR $q$, $m = 9$ vs Direct and $m = 9$ vs Local SVD-Ridge) and 2,000-bootstrap 95% confidence intervals across all nine foundation backbones (Table 2 statistical summary).** Note: scTranslator-2M (35 single-seed runs using solver default $r \leq 64$) is compared in the vs-SVD column against 3-seed Local SVD-Ridge (adaptive $r \leq \max(8, \lfloor n_{\text{ref}}/3 \rfloor)$), accounting for scarce-anchor rank divergence despite +0.0782 lift (33/35 wins, $q = 5.8 \times 10^{-9}$) over its own direct probe and parity or gain over SVD at full cohort on 4/7 tasks.

| **Backbone (Simplex, $n$)** | **$\Delta r$ vs Dir. (95% CI)** | **Wins** | **$q_{\text{FDR}}$ (Dir.)** | **$\Delta r$ vs SVD (95% CI)** | **$q_{\text{FDR}}$ (SVD)** | **Cov90 (95% CI)** |
|---|---|---|---|---|---|---|
| CAPTAIN ($\Delta^3$, 42) | +.082 (+.059, +.105) | 39/42 | $1.1 \times 10^{-9}$ | +.097 (+.070, +.126) | $6.0 \times 10^{-7}$ | .905 (.825–.910) |
| scTrans. ($\Delta^3$, 35) | +.078 (+.058, +.101) | 33/35 | $5.8 \times 10^{-9}$ | −.031 (−.053, −.010) | $1.6 \times 10^{-2}$ | .911 (.884–.922) |
| TOLT-ESM ($\Delta^3$, 42) | +.062 (+.041, +.084) | 39/42 | $1.0 \times 10^{-10}$ | +.063 (+.042, +.087) | $3.7 \times 10^{-7}$ | .913 (.887–.927) |
| GF-V1 ($\Delta^2$, 42) | +.030 (+.022, +.037) | 38/42 | $8.1 \times 10^{-8}$ | −.009 (−.015, −.004) | $1.6 \times 10^{-2}$ | .907 (.832–.916) |
| SPIDER ($\Delta^3$, 42) | +.023 (+.018, +.028) | 42/42 | $3.7 \times 10^{-8}$ | +.034 (+.023, +.046) | $4.5 \times 10^{-6}$ | .911 (.864–.917) |
| TOLT-Base ($\Delta^2$, 42) | +.019 (+.012, +.026) | 39/42 | $8.5 \times 10^{-8}$ | +.020 (+.010, +.033) | $1.4 \times 10^{-4}$ | .905 (.852–.921) |
| scGPT ($\Delta^2$, 42) | +.010 (+.008, +.013) | 40/42 | $4.7 \times 10^{-8}$ | +.036 (+.023, +.051) | $4.1 \times 10^{-5}$ | .907 (.832–.915) |
| GF-V2 ($\Delta^2$, 42) | +.007 (+.005, +.010) | 36/42 | $8.1 \times 10^{-8}$ | +.031 (+.021, +.043) | $1.5 \times 10^{-6}$ | .903 (.827–.916) |
| UCE-33L ($\Delta^2$, 42) | +.007 (+.004, +.010) | 36/42 | $1.0 \times 10^{-5}$ | +.049 (+.035, +.064) | $9.8 \times 10^{-7}$ | .908 (.844–.912) |
| **Pooled (371)** | +.034 (+.029, +.040) | **342/371** | $1.8 \times 10^{-56}$ | – | – | **.903–.913** |

**Supplementary Table S2. Decomposition of scTranslator-2M scale rescue into reference-only per-protein affine unit alignment ($a_p \hat{f}_{p,\text{zs}} + b_p$) versus full $\Delta^3$ simplex calibration across all five single-cell transfers (Fig. 2b).** Reference-only affine alignment removes the 34.6–194.6× platform unit offset while leaving correlation near zero ($r$ = 0.019–0.140); $\Delta^3$ calibration cuts the remaining MSE by a further 18.8%–60.5% and lifts $r$ by +0.28 to +0.65.

| **Cohort** | **Split** | **Raw MSE** | **Aff. MSE** | **$\Delta^3$ MSE** | **Unit Fold** | **$\Delta^3$ vs Aff.** | **Aff. $r$** | **$\Delta^3$ $r$ ($\Delta r$)** |
|---|---|---|---|---|---|---|---|---|
| GSE194122 BMMC | `s2d4→s4d9` | 308.92 | 1.587 | **0.900** | 194.6× | **−43.3%** | 0.031 | **0.557 (+0.526)** |
| GSE194122 BMMC | `s4d9→s2d4` | 353.88 | 2.532 | **1.714** | 139.8× | **−32.3%** | 0.019 | **0.440 (+0.420)** |
| GSE128639 Stuart | Donor A→B | 89.00 | 1.292 | **0.510** | 68.9× | **−60.5%** | 0.140 | **0.789 (+0.649)** |
| GSE295704 Tumor | `T1→P1` | 101.66 | 1.793 | **1.366** | 56.7× | **−23.9%** | 0.074 | **0.351 (+0.277)** |
| GSE295704 Tumor | `P1→T1` | 55.09 | 1.594 | **1.294** | 34.6× | **−18.8%** | 0.064 | **0.355 (+0.291)** |

**Supplementary Table S3. Continuity benchmark against scLinear [17] across matched hematologic (GSE194122) and solid-tumor (GSE295704) cross-donor splits (9/9 wins by calibrated foundation models; Supplementary Fig. S1b).**

| **Cohort / Split** | $n_{\text{ref}}$ | **scLinear** | **TOLT-ESM ($\Delta^3$)** | **UCE-33L ($\Delta^2$)** | **CAPTAIN ($\Delta^3$)** | **Best Gain** |
|---|---|---|---|---|---|---|
| GSE194122 `s2d4→s4d9` | 50 | 0.3085 | **0.5685** | 0.3787 | 0.5621 | **+0.2600** |
| GSE194122 `s2d4→s4d9` | 250 | 0.4722 | 0.5845 | 0.5089 | **0.5979** | +0.1257 |
| GSE194122 `s2d4→s4d9` | 5584 | 0.5584 | 0.5941 | 0.5964 | **0.6080** | +0.0496 |
| GSE295704 `T1→P1` | 50 | 0.1768 | 0.2185 | 0.2264 | **0.3008** | +0.1240 |
| GSE295704 `T1→P1` | 250 | 0.2924 | 0.2968 | 0.3628 | **0.3806** | +0.0882 |
| GSE295704 `T1→P1` | 2378 | 0.3541 | 0.3638 | **0.4309** | 0.4196 | +0.0768 |
| GSE295704 `P1→T1` | 50 | 0.1305 | 0.1920 | 0.2036 | **0.2631** | +0.1326 |
| GSE295704 `P1→T1` | 250 | 0.2059 | 0.2540 | 0.3140 | **0.3266** | +0.1207 |
| GSE295704 `P1→T1` | 9912 | 0.3568 | 0.3826 | **0.4833** | 0.4442 | **+0.1265** |

**Supplementary Table S4. Full-scale parity between the exact Theorem 1 shared-$V$-fold nested-CV solver (`src/tolt_v5`) and independent-fold benchmark permutations using exact finite-sample conformal order statistics.** CAPTAIN-Base full-cohort parity uses frozen 512-d embeddings ($\Delta^2$).

| Cohort / Split | Backbone | $n_{\text{ref}}$ | Indep. $r$ | Thm. 1 $r$ | $\Delta r$ | Indep. Cov | Thm. 1 Cov | $\Delta$Cov |
|---|---|---|---|---|---|---|---|---|
| GSE194122 `s2d4→s4d9` | CAPTAIN ($\Delta^2$) | 5,584 | 0.5825 | 0.5812 | −0.0013 | 90.79% | 90.92% | +0.14% |
| GSE194122 `s2d4→s4d9` | scGPT-33M ($\Delta^2$) | 5,584 | 0.5887 | 0.5881 | −0.0006 | 91.28% | 91.33% | +0.05% |
| GSE295704 `T1→P1` | CAPTAIN ($\Delta^2$) | 2,378 | 0.3979 | 0.3955 | −0.0024 | 80.35% | 81.02% | +0.67% |
| GSE295704 `T1→P1` | TOLT-Base ($\Delta^2$) | 2,378 | 0.3568 | 0.3605 | +0.0037 | 77.00% | 77.33% | +0.33% |

**Supplementary Table S5. Head-to-head TEA-seq trimodal benchmark (GSE158013, 37,745 PBMCs, 45 clean ADTs) comparing TOLT (RNA+ATAC, $\Delta^2$) against UniVI 1.2.1 [18], MultiVI, scMoMaT, and calibrated foundation backbones across all five evaluation tiers (Supplementary Fig. S3).**

| Tier / Budget | Method | Med. $r$ | MSE | P1 Acc (%) | P2 Acc (%) | Time (s) |
|---|---|---|---|---|---|---|
| Within-Well (Full) | **TOLT (RNA+ATAC, $\Delta^2$)** | **0.5866** | 1.2482 | **74.57** | 77.09 | **4.3** |
| | UCE-33L / CAPTAIN ($\Delta^2$) | 0.5846 / 0.5834 | 1.261 / **1.247** | 74.1 / 74.0 | **77.3** / 76.5 | 10.3 / 5.6 |
| | Geneformer-V2 ($\Delta^2$) | 0.5806 | 1.2658 | 70.30 | 74.77 | 7.3 |
| | UniVI 1.2.1 | 0.5703 | 1.2803 | 69.08 | 72.90 | 51.7 |
| | MultiVI / scMoMaT | 0.3575 / 0.2887 | 1.495 / 3.316 | 27.2 / 56.7 | 45.8 / 55.6 | 66.5 / 53.8 |
| Cross-Well ($n$=250) | **TOLT (RNA+ATAC, $\Delta^2$)** | **0.5657** | **1.3310** | **60.32** | **68.69** | **1.3** |
| | TOLT (RNA, $\Delta^2$) | 0.5481 | 1.3578 | 56.01 | 65.63 | 1.2 |
| | UniVI 1.2.1 | 0.4041 | 1.4390 | 34.84 | 52.14 | 25.0 |
| | scMoMaT / MultiVI | 0.3642 / 0.3066 | 2.316 / 1.622 | 51.4 / 17.4 | 51.2 / 31.2 | 132 / 147 |
| Cross-Well (Full) | UniVI 1.2.1 | **0.5888** | **1.2533** | **71.04** | **72.03** | 173.0 |
| | **TOLT (RNA+ATAC, $\Delta^2$)** | 0.5842 | 1.2798 | 67.35 | 70.33 | **6.7** |
| | TOLT (RNA, $\Delta^2$) | 0.5730 | 1.3439 | 53.20 | 65.86 | 6.7 |
| | MultiVI / scMoMaT | 0.4111 / 0.3136 | 1.411 / 3.601 | 39.9 / 50.3 | 50.6 / 48.6 | 304 / 125 |
| Cross-Donor ($n$=250) | **TOLT (RNA+ATAC, $\Delta^2$)** | **0.5190** | **1.8300** | **53.27** | **53.68** | 1.3 |
| | UCE-33L / CAPTAIN ($\Delta^2$) | 0.5060 / 0.4978 | 1.844 / 1.882 | 51.7 / 43.1 | 52.5 / 49.1 | 1.5 / **1.2** |
| | Geneformer-V2 ($\Delta^2$) | 0.4701 | 1.8898 | 40.05 | 47.97 | 1.3 |
| | UniVI 1.2.1 | 0.4239 | 1.8774 | 34.02 | 45.01 | 37.4 |
| | scMoMaT / MultiVI | 0.3268 / 0.3156 | 2.647 / 2.020 | 38.7 / 32.4 | 37.9 / 33.5 | 135 / 176 |
| Cross-Donor (Full) | UniVI 1.2.1 | **0.5596** | **1.7500** | 50.65 | 50.81 | 120.2 |
| | CAPTAIN-Base ($\Delta^2$) | 0.5544 | 1.7896 | 48.25 | 50.53 | 8.2 |
| | **TOLT (RNA+ATAC, $\Delta^2$)** | 0.5500 | 1.7780 | 49.14 | **52.55** | **6.7** |
| | UCE-33L / GF-V2 ($\Delta^2$) | 0.5228 / 0.5339 | 1.813 / 1.828 | **51.0** / 42.3 | 51.7 / 47.9 | 11.9 / 9.1 |

**Supplementary Table S6. Strict Nested 70/30 Split-Conformal versus OOF-Conformal evaluation under exact finite-sample conformal order statistics (averaged across 3–5 seeds per task and budget; Fig. 4a and Supplementary Fig. S4a).**

| Cohort / Task | Model | $n_{\text{ref}}$ | OOF $r$ | Nest. $r$ | OOF Cov | Nest. Cov | $\Delta$Cov | OOF W | Nest. W |
|---|---|---|---|---|---|---|---|---|---|
| GSE194122 `s2d4→s4d9` | TOLT | 100 | 0.4242 | 0.3905 | 91.27% | 90.52% | −0.75% | 4.593 | 5.446 |
| GSE194122 `s2d4→s4d9` | TOLT | 500 | 0.5105 | 0.5015 | 91.60% | 91.35% | −0.26% | 3.647 | 3.712 |
| GSE194122 `s2d4→s4d9` | TOLT | 5584 | 0.5829 | 0.5753 | 91.34% | 91.27% | −0.07% | 3.360 | 3.396 |
| GSE194122 `s2d4→s4d9` | scGPT | 5584 | 0.5879 | 0.5851 | 91.29% | 91.44% | +0.15% | 3.369 | 3.420 |
| GSE128639 DonorA→B | TOLT | 500 | 0.8009 | 0.7828 | 89.85% | 89.61% | −0.24% | 2.062 | 2.139 |
| GSE128639 DonorA→B | TOLT | 15437 | 0.8336 | 0.8320 | 88.78% | 88.49% | −0.28% | 1.810 | 1.800 |
| GSE295704 `T1→P1` | TOLT | 100 | 0.1711 | 0.1554 | 79.04% | 80.40% | +1.36% | 3.645 | 5.116 |
| GSE295704 `T1→P1` | TOLT | 500 | 0.3062 | 0.2938 | 78.46% | 77.69% | −0.77% | 2.936 | 2.966 |
| GSE295704 `T1→P1` | TOLT | 2378 | 0.3608 | 0.3523 | 77.10% | 76.90% | −0.20% | 2.722 | 2.737 |

**Supplementary Table S7. Zero-label Tibshirani likelihood-ratio weighted conformal prediction across cross-cancer solid tumor (GSE295704, 130 ADTs; strict 5-fold cross-fitted OOF domain probabilities, unlabeled $\mathrm{ESS} \geq 75$ selection, 0.0% infinite-interval mass), reverse cross-site bone marrow (GSE194122 `s4d9`→`s2d4`, 134 ADTs; identical 5-fold OOF protocol exposing conditional $P(Y \mid X)$ staining drift), and primary human $CD4^+$ T-cell activation (GSE278572, 130 ADTs, fixed $C{=}0.10, c{=}25$).** Unweighted baselines use exact finite-sample conformal order statistics; full-cohort CAPTAIN rows use frozen 512-d embeddings ($\Delta^2$); $\Delta$Cov is computed from unrounded values prior to display.

| Cohort / Shift | Backbone | $(C, c)$ / ESS | AUROC | Unw. | Wgt. | $\Delta$Cov | Wid. (U→W) | Wilcox. $p$ |
|---|---|---|---|---|---|---|---|---|
| GSE295704 `T1`→`P1` | CAPTAIN ($\Delta^2$) | (.05, 15)/75.9 | 0.9985 | 80.35% | **89.98%** | **+9.63%** | 2.95→3.82 | $9.8 \times 10^{-23}$ |
| GSE295704 `T1`→`P1` | PCA-64 | (.50, 50)/80.0 | 0.9752 | 81.38% | **88.72%** | +7.34% | 3.00→3.68 | $1.8 \times 10^{-20}$ |
| GSE295704 `T1`→`P1` | scTrans. | (.20, 25)/83.1 | 0.9851 | 74.86% | 85.98% | **+11.12%** | 2.59→3.30 | $2.3 \times 10^{-21}$ |
| GSE295704 `T1`→`P1` | TOLT-Base | (.50, 50)/126.7 | 0.9467 | 77.00% | 80.60% | +3.61% | 2.72→2.97 | $3.6 \times 10^{-13}$ |
| GSE295704 `P1`→`T1` | CAPTAIN ($\Delta^2$) | (.20, 25)/134.1 | 0.9984 | 78.32% | 82.94% | +4.62% | 2.75→3.13 | $8.5 \times 10^{-17}$ |
| GSE295704 `P1`→`T1` | PCA-64 | (.50, 50)/321.9 | 0.9752 | 77.46% | 81.17% | +3.71% | 2.70→2.93 | $8.4 \times 10^{-18}$ |
| GSE295704 `P1`→`T1` | TOLT-Base | (.50, 50)/367.0 | 0.9461 | 79.42% | 80.80% | +1.38% | 2.91→3.00 | $1.1 \times 10^{-7}$ |
| GSE295704 `P1`→`T1` | scTrans. | (.50, 50)/224.4 | 0.9852 | 79.97% | 80.84% | +0.87% | 2.93→2.98 | $7.8 \times 10^{-2}$ |
| GSE194122 `s4d9`→`s2d4` | CAPTAIN ($\Delta^2$) | (.50, 50)/223.4 | 0.9812 | 62.17% | 64.77% | +2.60% | 2.13→2.25 | $3.3 \times 10^{-9}$ |
| GSE194122 `s4d9`→`s2d4` | scTrans. | (.50, 50)/804.8 | 0.8685 | 62.11% | 63.17% | +1.06% | 2.15→2.19 | $2.1 \times 10^{-5}$ |
| GSE194122 `s4d9`→`s2d4` | PCA-64 | (.50, 50)/447.7 | 0.9405 | 61.85% | 62.74% | +0.89% | 2.15→2.19 | $3.9 \times 10^{-4}$ |
| GSE194122 `s4d9`→`s2d4` | scGPT-33M | (.50, 50)/462.0 | 0.9415 | 60.87% | 61.68% | +0.81% | 2.07→2.09 | $2.4 \times 10^{-3}$ |
| GSE278572 Rest.→Stim. | GF-V2-104M | (.10, 25) | 0.9969 | 80.52% | **91.66%** | **+11.14%** | 2.39→3.53 | $5.2 \times 10^{-23}$ |
| GSE278572 Rest.→Stim. | CAPTAIN ($\Delta^2$) | (.10, 25) | 0.9904 | 81.14% | 87.20% | +6.06% | 2.39→2.74 | $2.1 \times 10^{-12}$ |
| GSE278572 Rest.→Stim. | scGPT-33M | (.10, 25) | 0.9860 | 80.41% | 86.77% | +6.36% | 2.35→2.69 | $6.7 \times 10^{-11}$ |
| GSE278572 Rest.→Stim. | TOLT-Base | (.10, 25) | 0.9809 | 80.96% | 85.04% | +4.07% | 2.34→2.49 | $4.3 \times 10^{-5}$ |
| GSE278572 Stim.→Rest. | GF-V2-104M | (.10, 25) | 0.9959 | 86.05% | **90.08%** | +4.03% | 2.77→3.06 | $8.0 \times 10^{-17}$ |
| GSE278572 Stim.→Rest. | TOLT-Base | (.10, 25) | 0.9819 | 85.61% | **89.46%** | +3.85% | 2.74→3.03 | $2.3 \times 10^{-14}$ |
| GSE278572 Stim.→Rest. | CAPTAIN ($\Delta^2$) | (.10, 25) | 0.9898 | 86.23% | 89.06% | +2.83% | 2.75→2.97 | $2.6 \times 10^{-11}$ |
| GSE278572 Stim.→Rest. | scGPT-33M | (.10, 25) | 0.9850 | 86.19% | 87.94% | +1.75% | 2.71→2.82 | $1.2 \times 10^{-5}$ |

**Supplementary Table S8. Quantitative $P(X)$-versus-$P(Y \mid X)$ shift miscoverage decomposition and zero-refit closure under the exact Theorem 1 shared-fold solver and exact conformal order-statistic quantiles (Fig. 4f).** Zero-label 5-fold OOF weighting ($\mathrm{ESS} \geq 75$, 0.0% $+\infty$ mass) quantifies repairable covariate lift $\Delta_{\mathrm{cov}}^{(X)}$ versus residual conditional drift $\Delta_{\mathrm{cov}}^{(Y|X)}$, while quantile-only target recalibration ($n_{\mathrm{tgt}} \in \{10, 25, 100\}$, 5-seed means; $n_{\mathrm{tgt}} = 50$ gives 90.1%–90.3%) and Online ACI ($\gamma = 0.01$) restore nominal validity without refitting. CAPTAIN-Base uses frozen 512-d embeddings ($\Delta^2$).

| Cohort / Shift | Model | AUROC/ESS | Unw. | Wgt. | $\Delta^{(X)}/\Delta^{(Y \mid X)}$ | $n$=10/25 | $n$=100 | ACI |
|---|---|---|---|---|---|---|---|---|
| GSE295704 `T1`→`P1` | CAPTAIN ($\Delta^2$) | .999/75.9 | 81.0% | **90.7%** | +9.6 / −0.7 | 90.8 / 92.8% | 90.0% | **89.9%** |
| GSE295704 `T1`→`P1` | scTrans. | .985/83.1 | 75.7% | 86.4% | +10.8 / +3.6 | 91.6 / 93.0% | 90.1% | **89.7%** |
| GSE295704 `T1`→`P1` | TOLT-Base | .947/126.7 | 77.3% | 81.2% | +3.9 / +8.8 | **91.0** / 93.0% | 89.9% | **89.8%** |
| GSE194122 `s4d9`→`s2d4` | CAPTAIN ($\Delta^2$) | .981/223.4 | 62.3% | 64.9% | +2.6 / +25.1 | **90.6** / 91.8% | 90.1% | **88.0%** |
| GSE194122 `s4d9`→`s2d4` | scGPT-33M | .942/462.0 | 60.9% | 61.5% | +0.6 / +28.5 | **90.8** / 91.6% | 90.3% | **87.7%** |

**Supplementary Table S9. Blind unsupervised uncoupling discovery across both CRISPR screens (GSE153056 myeloid Cas9, 96 pairs; GSE278572 primary human $CD4^+$ T-cell CRISPRi, 3,640 pairs), ranked by Split-Conformal nonconformity ratio $S_{\mathrm{KO}}/S_{\mathrm{NT}}$ (Fig. 5 and Supplementary Fig. S5).** On GSE153056, the final two columns report strictly non-circular validation against purely measured RNA–ADT biology (0–1 transcriptome-wide RNA DEGs and null cognate mRNA $q_{\mathrm{RNA}} \geq 0.05$: *CMTM6*–PD-L1, *CD86*–CD86, *PDCD1LG2*–PD-L2; TOLT 3/3 in Top 5, Fisher $p = 7.0 \times 10^{-5}$). On GSE278572, the final two columns report severe-breakdown discovery ($|\Delta\mu_{\mathrm{true}}| \geq 0.25$, recovery $< 30\%$, $n = 32$).

| Screen | Model Family | Cons. ROC | Cons. PR | Top-$k$ Hits | Fisher $p$ | Bio./Sev. ROC | Bio./Sev. PR |
|---|---|---|---|---|---|---|---|
| GSE153056 (96) | **TOLT (Native $\hat{\sigma}$)** | **0.9476** | **0.7496** | **5/5 (3/3 Bio)** | $2.1 \times 10^{-6}$ | **0.9928** | **0.8667** |
| | CAPTAIN-Base | 0.9336 | 0.7033 | 4/5 (2/3 Bio) | $1.8 \times 10^{-4}$ | 0.9892 | 0.8333 |
| | UCE-33L | 0.9336 | 0.6818 | 4/5 (2/3 Bio) | $1.8 \times 10^{-4}$ | 0.9821 | 0.7917 |
| | scGPT-33M | 0.9259 | 0.6965 | 4/5 (2/3 Bio) | $1.8 \times 10^{-4}$ | 0.9892 | 0.8333 |
| | GF-V1-30M | 0.9183 | 0.6873 | 4/5 (2/3 Bio) | $1.8 \times 10^{-4}$ | 0.9892 | 0.8333 |
| | SVD-Ridge (OOF) | 0.9119 | 0.6739 | 4/5 (2/3 Bio) | $1.8 \times 10^{-4}$ | 0.9892 | 0.8333 |
| | scTranslator-2M | 0.9042 | 0.6211 | 3/5 (2/3 Bio) | $5.3 \times 10^{-3}$ | 0.9857 | 0.8095 |
| | GF-V2-104M | 0.8889 | 0.6448 | 4/5 (2/3 Bio) | $1.8 \times 10^{-4}$ | 0.9821 | 0.6984 |
| GSE278572 (3,640) | **TOLT-Base** | 0.6694 | 0.2827 | **18/20 (10/10)** | $2.7 \times 10^{-25}$ | 0.7434 | **0.3637** |
| | GF-V2-104M | **0.6796** | 0.2561 | 17/20 (10/10) | $5.2 \times 10^{-23}$ | 0.7463 | 0.3511 |
| | scGPT-33M | 0.6759 | **0.2867** | 17/20 (9/10) | $5.2 \times 10^{-23}$ | **0.7626** | 0.3437 |
| | CAPTAIN-Base | 0.6702 | 0.2698 | 17/20 (10/10) | $5.2 \times 10^{-23}$ | 0.7256 | 0.3530 |
| | SVD-Ridge (OOF) | 0.6696 | 0.2653 | 17/20 (10/10) | $5.2 \times 10^{-23}$ | 0.7428 | 0.3541 |

**Supplementary Table S10. Dual-system non-circular CRISPR discovery audits (Fig. 5c inset and Section 2.5). (a)** GSE153056 purely measured RNA–ADT uncoupling ground truth (3 transcriptomically silent loci): direct single-gene cognate baselines (M1–M2) and leak-free raw whole-transcriptome residuals (M3, SVD fitted strictly on training NT cells, $n = 1{,}670$) versus calibrated whole-transcriptome conformal screening. **(b)** GSE278572 (3,640 pairs) strict Leave-One-Model-Out (LOMO, excluding the scored architecture from breakdown truth) and cross-paradigm validation (each deep FM scored solely against linear SVD-Ridge; SVD-Ridge against 4 FMs). Independent external bulk RNA-seq DESeq2 profiles [11] additionally confirm 7/7 top blind Mediator conformal hits (*MED12*→CD38 +1.54, $p_{\mathrm{adj}} = 1.2 \times 10^{-9}$; CD95/*FAS* +0.50, $7.9 \times 10^{-4}$; CD69 +0.70, $6.1 \times 10^{-7}$; CD33 +2.29, $4.5 \times 10^{-14}$; CD274 +1.58, $2.4 \times 10^{-15}$; CD54/*ICAM1* +0.74, $3.9 \times 10^{-2}$; *MED11*→CD95 +0.50, $1.4 \times 10^{-3}$; full table in `Source_Data.xlsx`).

| **(a) GSE153056 (96 pairs): single-gene baselines (M1–M2) & raw whole-Tx (M3) vs conformal screening** | | | | | | | | |
|---|---|---|---|---|---|---|---|---|
| **Method** | **Type** | **All-96 ROC** | **All-96 PR** | **Top-5** | **Sig-22 ROC** | **Sig-22 PR** | **Cur.-4 PR** | **Cal. Cov?** |
| M1 Cognate $z$-Disc. | Single-gene | 0.9391 | 0.2619 | 1/3 | 0.7018 | 0.2619 | 0.2083 | No |
| M2 Cognate OLS | Single-gene | 0.8996 | 0.1689 | 0/3 | 0.5263 | 0.1737 | 0.1892 | No |
| M3 Raw Whole-Tx | Unnorm. (leak-free) | 0.9892 | 0.8333 | 2/3 | 0.9474 | 0.8333 | 0.6705 | No |
| Conformal (SVD-Ridge) | Cal. linear | 0.9857 | 0.8095 | 2/3 | 0.9298 | 0.8095 | 0.6374 | Yes |
| Conformal (CAPTAIN) | Cal. CITE FM | 0.9892 | 0.8333 | 2/3 | 0.9474 | 0.8333 | 0.6726 | Yes |
| Conformal (scGPT-33M) | Cal. RNA FM | 0.9892 | 0.8333 | 2/3 | 0.9474 | 0.8333 | 0.6705 | Yes |
| **Conformal (TOLT)** | **Heteroscedastic** | **0.9928** | **0.8667** | **3/3** | **0.9649** | **0.8667** | **0.7000** | **Yes** |
| **(b) GSE278572 (3,640 pairs): strict Leave-One-Model-Out (LOMO) & cross-paradigm (vs linear SVD-Ridge)** | | | | | | | | |
| **Scored Model** | **X-Par. Ref.** | **LOMO ROC** | **LOMO PR** | **LOMO Top10/20** | **LOMO Fisher $p$** | **X-Par. ROC** | **X-Par. PR** | **X-Par. Top10/20** |
| **TOLT-Base** | SVD-Ridge only | 0.6725 | 0.2833 | **10/18** | $2.7 \times 10^{-25}$ | 0.6654 | 0.2799 | **10/18** |
| scGPT-33M | SVD-Ridge only | 0.6769 | **0.2884** | 9/17 | $4.5 \times 10^{-23}$ | 0.6719 | **0.2817** | 9/17 |
| CAPTAIN-Base | SVD-Ridge only | 0.6702 | 0.2698 | **10**/17 | $5.2 \times 10^{-23}$ | 0.6665 | 0.2651 | **10**/17 |
| GF-V2-104M | SVD-Ridge only | **0.6775** | 0.2563 | **10**/17 | $4.5 \times 10^{-23}$ | **0.6741** | 0.2557 | **10**/17 |
| SVD-Ridge (OOF) | 4 Deep FMs only | 0.6736 | 0.2645 | **10**/17 | $6.9 \times 10^{-23}$ | 0.6736 | 0.2645 | **10**/17 |

**Supplementary Table S11. Differential surface-protein risk control audits (Fig. 6b and Table 4).** **(a)** Matched-call-budget per-cell Conformal SNR versus raw effect size ($|\Delta\hat{\mu}|$) at strict cutoff ($\theta_{\text{eff}}$ is the oracle $|\Delta\hat{\mu}|$ cutoff matching budget $k$; tumor and BMMC rows reflect the independent-fold shift-weighted audit, $n$=419 naive tumor calls on CAPTAIN). On GSE278572 TOLT-Base under canonical thresholds ($|\Delta\hat{\mu}| \geq 0.15, p < 10^{-3}$; true $|\Delta\mu| \geq 0.15, q < 0.01$), unrounded SNR $\geq 0.25$ yields $k = 17$ calls (0.00% vs 5.88% FDR), while four-decimal CSV rounding includes *KLF2*–CD62L ($0.2499\times \to 0.2500\times$, $k = 18$, 0.00% vs 5.56% FDR). **(b)** Cluster-CRC + localized Shift-PPI on heterogeneous multi-lineage tissues using the exact shared-fold `tolt_v5` solver ($n$=409 naive tumor calls on CAPTAIN; $\alpha_{\text{FDR}} = 0.05$ single-donor empirical cut plus 35% tight discovery budget; full-cohort CAPTAIN rows use embedding-only $\Delta^2$) alongside unified canonical and relaxed ($|\Delta| \geq 0.10, q < 0.05$) 35%-budget GSE278572 Perturb-DE across all five backbones.

**(a) Matched-call-budget per-cell Conformal SNR versus raw effect-size ($|\Delta\hat{\mu}|$) DE ranking**

| Cohort | Model | $k$ | $\theta_{\text{eff}}$ | Naive FDR | SNR FDR@$k$ | Eff. FDR@$k$ | ROC (SNR) | ROC (Eff.) |
|---|---|---|---|---|---|---|---|---|
| GSE278572 DE | TOLT-Base | 18 (17) | 0.321 | 30.70% | **0.00%** | 5.56% | **0.6696** | 0.5754 |
| GSE278572 DE | CAPTAIN ($\Delta^2$) | 15 | 0.358 | 30.56% | **0.00%** | 6.67% | **0.6719** | 0.5986 |
| GSE278572 DE | scGPT-33M | 15 | 0.356 | 31.82% | **0.00%** | 6.67% | **0.6897** | 0.6057 |
| GSE278572 DE | GF-V2-104M | 15 | 0.354 | 29.66% | **0.00%** | 6.67% | **0.6788** | 0.5800 |
| GSE278572 DE | SVD-Ridge | 17 | 0.321 | 29.57% | **0.00%** | 5.88% | **0.6659** | 0.5650 |
| GSE295704 `T1→P1` | CAPTAIN (Wgt.) | 130 | 0.771 | 21.24% | 6.92% | 5.38% | **0.7419** | 0.7348 |
| GSE295704 `T1→P1` | TOLT (Wgt.) | 155 | 0.592 | 21.51% | 12.90% | 10.97% | 0.6630 | 0.6859 |
| GSE194122 BMMC | CAPTAIN (Exch.) | 255 | 0.668 | 19.41% | 5.88% | 3.14% | 0.7450 | 0.8147 |

**(b) Cluster-CRC + Shift-PPI ($\alpha_{\text{FDR}}$=0.05 auto cut & 35% tight cut) on tissues and 35%-budget Perturb-DE**

| Cohort / Regime | Backbone | Naive FDR | Auto CRC | Auto Eff. | 35% Prop. | 35% Eff. | ROC (Prop.) | ROC (Eff./Cell) |
|---|---|---|---|---|---|---|---|---|
| GSE295704 `T1→P1` | CAPTAIN ($\Delta^2$) | 20.05% | **16.35%** | 16.62% | **6.29%** | 6.29% | **0.7579** | .725/.684 |
| GSE295704 `T1→P1` | TOLT-Base | 20.50% | **17.24%** | 17.59% | **7.94%** | 8.73% | **0.6789** | .666/.643 |
| GSE194122 BMMC | CAPTAIN ($\Delta^2$) | 19.44% | **19.05%** | 19.22% | **2.51%** | 2.51% | **0.8253** | .817/.747 |
| GSE194122 BMMC | scGPT-33M | 19.57% | 19.46% | 19.46% | 3.83% | 2.87% | 0.8014 | .801/.728 |
| GSE278572 Canon. | 5 FMs (Per-cell) | 29.6–31.8% | – | – | **8.1–10.5%** | 20.0–22.0% | **.666–.690** | .565–.606 |
| GSE278572 Relax. | 5 FMs ($0.10, q{<}.05$) | 23.4–26.0% | – | – | **12.5–13.9%** | 15.9–19.1% | **.679–.707** | .570–.609 |

[12] Freitas KA, Belk JA, Sotillo E *et al.* Enhanced T cell effector activity by targeting the Mediator kinase module.

*Science* 2022;378:eabn5647. https://doi.org/10.1126/science.abn5647.
